# Integrating genomic and UAV phenomic data to predict mixing ability in crimson clover–oat mixtures

**DOI:** 10.64898/2026.12.19.775491

**Authors:** Oluwaseye Gideon Oyebode, Sandip Aryal, Mark Philip Castillo, Moses Chilenje, Francis Manze, Cynthia Idhigu Aghogho, Aditya Singh, Esteban Rios, Marnin Wolfe

## Abstract

Crimson clover (*Trifolium incarnatum* L.) oat (*Avena sativa* L.) mixtures combine clover’s protein-rich forage and nitrogen fixation with oat’s winter forage and soil cover. Yet cultivars grown in mixtures are generally selected in monoculture; testing every pairing is impractical, so mixture evaluation is left to later stages. Genomic and phenomic prediction could move it earlier but remain largely untested in the field. This study tested genomic and unoccupied aerial vehicle (UAV) phenomic data, alone and combined, to predict mixing ability of clover, the less competitive species, for clover biomass and proportion. Four incomplete factorial trials across two locations and two cohorts paired 162–206 clover half-sib families, genotyped as pooled leaf samples, with 25 genotyped oat lines. Clover general mixing ability (GMA) explained up to 33% of within-trial variance for both clover traits in 2023 but was weak or undetected in 2024. Within-trial genomic prediction of new clover families reached correlations of 0.18 for clover biomass and 0.32 for clover proportion, and forward prediction from 2023 to 2024 was near zero. UAV phenomic models gave correlations of 0.34–0.73 for both traits in families already planted and imaged, and adding genomic data changed this by ≤0.08. Clover families can be selected on GMA with several oat testers at target locations; UAV phenomics can support in-season decisions; and preplant genomic selection needs training data from more cohorts.

**PLAIN LANGUAGE SUMMARY:** Crimson clover–oat mixtures provide winter forage and soil cover: clover contributes protein-rich forage and fixes nitrogen, while oat adds biomass and protects the soil. Yet both are bred to grow alone. Breeders cannot test every clover–oat pairing, and sorting the crops at harvest is slow and manual. This study tested whether DNA markers, drone images, or both could predict how much clover each family contributed to the mixture, averaged across oat partners, across two locations and two breeding cycles. Clover families differed clearly in the first cycle but only weakly in the second. DNA markers gave modest predictions for new clover families and did not yet predict the next cycle. Drone images predicted clover performance well for families already in the field, and adding DNA markers did not improve them. Clover families should still be tested with several oat partners at each location. Drone images can save fieldwork during the season, while DNA-based selection before planting needs more data.

## 1 INTRODUCTION

Intercropping, also called crop mixtures, is the simultaneous cultivation of two or more species in the same field and can increase productivity while supporting environmental sustainability (Brooker et al., 2015; Bourke et al., 2021; Wolfe et al., 2021). In U.S. cool-season forage and cover crop systems, crimson clover (*Trifolium incarnatum* L.) and oat (*Avena sativa* L.) mixtures extend the grazing season, provide biologically fixed nitrogen and winter soil cover, and can produce more biomass than either species alone (Brooker et al., 2015; Bourke et al., 2021; Clark, 2007).

Most cultivars grown in intercrops were selected in monoculture, although genotype-by-cropping-system interactions can change cultivar rankings between monoculture and mixture (Annicchiarico et al., 2019; Holland and Brummer, 1999). Across the case studies surveyed by Annicchiarico et al. (2019), selection in pure stands gave predicted yield gains about 40% lower than direct selection in mixed stands. Holland and Brummer (1999) found that cultivar rankings changed between pure stands and oat–berseem clover mixtures, and Haug et al. (2023) reported substantial differences among pea genotypes in mixture performance with barley. In cassava–cowpea intercrops, selection in monoculture captured most of the selection gain for intercropping, but targeted testing in intercrop remained necessary (Oyebode et al., 2026b).Therefore, direct selection under mixture conditions is needed.

Mixture breeding faces a combinatorial problem: even modest breeding populations can generate thousands of possible pairings, making it infeasible to evaluate every clover family with every oat line (Haug et al., 2021; Wolfe et al., 2021). Limited seed from new families restricts replication across locations and years (Oyebode et al., 2026a). In addition, measuring each species’ biomass requires harvesting each mixture plot and botanically separating the plant material by hand into clover and oat before weighing the two components. These constraints limit the number of combinations breeders can evaluate directly and slow genetic gain.

Genomic prediction can mitigate these constraints, provided it can predict the genetic values on which selection for mixture performance is based (Wolfe et al., 2021; Bančič et al., 2021; Sampoux et al., 2020; Wright, 1985). By genotyping all candidates and phenotyping a subset of combinations, a training population can predict the GMA of untested entries and fill the untested cells of the genotype-by-genotype grid, with the SMA relationship given by the Kronecker product of the two species’ relationship matrices (Wolfe et al., 2021). This same logic underpins genomic selection in hybrid breeding (Zhao et al., 2015), and genotype-by-genotype interaction between species can be treated as a special case of genotype-by-environment interaction, with the partner species’ genomic relationships in place of environmental covariance (Wolfe et al., 2021). Stochastic simulation indicates that intercrop breeding programs using genomic selection can outpace phenotypic selection (Bančič et al., 2021), and recent studies have extended the framework to direct and indirect genetic effects in mixtures, using markers of one species or simulated phenotypes (Salomon et al., 2026; Kinoshita and Iwata, 2026). Empirical work has begun to build on this foundation: Annicchiarico et al. (2021) demonstrated genomic prediction of pea yield in mixed stands, genotyping the legume and growing it with fixed cereal testers. Here, we extend this empirical work by evaluating genomic prediction in field-grown mixtures, with both component species genotyped and modeled using species-specific relationship matrices.

Crimson clover is a diploid (2n = 14), predominantly cross-pollinated annual. It is improved by selecting and progeny testing open-pollinated maternal half-sib families and then recombining the selected material (Hossainzadeh et al., 1997; Mosjidis et al., 2000; Castillo et al., 2026). In legume–cereal mixtures, the legume is usually the less competitive component, which limits its persistence and contribution to the mixture (Holland and Brummer, 1999; Annicchiarico et al., 2019). Improving the competitive ability of the legume is therefore a main route to a better-balanced mixture, and because cereal competition changes legume performance, this selection must be done in mixture trials (Annicchiarico and Calastri, 2026). In clover × oat breeding, selection can target a family’s average clover performance across oat testers (GMA) while testing whether particular pairings add value (SMA). Both should be weighed alongside total mixture biomass (Wright, 1985; Annicchiarico et al., 2019; Sampoux et al., 2020; Haug et al., 2021, 2023). A genomic selection program for clover × oat mixtures must therefore predict new clover families before field testing, untested family × oat pairings, new oat partners, pairings in which both the clover family and the oat are new, other locations in the target region, and the next cohort of recurrent selection. These scenarios were evaluated here. Accuracy in these scenarios depends on the genetic variance among families, training population size and relatedness between training and selection candidates (Daetwyler et al., 2008; Habier et al., 2007; Annicchiarico et al., 2015), and genotype-by-environment interaction can limit transfer across sites and breeding cycles (Burgueño et al., 2012), so each requires an experimental test.

High-throughput phenomics provides a second source of information. UAV-derived spectral measurements collected throughout the growing season can capture changes in canopy development and species composition. Phenomic relationship matrices constructed from these measurements can then be used to predict complex traits (Biswas et al., 2021; Sipowicz et al., 2026; Kigoni et al., 2026; Oyebode et al., 2026a).

Combining genomic and phenomic kernels has improved prediction in monoculture cereals (Montesinos-López et al., 2026; Gerard et al., 2026), and multimodal integration is increasingly advocated for plant breeding (Crossa et al., 2026a and b). Phenomic and genomic data nevertheless answer different questions: UAV-derived spectral phenotypes are taken on plots already grown, so phenomic prediction ranks families after field evaluation, whereas markers can rank families before it, and phenomic predictive ability can be inflated when predictors carry information from the target plots (Dallinger et al., 2023). In a companion study, UAV phenomics improved crimson clover family ranking when only part of the mixture trial was harvested (Oyebode et al., 2026a).

This study used four clover–oat mixture trials grown at Auburn, AL, and Citra, FL, in two successive breeding cohorts. Clover half-sib families were genotyped from pooled family DNA and oat lines with a SNP array, and every plot was imaged by UAV and destructively harvested, with clover and oat biomass measured separately. To the authors’ knowledge, this is among the first genomic prediction studies in a legume–cereal forage mixture with field data in which both component species are genotyped and modeled with separate genomic relationship matrices. The objectives were to (i) compare the predictive ability of genomic, phenomic and combined models, with linear and Gaussian kernels, for new clover families, new oat lines, new clover–oat combinations and combinations with both parents new, within trials and across environments, and (ii) assess how well these models transfer across locations and from one breeding cohort to the next.

## 2 MATERIALS AND METHODS

### 2.1 Genetic material and breeding scheme

Single-row clover × oat mixture trials and breeding populations used in this study were described in detail by Oyebode et al. (2026a). Briefly, crimson clover germplasm was developed through a two-stage, pedigree-based recurrent selection scheme (Figure S1). The first stage involved individual-plant evaluation and selection in spaced-plant nurseries, followed by half-sib family evaluation in clover × oat mixture trials. Spaced-plant nurseries were maintained in Alabama (AL) and Florida (FL) (section 2.2), with seed exchanged between breeding programs during each selection cycle.

The initial population (Cycle 0) originated from a spaced-plant nursery established in fall 2022. Individual plants were evaluated for vigor, phenology, and seed production, and selected plants were advanced as maternal parents for the 2023–2024 growing season. Their progeny constituted maternal half-sib families evaluated in the 2023 (year 1) mixture trials and spaced-plant nurseries. Seed harvested from the latter nurseries in 2024 generated the families evaluated in the 2024 (year 2) trials; consequently, family entries differed between years. Limited seed availability from individual maternal plants constrained family representation across locations and oat partners, resulting in an incomplete factorial design with partial replication (section 2.2).

The oat component consisted of 26 advanced breeding lines developed by the oat breeding programs of Dr. Ali Babar (University of Florida) and Dr. Steve Harrison (Louisiana State University), both members of the SunGrains consortium (https://www.sungrains.org).

### 2.2 Experimental design and field establishment

Field experiments comprised four trials across two locations and two growing seasons: the E.V. Smith Research and Extension Center, Plant Breeding Unit, Tallassee, Alabama (AL), and the University of Florida Plant Science Research and Education Unit, Citra, Florida (FL). Trials are designated by planting year: 2023 (planted in November 2023 and harvested between April and May 2024) and 2024 (planted in November 2024 and harvested in April 2025). Site coordinates, planting and harvest dates, and UAV flight dates are provided in Tables S1 and S2.

The clover component included 177 and 162 entries at AL and FL, respectively, in 2023, and 206 entries at each location in 2024. Most entries were maternal half-sib families. Exceptions included 21 UF bulk entries in the 2023 FL trial and, in 2024, 130 Auburn University (AU) and 37 UF maternal half-sib families, 10 UF maternal grand bulks, and 29 advanced bulks from the Cover Crop Breeding Network (CCBN). Hereafter, all clover entries are collectively referred to as families. The oat component comprised 26 breeding lines in 2023, with 25 retained in 2024 following the removal of one line because of limited seed availability.

Clover–oat combinations were constituted using an incomplete factorial design (Haug et al., 2021), in which each clover family was paired with a subset of oat lines rather than the complete set (Figure S2). Each trial contained 600 plots, representing 560–570 clover family × oat combinations, including 30–40 replicated combinations (Table 1). Each oat line was paired with 2–23 clover families per trial, and the same set of lines was used across locations and years, except for the line removed in 2024.

**Table 1.**
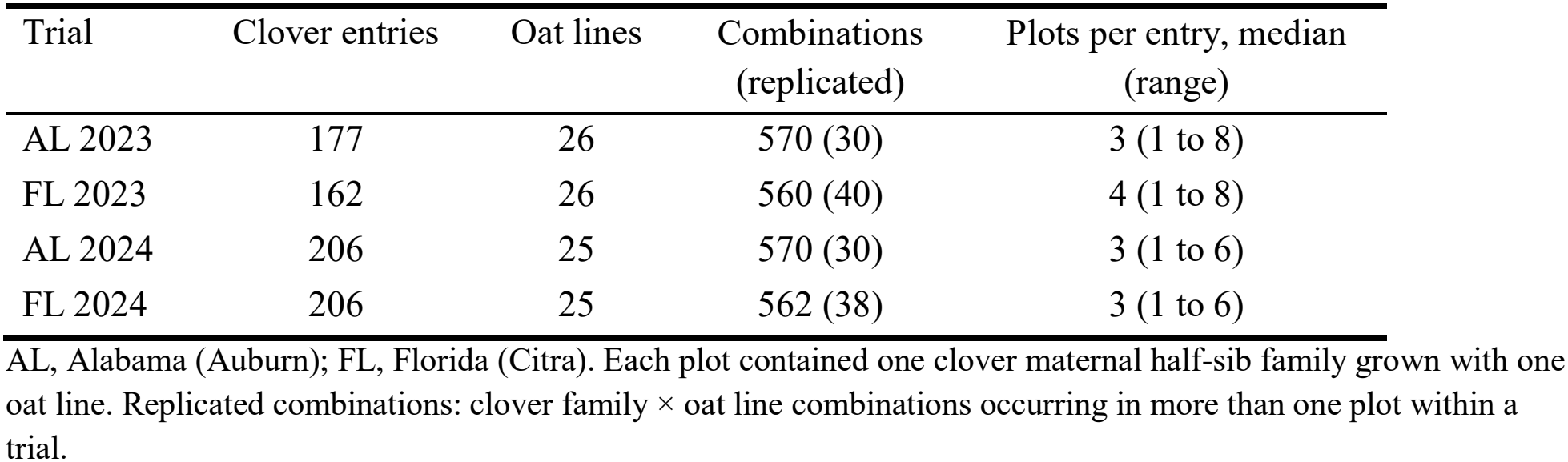
Experimental structure of clover–oat mixture trials at two locations in 2023 and 2024.

| Trial | Clover entries | Oat lines | Combinations (replicated) | Plots per entry, median (range) |
|---|---|---|---|---|
| AL 2023 | 177 | 26 | 570 (30) | 3 (1 to 8) |
| FL 2023 | 162 | 26 | 560 (40) | 4 (1 to 8) |
| AL 2024 | 206 | 25 | 570 (30) | 3 (1 to 6) |
| FL 2024 | 206 | 25 | 562 (38) | 3 (1 to 6) |

AL, Alabama (Auburn); FL, Florida (Citra). Each plot contained one clover maternal half-sib family grown with one oat line. Replicated combinations: clover family × oat line combinations occurring in more than one plot within a trial.

Field trials were established using partially replicated (p-rep) row–column designs (Cullis et al., 2006), with 30 columns × 20 rows in 2023 and 40 columns × 15 rows in 2024. Individual plots consisted of single rows measuring 1.83 m in 2023 and 3.66 m in 2024. Columns were spaced 0.91 m apart, with plots planted along this dimension. Before planting, clover seed was inoculated with *Rhizobium leguminosarum* bv. *trifolii*. Seeding rates were 11.2 kg ha⁻¹ for clover and 33.6 kg ha⁻¹ for oat, below the respective monoculture recommendations of 17–22 kg ha⁻¹ for crimson clover and 90–123 kg ha⁻¹ for oat (Clark, 2007).

### 2.3 Phenotyping: UAV Imaging and dry biomass evaluation

At the end of each growing season, aboveground biomass in each plot was cut, hand-separated into clover and oat, dried, and weighed. Four traits were analyzed: clover biomass, oat biomass, and total biomass (clover plus oat), each in grams of dry matter per plot, and clover proportion (clover biomass divided by total biomass). Total biomass and clover proportion were calculated only for plots in which both species were weighed. In 2023, the entire plot was harvested, and its harvested length was recorded; in 2024, a fixed length was harvested (1.83 m at AL and 2.95 m at FL).

UAV image acquisition and processing, sensor harmonization, and VI calculation are described in Oyebode et al. (2026a). Multispectral images (green, red, red edge, and near-infrared bands) were collected at AL and hyperspectral images (400 to 1000 nm) at FL, from early vegetative growth to pre-harvest. There were seven flights in AL_2023, six in AL_2024, and four in each FL trial. Soil pixels were removed with soil-adjusted vegetation index masks. FL reflectance was converted to the four multispectral bands by averaging the hyperspectral channels within each band window. Nineteen vegetation indices (VIs) were then calculated for each plot and flight at both sites (Oyebode et al., 2026a; Table S3).

### 2.4 Leaf tissue sample collection and genotyping

Each clover family consisted of open-pollinated seed from a single maternal plant, so its progeny were half-sibs that could differ in paternal origin. Seed of each family was divided between the AL and FL trials. To represent the within-family variation, leaf tissue was sampled in each trial from 20 individual clover plants within the mixture plot of the family and pooled into one site-specific family sample, following the family-pool approach used in outcrossing forage species (Ashraf et al., 2014; Rios et al., 2021; Sipowicz et al., 2026). The same procedure was used in both cohorts. Leaf punches from each pool were sent to HudsonAlpha Institute for Biotechnology for DNA extraction and whole-genome resequencing with the Khufu genotyping platform (HudsonAlpha Institute for Biotechnology, Huntsville, AL). Reads were aligned to the crimson clover haplotype 1 reference genome, allele frequencies were estimated from allele read counts, and missing frequencies were imputed with ImputeF using locus-specific optimised parameters (Paril et al., 2025).

For families with pools from both sites, the two pools were compared by the Pearson correlation of their single-nucleotide polymorphism (SNP) allele frequencies centred on SNP means, with r ≥ 0.12 taken as agreement, a value above the correlation between unrelated families at the read depth of these data.

Agreeing pools were averaged, and the FL pool was used when pools disagreed, because the 2023 disagreements fell in a contiguous block of AL samples; AL-only pools within this block were excluded. The genotype source of each family is given in Table S4. After removal of SNPs with minor allele frequency (MAF) < 0.05 within each cohort, 283,152 SNPs were retained for 159 families in 2023 and 277,728 for 175 families in 2024. To test whether results depended on these assignments, GBLUP predictions for T1_CC and T2 in 2023 were repeated with relationship matrices built from the original sample labels and from verified families only.

Oat lines were genotyped with the SunOat 3K array. SNPs were removed if they were on unplaced chromosomes, at duplicated positions, had any missing call, were heterozygous in all lines, or were invariant, leaving 1,898 SNPs for 25 of the 26 oat lines (LA18078SSB-17-1 was not genotyped). Oat kinship clusters were identified by average-linkage clustering of *max(K_oat_) - K_oat_*, and four clusters of 4, 9, 4, and 8 lines were selected by mean silhouette width.

### 2.5 Stage-one phenotypic analyses

BLUEs were obtained separately for each trial using the spatial model described in equation 1:

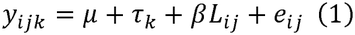

where *y_ijk_* is the observation for entry *k* in row *i* and column *j*, *µ* is the overall mean, *τ_k_* is the fixed effect of the entry, and *β* is the regression coefficient for centred harvested plot length *L_ij_*. Plot length was included for 2023 biomass traits only. Residuals followed a first-order autoregressive (AR1) spatial covariance structure across rows and columns:

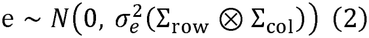

Separate BLUEs were estimated for clover-family × oat-line combinations, clover families, and oat lines for each biomass trait and each VI at each flight. In the clover-family models, oat-line and combination effects were random; in the oat-line models, clover-family and combination effects were random. Stage-two weights were calculated as the inverse squared standard error of each BLUE, *w = 1/SE^2^*, and scaled to a mean of 1 within trial and trait.

Across-environment BLUEs were estimated for the 2023 cohort at both sites (MET_2023), the 2024 cohort at both sites (MET_2024), and the combined set of all four trials (MET_All4). For each set, plot data were analyzed jointly with environment, the plot-length covariate of each 2023 trial, and entry included as fixed effects, and with a separate AR1 × AR1 residual structure for each trial. For combination BLUEs, combination × environment was fitted as a random effect. For clover-family BLUEs, oat line, combination, clover family × environment, oat line × environment, and combination × environment were random effects. The corresponding model for oat-line BLUEs exchanged the roles of clover family and oat line. When a model failed to converge, interaction terms were removed sequentially and the converged model was retained.

Because clover families and combinations differed between cohorts, their means across all four trials were not estimable. Their MET_All4 BLUEs were therefore taken from the cohort-specific analyses and centred within cohort. Oat-line BLUEs were estimated jointly across all four trials. Stage-two weights for across-environment BLUEs were calculated as described above.

### 2.6 Variance components and reliability

Variance components were estimated separately for each trial and trait using all combinations, with BLUP and GBLUP, and expressed as percentages of total variance. Reliability for each random term was calculated following Cullis et al. (2006):

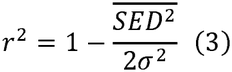

where 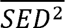 is the mean squared standard error of the difference between predicted levels of the term, calculated from the full standard-error-of-difference matrix returned by ASReml, and *σ*^2^ is the variance of that term. Each term was tested using a likelihood-ratio test (LRT) against a model without that term. In GBLUP, the tested terms were SMA, oat GMA, and clover GMA; in BLUP, they were oat GMA and clover GMA. For variance components on the boundary of zero, *p*-values were calculated as 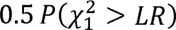 (Stram & Lee, 1994).

Across-environment variance components were estimated from plot data using identity relationship matrices and a separate AR1 × AR1 residual structure for each trial. In MET_2023 and MET_2024, location was fixed, and clover GMA, oat GMA, SMA, and their interactions with location were random. In MET_All4, year, location, and year × location were fixed. Random terms were clover GMA with a separate variance for each year; oat GMA; SMA; clover GMA × location; oat GMA × year; oat GMA × location; oat GMA × year × location; and SMA × location. Clover GMA × year and SMA × year were not estimable because each family and combination occurred in only one year. Terms were tested by LRT as described above. The two year-specific clover variances were tested jointly using a 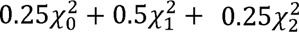 mixture. Reliabilities of the main genetic terms were calculated with Equation 3. For MET_2023 and MET_2024, percentages of total variance used the mean trial residual variance; for MET_All4, variance components are reported without percentages.

The genetic correlation between AL and FL was approximated for each genetic term as

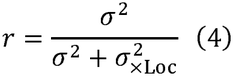

where *σ^2^* is the variance of the main term and 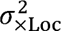 is the variance of its interaction with location (Cooper & DeLacy, 1994). In MET_All4, the clover correlation used the year-specific clover variance and the common clover GMA × location variance. The oat correlation was calculated as

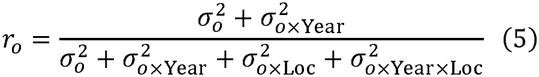

representing the correlation between locations within a year. Correlations were reported only when the main term was significant by LRT (*p* < 0.05), correlations were not reported when the main or year-specific variance was at the boundary, because the ratio is then uninformative.

### 2.7 Phenotypic correlations between vegetation indices and biomass

Pearson correlations were calculated among the four biomass traits and the season mean of each VI. The season mean for each VI was calculated as the mean of its combination BLUEs across flights.

Correlations were calculated separately for each trial, for each cohort, and across all four trials. Before pooling across trials, each variable was standardised within trial so that differences among trial means did not contribute to the pooled correlations. Flight-specific correlations are reported in Table S5.

### 2.8 Relationship matrices

Genomic relationship matrices were calculated following VanRaden (2008):

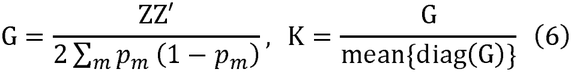

where *Z* contains marker values centred on twice the mean allele frequency *p_m_* of SNP *m*. Clover marker values were twice the family pooled allele frequencies, and oat marker values were coded 0, 1, or 2. The matrix *K* is the genomic relationship matrix scaled to a mean diagonal of 1 (Xu, 2013; Technow, 2019). Clover relationships therefore represent similarity among family-level pooled allele frequencies, whereas oat relationships represent similarity among inbred lines. The matrices share a scaled diagonal but differ in their genetic interpretation. The mean diagonals of the unscaled *G* matrices were 0.51 and 0.62 for the 2023 and 2024 clover cohorts, respectively, and 1.80 for oat, consistent with inbred oat lines.

Phenomic relationship matrices were calculated as

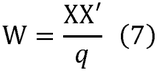

where *X* is the entries-by-features matrix of standardised VI BLUEs and *q* is the number of features. Each feature corresponded to one VI measured at one flight. The numbers of features were 133 in AL_2023, 114 in AL_2024, and 76 in each Florida trial. Features missing for more than half of the entries were removed; remaining missing values were replaced by the feature mean. Clover-family and oat-line VI BLUEs were used to construct the corresponding phenomic matrices, which were scaled to a mean diagonal of 1. Biomass observations were not included in the kernels. For across-environment analyses, features were pooled across trials in the relevant set. In MET_All4, the clover genomic matrix used SNPs shared between cohorts, and the clover phenomic matrix was block diagonal by cohort.

Genomic and phenomic matrices were also represented using Gaussian kernels (Pérez-Elizalde et al., 2015):

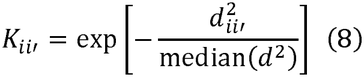

where *d_ii′_* is the Euclidean distance between entries *i* and *i’*, calculated from centred marker values or standardised phenomic features. Before inversion, 10^-4^ times the mean diagonal was added to each matrix diagonal. Entries without genotype or phenomic data were included as unrelated, with diagonal values of 1 and off-diagonal values of 0. Clover families with genotypes numbered 157 of 177 in AL_2023, 149 of 162 in FL_2023, and 175 of 206 in each 2024 trial.

### 2.9 Prediction models

Combination BLUEs were analysed with a general and specific mixing-ability model (Wright, 1985; Wolfe et al., 2021):

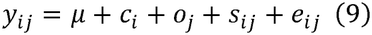

where *y_ij_* is the BLUE for clover family *i* grown with oat line *j*, *µ* is the overall mean, *c_i_* is the clover general mixing ability (GMA), *o_j_* is the oat GMA, *s_ij_* is the specific mixing ability (SMA), and *e_ij_* is the residual. Random effects were distributed as

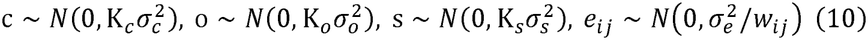

where *K_c_* and *K_o_* are the clover and oat relationship matrices, *K_s_* is the relationship matrix for the observed combinations, and *w_ij_* is the stage-two weight. For single-species traits and clover proportion, GMA terms represent each parent’s effect on the trait.

Seven models were fitted: BLUP, GBLUP, G-RKHS, PBLUP, P-RKHS, G+PBLUP, and G+P-RKHS (Table 2). For models including SMA, *K_s_* was the Kronecker product of the clover and oat kernels. The BLUP model did not include an SMA term because each combination contributed a single stage-two BLUE, so an independent combination effect would be confounded with the residual. Comparisons with BLUP therefore reflect both the use of relationship information and the inclusion of structured SMA.

**Table 2.**
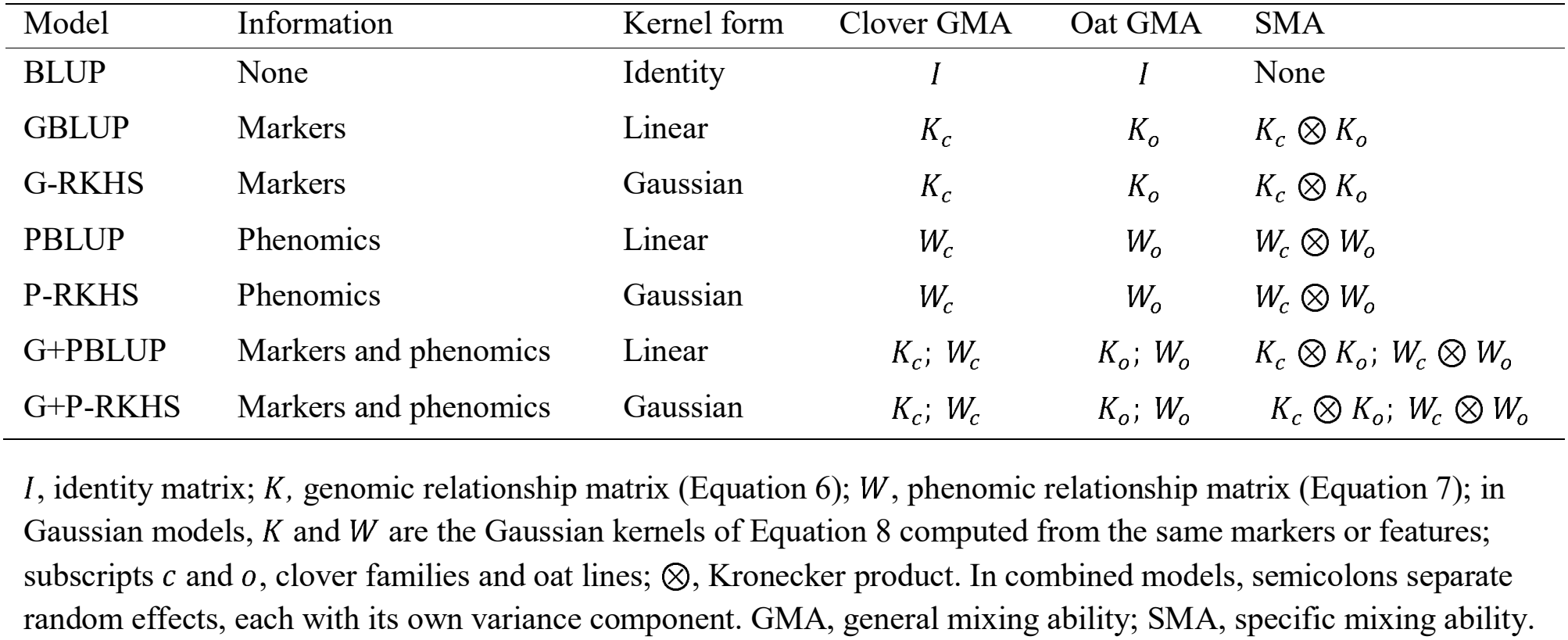
Prediction models and the relationship matrix used for each random effect of Equation 9.

| Model | Information | Kernel form | Clover GMA | Oat GMA | SMA |
|---|---|---|---|---|---|
| BLUP | None | Identity | *I* | *I* | None |
| GBLUP | Markers | Linear | *K<sub>c</sub>* | *K<sub>o</sub>* | *K<sub>c</sub>* ⊗ *K<sub>o</sub>* |
| G-RKHS | Markers | Gaussian | *K<sub>c</sub>* | *K<sub>o</sub>* | *K<sub>c</sub>* ⊗ *K<sub>o</sub>* |
| PBLUP | Phenomics | Linear | *W<sub>c</sub>* | *W<sub>o</sub>* | *W<sub>c</sub>* ⊗ *W<sub>o</sub>* |
| P-RKHS | Phenomics | Gaussian | *W<sub>c</sub>* | *W<sub>o</sub>* | *W<sub>c</sub>* ⊗ *W<sub>o</sub>* |
| G+PBLUP | Markers and phenomics | Linear | *K<sub>c</sub>*; *W<sub>c</sub>* | *K<sub>o</sub>*; *W<sub>o</sub>* | *K<sub>c</sub>* ⊗ *K<sub>o</sub>*; *W<sub>c</sub>* ⊗ *W<sub>o</sub>* |
| G+P-RKHS | Markers and phenomics | Gaussian | *K<sub>c</sub>*; *W<sub>c</sub>* | *K<sub>o</sub>*; *W<sub>o</sub>* | *K<sub>c</sub>* ⊗ *K<sub>o</sub>*; *W<sub>c</sub>* ⊗ *W<sub>o</sub>* |

*I*, identity matrix; *K,* genomic relationship matrix (Equation 6); *W*, phenomic relationship matrix (Equation 7); in Gaussian models, *K* and *W* are the Gaussian kernels of Equation 8 computed from the same markers or features; subscripts *c* and *o*, clover families and oat lines; ⊗, Kronecker product. In combined models, semicolons separate random effects, each with its own variance component. GMA, general mixing ability; SMA, specific mixing ability.

Models were fitted by restricted maximum likelihood in ASReml-R (Butler et al., 2023). Weighting BLUEs by inverse squared standard errors does not account for covariance among BLUEs (Piepho et al., 2012). In addition, training BLUEs were estimated with test plots present in the spatial model. As a supporting analysis for both effects (genotype assignments), GBLUP was refitted in one stage on AL_2023 plot data with the residual structure of Equation 2, with the plots of held-out families removed within each fold.

### 2.10 Prediction scenarios

Prediction scenarios were selected to represent breeding decisions in mixture programs (Wolfe et al., 2021; Kinoshita & Iwata, 2026) and are summarised in Figure 1. Folds were generated once per cohort and shared among models. Consequently, a combination assigned to a test fold at one site was assigned to the same fold at the other site.

**Figure 1.**
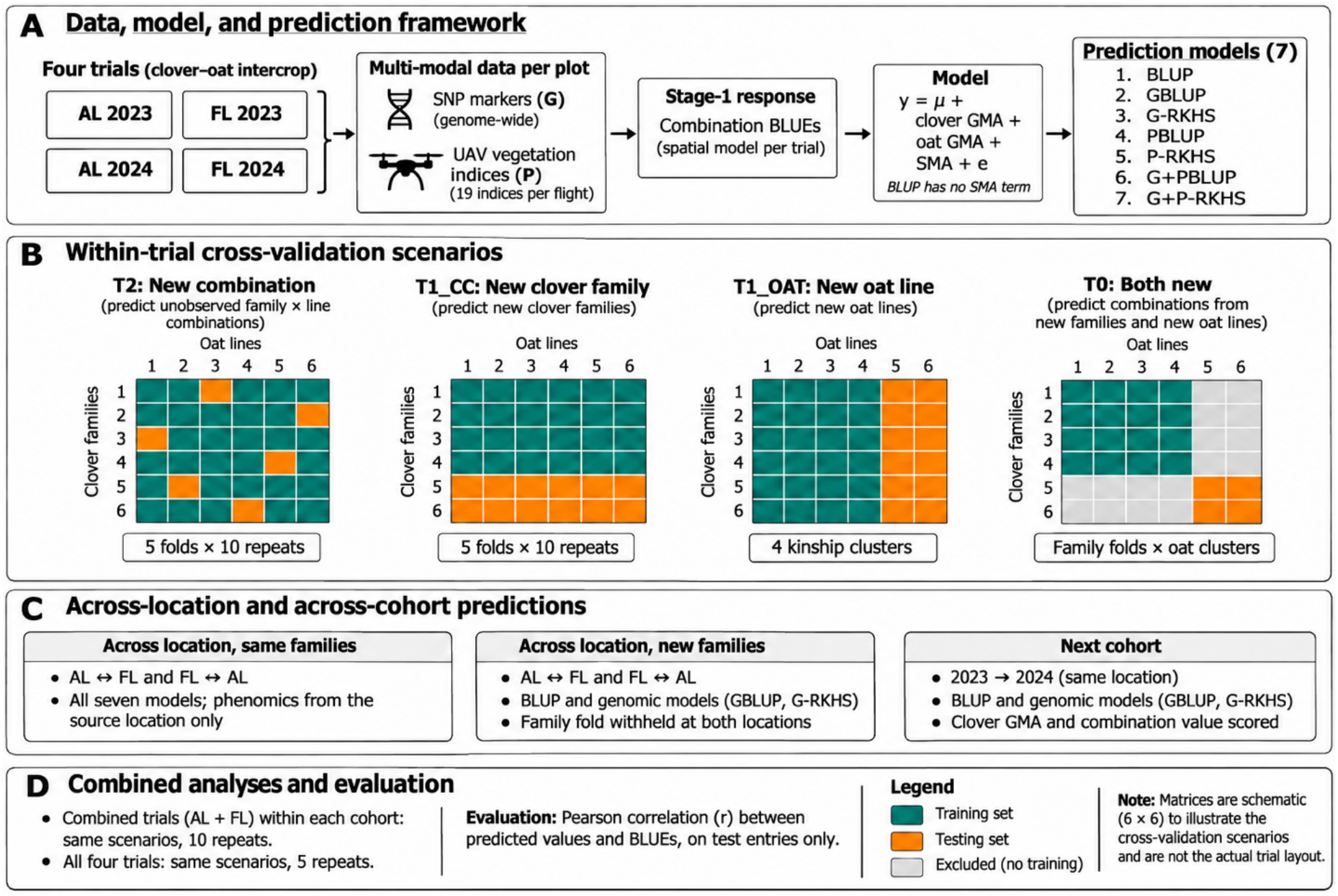
Data, models, and prediction scenarios. (A) Genomic and UAV phenomic data from four clover–oat mixture trials, the stage-one combination BLUEs, the mixing ability model, and the seven prediction models (Table 2). (B) Within-trial cross-validation scenarios for new combinations (T2), new clover families (T1_CC), new oat lines (T1_OAT), and combinations with both parents new (T0). Matrices are schematic and do not represent the trial layout. (C) Prediction across locations and from the 2023 to the 2024 cohort. (D) Across-environment analyses and evaluation. AL, Auburn, Alabama; FL, Citra, Florida; BLUE, best linear unbiased estimate; GMA, general mixing ability; SMA, specific mixing ability.

#### 2.10.1 Within-trial prediction

In T1_CC (new clover family), clover families were randomly assigned to five folds within each cohort, and all combinations involving the families of one fold were held out as the test set, at both locations at once, so no plot of a test family entered training. The assignment was repeated ten times with a fixed random seed, and the same folds were used for every model. Oyebode et al. (2026a). In T2 (new combination), combinations were randomly assigned to five folds; both parents of each test combination were represented with other partners in the training data. In T1_OAT (new oat line), all combinations involving oat lines in one kinship cluster were held out, so lines within the same cluster were never split between training and test sets; this scenario was run once. In T0 (both parents new), each clover-family fold was crossed with each oat cluster, and all combinations involving a test family or test oat line were excluded from training.

For phenomic and combined models in within-trial scenarios, kernels included VI features from test entries, representing entries that had been grown and flown but not harvested. Because these features came from the plots whose biomass was predicted, phenomic predictive ability measured prediction of plot phenotype rather than preplant prediction (Wang et al., 2025).

#### 2.10.2 Across-environment prediction

The four within-trial tasks were repeated for MET_2023, MET_2024, and MET_All4 BLUEs to predict performance averaged over trials. Models, folds, and kernel construction were as described above. In MET_All4, each cohort was split using its own folds, the same fold was held out in both cohorts at a time, and five repeats were run.

#### 2.10.3 Across-site prediction of the same families

Within each cohort, models were trained at one site and evaluated at the other, in both directions, using target-site combinations that had not been grown at the source site. All seven models were fitted once per direction and trait. Phenomic kernels used only source-site flights, so target-site data were not included in the models. Families without source-site phenomic data (two in the AL-to-FL direction in 2023 and 15 in the reverse direction) were included as unrelated. Uncertainty due to the families evaluated in each single fit was described by resampling target-site families with replacement 100 times; these resamples do not represent additional locations or years.

#### 2.10.4 Across-site prediction of new families

The T1_CC folds and repeats were applied to each site pair, with test families removed from source-site training so the families were new at both sites. Although these families were grown and flown at both sites, their phenomic data were excluded. This scenario therefore represented preplant prediction of untested families, and only BLUP and genomic models were fitted.

#### 2.10.5 Forward prediction

At each site, models were trained on the 2023 cohort and used to predict the 2024 cohort. The clover genomic relationship matrix was constructed from SNPs shared by the cohorts. Only BLUP and genomic models were fitted because VI features from different years and flight dates could not be represented by a shared phenomic kernel. Year and breeding generation were confounded; therefore, differences between cohorts in means or predictive ability combine year-related environmental effects with one cycle of selection and maternal-plant effects and cannot be attributed to any one of these factors.

### 2.11 Predictive ability

Predictive ability was calculated as the Pearson correlation between predictions and held-out BLUEs. Correlations were calculated separately by trial, trait, model, and repeat; for across-site scenarios, target-site BLUEs were used. Predicted combination values, 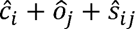, were compared with combination BLUEs. For T1_CC, T0, forward prediction, and across-site prediction of new families, predicted clover GMA for each test family, averaged across its combinations, was compared with the clover-family BLUE. For T1_OAT, T0, and same-family across-site prediction, predicted oat GMA was compared with oat-line BLUEs.

Test entries whose new parent lacked a genotype were excluded for all models, so predictive ability was calculated on the same entries across models. In MET_All4, combination and clover GMA predictions were scored within cohort, excluding differences between cohort means from the correlation; oat GMA predictions were scored across all trials.

## 3. RESULTS

### 3.1 Trait distributions

Plot-level distributions and summary statistics of the four traits are shown in Figure 2 and Table S6; values are given in the order AL_2023, FL_2023, AL_2024, and FL_2024. Mean clover biomass was 65.7, 58.4, 157.4, and 351.4 g plot⁻¹. Mean oat biomass was 211.0, 70.8, 391.2, and 1,517.1 g plot⁻¹ (CV 35.0% to 73.9%), and mean total biomass was 277.4, 118.0, 536.4, and 1,829.8 g plot⁻¹ (CV 30.4% to 66.3%). Mean clover proportion was 0.29, 0.41, 0.28, and 0.19 (CV 56.8% to 82.5%).

**Figure 2.**
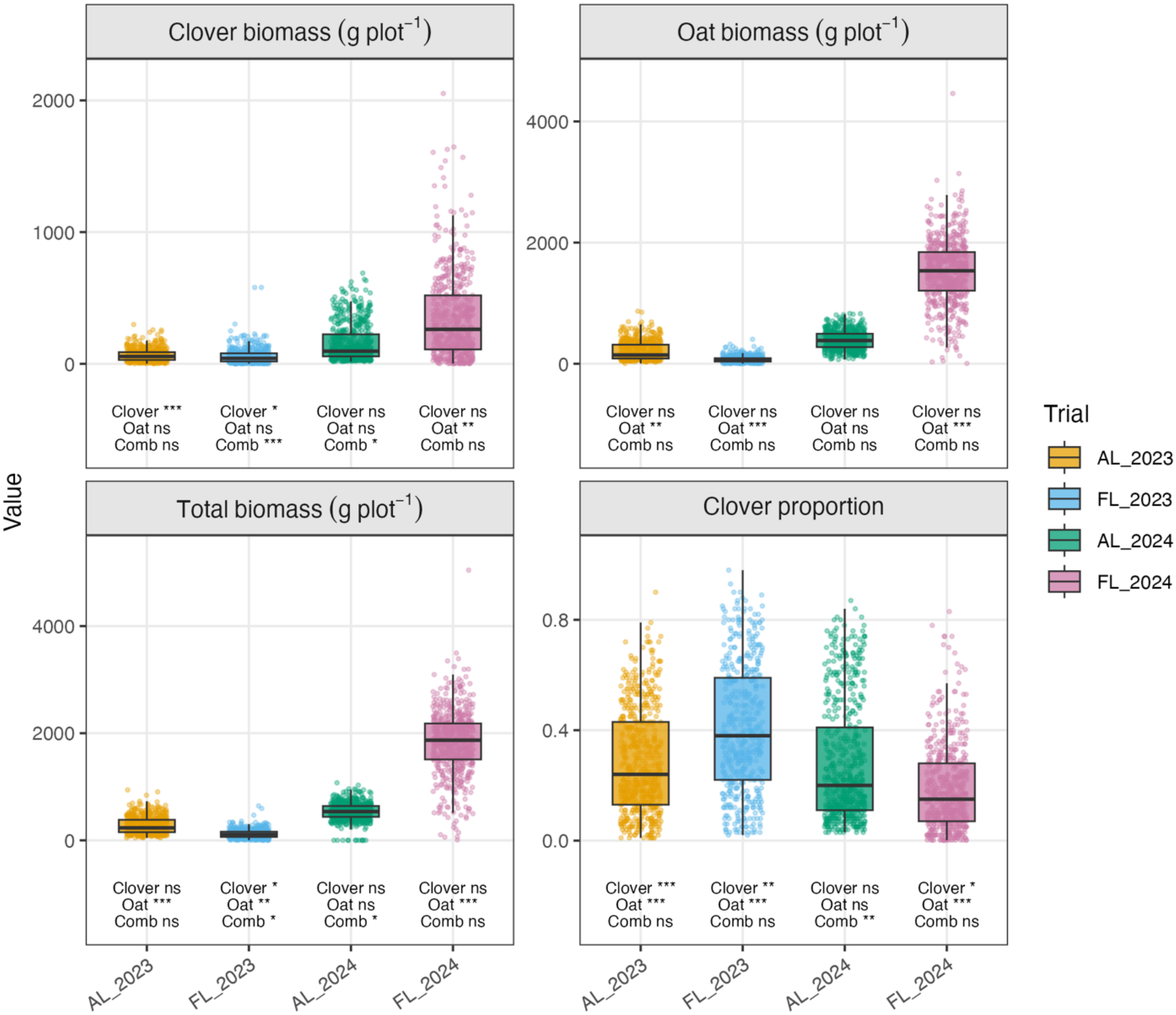
Distribution of plot-level clover biomass, oat biomass, total biomass, and clover proportion in the four clover–oat mixture trials. Boxes show the median and interquartile range, whiskers extend to 1.5 times the interquartile range, and points are individual plots. Labels under each box give the significance of variation within the trial among clover families (Clover) and oat lines (Oat) from the BLUP model and among clover × oat combinations (Comb) from the GBLUP model, by likelihood-ratio test: ns, not significant; *, p < 0.05; **, p < 0.01; ***, p < 0.001. Biomass is expressed per plot, and harvested plot length differed among trials (Section 2.3). AL, Auburn, Alabama; FL, Citra, Florida.

### 3.2 Variance components within trials

Variance components from GBLUP are shown in Figure 3A and Table S7, and the reliabilities of the genetic terms are shown in Table 3; trials are listed in the order AL_2023, FL_2023, AL_2024, and FL_2024.

**Figure 3.**
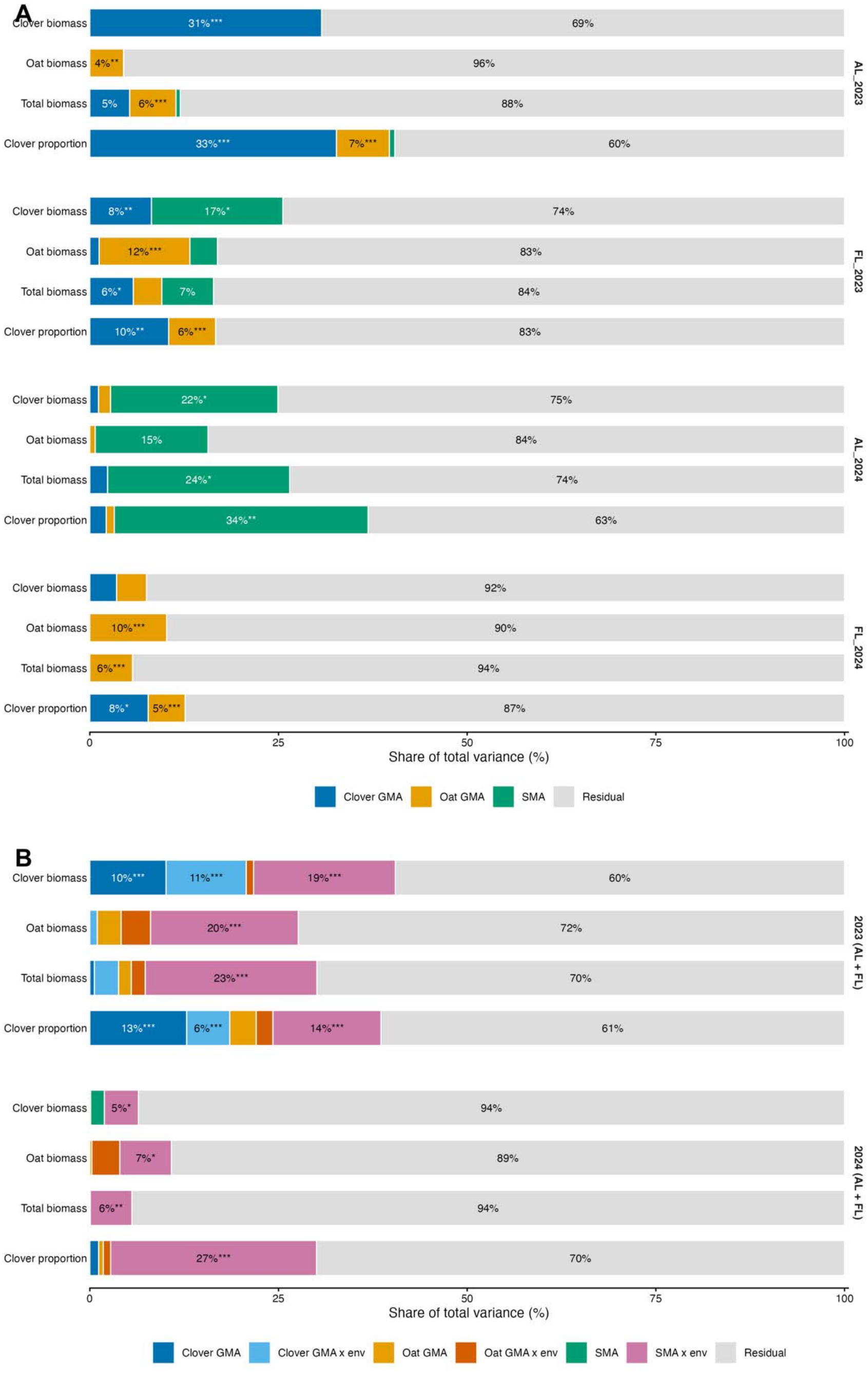
Percentage of total variance explained by each term for clover biomass, oat biomass, total biomass, and clover proportion. (A) Single trials, GBLUP model: clover GMA, oat GMA, SMA, and residual. (B) 2023 and 2024 cohorts across AL and FL, including interactions with location. Numbers inside bars are percentages of total variance; *, **, and *** indicate likelihood-ratio test significance at p < 0.05, 0.01, and 0.001. Values are given in Tables S7 and S8; variance components across all four trials are given in Table S9. AL, Auburn, Alabama; FL, Citra, Florida; GMA, general mixing ability; SMA, specific mixing ability; BLUP, identity relationship matrices; GBLUP and G-RKHS, genomic linear and Gaussian kernels; PBLUP and P-RKHS, phenomic linear and Gaussian kernels; G+PBLUP and G+P-RKHS, combined genomic and phenomic kernels.

**Table 3.** Reliability of clover general mixing ability (GMA), oat GMA, and specific mixing ability (SMA) for each trait in single trials and across environments.

|  |  | **Single trials (GBLUP)** |  |  |  | **Across environments** |  |  |
| **Trait** | **Term** | **AL_2023** | **FL_2023** | **AL_2024** | **FL_2024** | **2023 cohort** | **2024 cohort** | **All four trials** |
|---|---|---|---|---|---|---|---|---|
| Clover biomass | Clover GMA | 0.55 | 0.24 | 0.03 | 0.11 | 0.38 | – | 0.37 / NE |
|  | Oat GMA | – | – | 0.31 | 0.50 | – | 0.21 | – |
|  | SMA | – | 0.23 | 0.24 | – | – | NE | – |
| Oat biomass | Clover GMA | – | 0.08 | – | – | – | – | – / – |
|  | Oat GMA | 0.53 | 0.76 | 0.16 | 0.73 | 0.80 | NE | 0.69 |
|  | SMA | – | 0.09 | 0.16 | – | – | – | – |
| Total biomass | Clover GMA | 0.18 | 0.21 | 0.08 | – | NE | – | – / – |
|  | Oat GMA | 0.60 | 0.50 | – | 0.60 | 0.61 | – | 0.51 |
|  | SMA | 0.05 | 0.13 | 0.26 | – | – | – | – |
| Clover proportion | Clover GMA | 0.59 | 0.29 | 0.07 | 0.21 | 0.57 | 0.13 | 0.62 / – |
|  | Oat GMA | 0.68 | 0.58 | 0.22 | 0.55 | 0.73 | 0.14 | NE |
|  | SMA | 0.05 | – | 0.34 | – | – | – | – |

Cullis reliability (Equation 3). Single trials: GBLUP model with genomic relationship matrices. Across environments: models with identity relationship matrices fitted to plot data from both locations of the 2023 or 2024 cohort or from all four trials; for all four trials, clover GMA was fitted with a separate variance for each cohort and its reliability is given as 2023 / 2024. NE, not estimable: negative reliability, the variance being small relative to its prediction error variance. Percentages of variance and likelihood-ratio tests are given in Figure 3 and Tables S7 and S8, and variance components across all four trials in Table S9. –, variance at the boundary (below 0.1% of total variance), reliability not defined; SMA reliability was not estimated in the all-four-trials modell. AL, Auburn, Alabama; FL, Citra, Florida.

#### Clover biomass

Clover GMA accounted for 30.7% of the total variance in AL_2023 (*p* < 0.001) and 8.2% in FL_2023 (*p* = 0.002), and for 1.2% and 3.6% in AL_2024 and FL_2024 (not significant). SMA accounted for 17.4% in FL_2023 (*p* = 0.016) and 22.2% in AL_2024 (*p* = 0.029) and was at the boundary in AL_2023 and FL_2024. Oat GMA was significant only in FL_2024 (4.0%, *p* = 0.004). Clover GMA reliability was 0.55 in AL_2023 and 0.03 to 0.24 in the other trials.

#### Oat biomass

Oat GMA accounted for 4.5% (*p* = 0.007), 12.0% (*p* < 0.001), 0.7% (not significant), and 10.2% (*p* < 0.001) of the total variance, with reliabilities of 0.53, 0.76, 0.16, and 0.73. Clover GMA accounted for 1.2% in FL_2023 (not significant) and was at the boundary in the other trials. SMA accounted for 3.6% in FL_2023 and 14.9% in AL_2024, neither significant, and was at the boundary in AL_2023 and FL_2024.

#### Total biomass

Clover GMA accounted for 5.3% (*p* = 0.063), 5.8% (p = 0.014), and 2.4% (not significant) of the total variance in AL_2023, FL_2023, and AL_2024 and was at the boundary in FL_2024. Oat GMA accounted for 6.1% (*p* < 0.001), 3.8% (*p* = 0.019), and 5.7% (*p* < 0.001) in AL_2023, FL_2023, and FL_2024 and was at the boundary in AL_2024. SMA was significant only in AL_2024 (24.1%, *p* = 0.034).

#### Clover proportion

Clover GMA accounted for 32.7% (*p* < 0.001), 10.4% (*p* = 0.002), 2.2% (not significant), and 7.7% (*p* = 0.042) of the total variance, with a reliability of 0.59 in AL_2023 and 0.07 to 0.29 in the other trials. Oat GMA was significant in AL_2023 (7.0%), FL_2023 (6.2%), and FL_2024 (4.9%) (all *p* < 0.001) but not in AL_2024 (1.1%). SMA accounted for 33.6% in AL_2024 (*p* = 0.002) and 0.7% in AL_2023 and was at the boundary in both FL trials.

In AL_2024, no GMA term was significant for any trait, and SMA accounted for 14.9% to 33.6% of the total variance.

### 3.3 Variance components across environments

Variance components across environments are shown in Figure 3B and Tables S8 and S9, and the reliabilities of the main genetic terms in Table 3.

#### 2023 cohort (MET_2023)

For clover biomass, clover GMA accounted for 10.1% of the total variance (*p* < 0.001; reliability 0.38), clover GMA × location for 10.6% (p < 0.001), and SMA × location for 18.8% (*p* < 0.001); oat GMA and SMA were at the boundary. For clover proportion, clover GMA accounted for 12.8% (p < 0.001; reliability 0.57), clover GMA × location for 5.7% (*p* < 0.001), oat GMA for 3.5% (*p* = 0.015; reliability 0.73), oat GMA × location for 2.2% (*p* = 0.016), and SMA × location for 14.3% (*p* < 0.001). For total biomass, clover GMA (0.6%) and oat GMA (1.7%, *p* = 0.056) were not significant; clover GMA × location (3.2%, *p* = 0.003), oat GMA × location (1.9%, *p* = 0.002), and SMA × location (22.7%, *p* < 0.001) were significant. For oat biomass, oat GMA accounted for 3.2% (*p* = 0.026; reliability 0.80), oat GMA × location for 3.9% (*p* < 0.001), and SMA × location for 19.6% (*p* < 0.001); clover GMA was at the boundary. SMA was at the boundary for all four traits (Table S8).

#### 2024 cohort (MET_2024)

No GMA or SMA main effect was significant for any trait, and clover GMA × location was at the boundary for all traits. SMA × location was significant for clover biomass (4.5%, *p* = 0.033), clover proportion (27.3%, *p* < 0.001), total biomass (5.5%, *p* = 0.004), and oat biomass (6.8%, *p* = 0.013).

#### All four trials (MET_All4)

The two year-specific clover GMA variances were jointly significant for clover biomass (p = 0.002) and clover proportion (*p* < 0.001). For clover proportion, the reliability of the 2023 clover GMA was 0.62 and the 2024 variance was at the boundary; for clover biomass, the reliability was 0.37 for 2023 and not estimable (negative) for 2024. Clover GMA × location was significant for clover biomass (*p* < 0.001), total biomass (*p* = 0.010), and clover proportion (*p* = 0.021). Oat GMA was significant only for oat biomass (p = 0.050; reliability 0.69). SMA was at the boundary and SMA × location was significant (*p* < 0.001) for all traits (Table S9).

#### Genetic correlations between locations

In MET_2023, the between-location genetic correlation of clover GMA was 0.49 for clover biomass, 0.69 for clover proportion, and 0.16 for total biomass, and that of oat GMA was 0.45 for oat biomass, 0.48 for total biomass, and 0.61 for clover proportion. In MET_2024, the clover GMA correlation for clover proportion was 1.00, with clover GMA × location at the boundary; oat GMA correlations were 1.00 for clover biomass, 0.07 for oat biomass, and 0.38 for clover proportion, and the SMA correlation for clover biomass was 0.29. Correlations for MET_All4 are given in Table S10.

### 3.4 Prediction within trials

Predictive abilities for new combinations (T2) and new clover families (T1_CC) are shown in Figure 4; values for all models and scenarios are given in Table S11.

**Figure 4.**
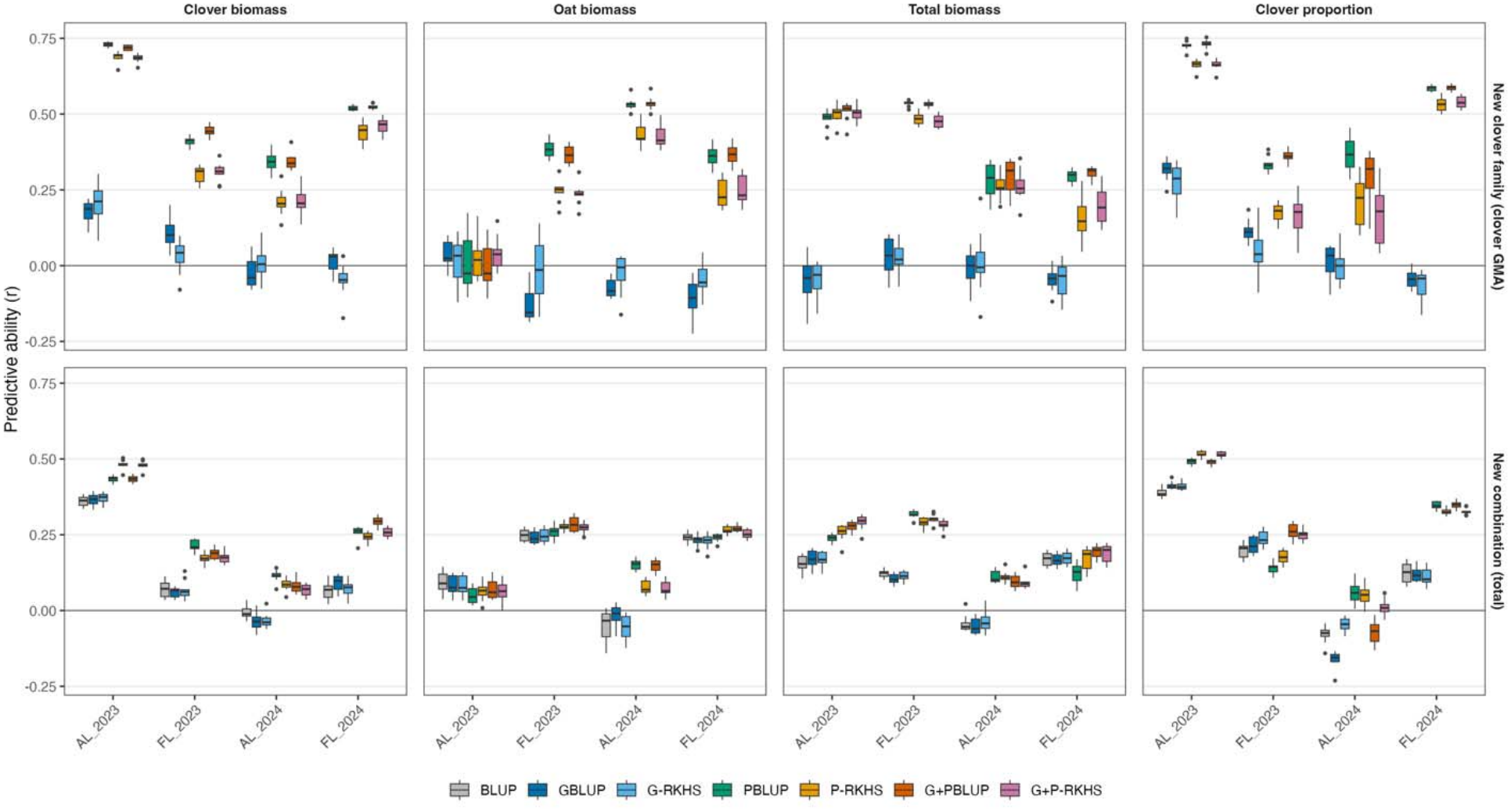
Predictive ability within trials for new clover families (T1_CC; predicted clover GMA compared with clover-family BLUEs) and new clover × oat combinations (T2; predicted combination value compared with combination BLUEs), by trait, trial, and model. Boxes summarize 10 cross-validation repeats. BLUP is not shown for T1_CC because its predicted GMA for an untested family is zero. Values are given in Table S11. AL, Auburn, Alabama; FL, Citra, Florida; GMA, general mixing ability; SMA, specific mixing ability; BLUP, identity relationship matrices; GBLUP and G-RKHS, genomic linear and Gaussian kernels; PBLUP and P-RKHS, phenomic linear and Gaussian kernels; G+PBLUP and G+P-RKHS, combined genomic and phenomic kernels.

#### New combinations (T2)

For clover biomass, BLUP and GBLUP gave 0.36 and 0.37 in AL_2023 and −0.04 to 0.09 in the other trials, and PBLUP gave 0.11 to 0.43. For oat biomass, predictive ability ranged from −0.06 to 0.28 across models and trials. For total biomass, BLUP and GBLUP gave −0.05 to 0.17 and PBLUP 0.11 to 0.32. For clover proportion, BLUP and GBLUP gave −0.16 to 0.41 and PBLUP 0.06 to 0.49. Across traits and trials, GBLUP differed from BLUP by −0.08 to 0.03, and PBLUP differed from BLUP by −0.06 to 0.23.

#### New clover families (T1_CC)

For clover GMA, GBLUP predictive ability ranged from −0.02 to 0.18 for clover biomass and from −0.04 to 0.32 for clover proportion, with the highest value for both traits in AL_2023, and from −0.05 to 0.03 for total biomass and −0.13 to 0.04 for oat biomass. In AL_2023, G-RKHS gave 0.20 for clover biomass and 0.28 for clover proportion. PBLUP gave 0.34 to 0.73 for clover biomass, 0.01 to 0.53 for oat biomass, 0.28 to 0.54 for total biomass, and 0.34 to 0.73 for clover proportion. G+PBLUP differed from PBLUP by −0.08 to 0.03 and G+P-RKHS from P-RKHS by −0.04 to 0.05, and P-RKHS was lower than PBLUP in 14 of 16 trait × trial cases. For the combination value of new families, GBLUP predictive ability ranged from −0.11 to 0.27 and PBLUP from 0.04 to 0.53.

#### New oat lines (T1_OAT)

With four oat clusters and one run, the oat GMA predictive ability of GBLUP ranged from −0.52 to 0.23 and that of PBLUP from −0.14 to 0.69 across traits and trials. For oat biomass, GBLUP gave −0.52, −0.03, 0.14, and 0.17 and PBLUP 0.37, 0.38, 0.01, and 0.27. G+PBLUP differed from PBLUP by −0.61 to 0.17.

#### Both parents new (T0)

For clover GMA, GBLUP predictive ability ranged from −0.16 to 0.33, with the highest values in AL_2023 for clover biomass (0.17) and clover proportion (0.33), and PBLUP ranged from 0.07 (oat biomass, AL_2023) to 0.74 (clover proportion, AL_2023). For oat GMA, GBLUP ranged from −0.51 to 0.17 and PBLUP from −0.13 to 0.69. For the combination value, GBLUP ranged from −0.17 to 0.12 and PBLUP from 0.00 to 0.49..

### 3.5 Prediction across environments

Predictive abilities across environments are shown in Figure 5 and Table S12.

**Figure 5.**
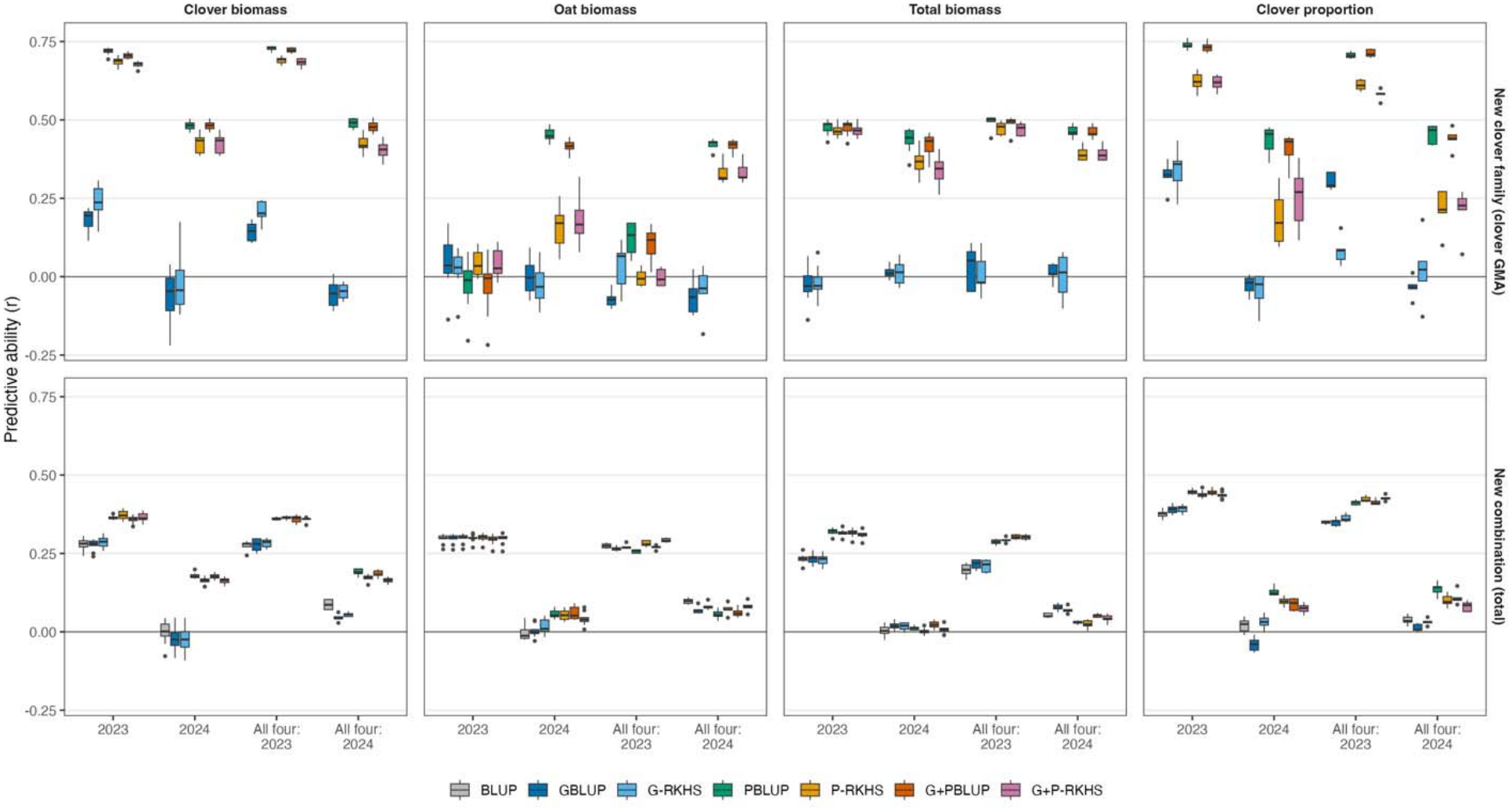
Predictive ability on across-environment BLUEs for new clover families (T1_CC, clover GMA) and new combinations (T2, combination value) for the 2023 cohort (MET_2023), the 2024 cohort (MET_2024), and all four trials (MET_All4, scored within each cohort). Boxes summarize 10 cross-validation repeats (five for MET_All4). BLUP is not shown for T1_CC. Values are given in Table S12. AL, Auburn, Alabama; FL, Citra, Florida; GMA, general mixing ability; SMA, specific mixing ability; BLUP, identity relationship matrices; GBLUP and G-RKHS, genomic linear and Gaussian kernels; PBLUP and P-RKHS, phenomic linear and Gaussian kernels; G+PBLUP and G+P-RKHS, combined genomic and phenomic kernels.

#### New clover families (T1_CC)

In MET_2023, the clover GMA predictive ability of GBLUP was 0.18 for clover biomass, 0.33 for clover proportion, 0.04 for oat biomass, and −0.03 for total biomass; G-RKHS gave 0.24, 0.34, 0.03, and −0.02, and PBLUP 0.72, 0.74, −0.03, and 0.48. In MET_2024, GBLUP gave −0.06, −0.03, 0.00, and 0.01, and PBLUP 0.48, 0.44, 0.45, and 0.44. In MET_All4, scored within the 2023 cohort, GBLUP gave 0.14, 0.30, −0.07, and 0.03, G-RKHS 0.21, 0.08, 0.03, and 0.01, and PBLUP 0.73, 0.71, 0.12, and 0.49; within the 2024 cohort, GBLUP gave −0.05, −0.03, −0.06, and 0.01, and PBLUP 0.49, 0.45, 0.42, and 0.46 (traits in the same order).

#### New combinations (T2)

In MET_2023, predictive ability was 0.28, 0.38, 0.23, and 0.30 with BLUP, 0.28, 0.39, 0.23, and 0.30 with GBLUP, and 0.36, 0.45, 0.32, and 0.30 with PBLUP for clover biomass, clover proportion, total biomass, and oat biomass, respectively. In MET_2024, predictive ability was 0.02 or less with BLUP for all traits and 0.18, 0.13, 0.01, and 0.06 with PBLUP. MET_All4 values within the 2023 cohort were within 0.04 of the MET_2023 values for each trait and model.

#### New oat lines (T1_OAT) and both parents new (T0)

Oat GMA predictive ability ranged from −0.43 to 0.17 with GBLUP and from −0.27 to 0.67 with PBLUP across the three sets. For clover GMA in T0, values followed those in T1_CC: GBLUP gave 0.20 and 0.34 and PBLUP 0.71 and 0.73 for clover biomass and clover proportion in MET_2023.

### 3.6 Prediction across sites

Predictive ability for clover GMA at the other location is shown in Figure 6; values for all models, including combination-value and oat GMA results, are given in Table S13.

**Figure 6.**
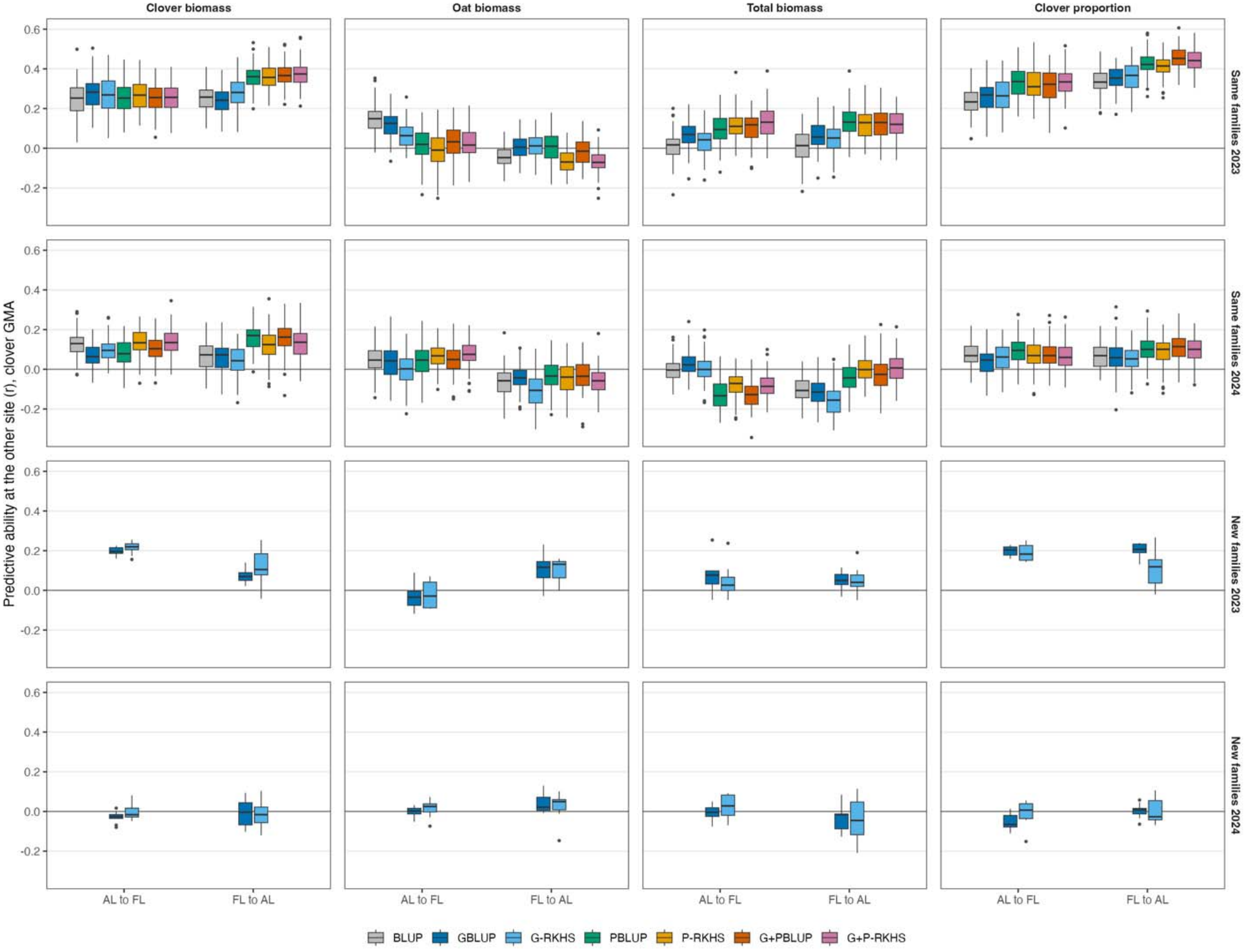
Predictive ability of clover GMA at the other location. Same families: models trained at one location and scored at the other; boxes summarize 100 bootstrap resamples of target-location families. New families: test families removed at both locations; boxes summarize 10 cross-validation repeats, and only BLUP and genomic models were fitted (BLUP not shown). Values are given in Table S13. AL, Auburn, Alabama; FL, Citra, Florida; GMA, general mixing ability; SMA, specific mixing ability; BLUP, identity relationship matrices; GBLUP and G-RKHS, genomic linear and Gaussian kernels; PBLUP and P-RKHS, phenomic linear and Gaussian kernels; G+PBLUP and G+P-RKHS, combined genomic and phenomic kernels.

#### Same families

In 2023, BLUP, GBLUP, and PBLUP gave 0.25, 0.26, and 0.24 for clover biomass from AL to FL and 0.25, 0.24, and 0.36 from FL to AL, and 0.23, 0.25, and 0.33 for clover proportion from AL to FL and 0.33, 0.35, and 0.43 from FL to AL. For total biomass, predictive ability ranged from 0.01 to 0.13 across models and directions, and for oat biomass from −0.06 to 0.14. In 2024, clover GMA predictive ability ranged from −0.16 to 0.16 across traits, directions, and models. For the combination value at the target location in 2023, BLUP, GBLUP, and PBLUP gave 0.18 to 0.31 for clover biomass and clover proportion, 0.11 to 0.18 for total biomass, and 0.04 to 0.21 for oat biomass; in 2024, all models gave −0.10 to 0.07.

#### New families

For families new at both locations in 2023, GBLUP gave 0.20 (AL to FL) and 0.07 (FL to AL) for clover biomass and 0.20 in both directions for clover proportion, and G-RKHS gave 0.21 and 0.12, and 0.19 and 0.11, respectively. For total and oat biomass in 2023, GBLUP gave −0.03 to 0.11. In 2024, GBLUP and G-RKHS gave −0.05 to 0.04 for all traits.

### 3.7 Forward prediction

Predictive ability of models trained on the 2023 cohort and used to predict the 2024 cohort is given in Table 4. For clover GMA, GBLUP gave 0.02 (AL) and −0.02 (FL) for clover biomass, 0.05 and −0.05 for clover proportion, 0.09 and −0.05 for total biomass, and 0.01 and −0.12 for oat biomass, and G-RKHS gave values within 0.08 of GBLUP for each trait and location. For the combination value, BLUP gave 0.17 (AL) and 0.03 (FL) for clover biomass, and GBLUP gave 0.10 and −0.05; for the other traits, all models gave values from 0.01 to 0.11.

**Table 4.** Predictive ability of models trained on the 2023 cohort and used to predict the 2024 cohort at each location, for the clover general mixing ability (GMA) of 2024 families and for the combination value of 2024 clover family × oat line combinations.

|  |  | **Clover GMA** |  | **Combination value** |  |
| **Trait** | **Model** | **AL** | **FL** | **AL** | **FL** |
|---|---|---|---|---|---|
| Clover biomass | BLUP | – | – | 0.17 | 0.03 |
|  | GBLUP | 0.02 | -0.02 | 0.10 | -0.05 |
|  | G-RKHS | 0.00 | 0.03 | 0.08 | -0.02 |
| Oat biomass | BLUP | – | – | 0.04 | 0.06 |
|  | GBLUP | 0.01 | -0.12 | 0.07 | 0.06 |
|  | G-RKHS | 0.04 | -0.11 | 0.07 | 0.07 |
| Total biomass | BLUP | – | – | 0.02 | 0.08 |
|  | GBLUP | 0.09 | -0.05 | 0.01 | 0.05 |
|  | G-RKHS | 0.09 | -0.05 | 0.02 | 0.07 |
| Clover proportion | BLUP | – | – | 0.09 | 0.04 |
|  | GBLUP | 0.05 | -0.05 | 0.10 | 0.04 |
|  | G-RKHS | 0.07 | 0.03 | 0.11 | 0.04 |

Pearson correlation between predictions and 2024 BLUEs from one fit per location; no standard deviation is available. Clover GMA was scored on 168 to 175 genotyped 2024 families and the combination value on 439 to 500 combinations. The clover genomic relationship matrix used SNPs shared by the two cohorts. Phenomic models were not fitted because vegetation index features from different years and flight dates could not be represented by a shared phenomic kernel. –, not scored: the BLUP prediction of GMA for a family not in the training cohort is zero. AL, Auburn, Alabama; FL, Citra, Florida; BLUP, identity relationship matrices; GBLUP and G-RKHS, genomic linear and Gaussian kernels.

### 3.8 Stability of genomic prediction across clover genotype assignments

#### Clover genotype assignment

GBLUP predictive ability in 2023 was compared using relationship matrices built from the corrected genotypes, from verified families only, and from the original sample labels, scored on the same verified test families (Table S14). The corrected and verified matrices differed by 0.02 or less for every trait, trial, and scenario. For the clover GMA of new families (T1_CC) in AL_2023, the corrected, verified, and original matrices gave 0.18, 0.18, and 0.09 for clover biomass, 0.30, 0.29, and 0.21 for clover proportion, −0.10, −0.09, and −0.07 for total biomass, and 0.03, 0.03, and −0.01 for oat biomass. In FL_2023, the corresponding values were 0.13, 0.13, and 0.26 for clover biomass, 0.11, 0.11, and 0.22 for clover proportion, 0.02, 0.01, and 0.16 for total biomass, and −0.13, −0.11, and −0.08 for oat biomass. For new combinations (T2), the three matrices gave values within 0.04 of each other for every trait and trial.

#### One-stage analysis

In AL_2023, the clover GMA predictive ability of GBLUP for T1_CC was 0.14 with a one-stage model fitted to plot data and 0.18 with the two-stage model for clover biomass, 0.30 and 0.32 for clover proportion, −0.09 and −0.05 for total biomass, and 0.01 and 0.04 for oat biomass. The correlation between the two approaches across the ten repeats was 0.92, 0.92, 0.71, and 0.30 for the four traits, respectively. Clover GMA reliability was 0.74 (one stage) and 0.55 (two stage) for clover biomass, 0.71 and 0.59 for clover proportion, and 0.36 and 0.18 for total biomass; for oat biomass, it was 0.19 in the one-stage model, and the two-stage variance was at the boundary. SMA reliability ranged from 0.49 to 0.75 in the one-stage model; in the two-stage model, it was 0.05 for total biomass and clover proportion, and the SMA variance was at the boundary for clover and oat biomass (Table S15).

### 3.9 Phenotypic correlations between vegetation indices and biomass

Correlations between the season mean of each VI and the biomass traits are shown in Figure 7 and given below in the order AL_2023, FL_2023, AL_2024, and FL_2024; flight-specific correlations are given in Table S5. For clover biomass, the highest correlation was 0.47 (CIg), 0.41 (CIg), 0.57 (CIg), and 0.44 (MCARI). For oat biomass, it was 0.56 (GRVI), 0.21 (MTCI), 0.26 (GRVI), and 0.47 (MTCI). For total biomass, it was 0.40 (NDVI), 0.37 (CIg), 0.51 (GWDRVI), and 0.56 (NDRE). For clover proportion, it was 0.29 (NDVI), 0.42 (CIg), 0.29 (MCARI), and 0.40 (MCARI). For each trait and trial, the lowest correlation was with TCARI or TCARI/OSAVI and ranged from −0.51 (clover biomass, AL_2024) to −0.09 (oat biomass, FL_2023 and AL_2024). Across all four trials, after standardization within trial, the highest correlations were 0.45 (CIg) for clover biomass, 0.31 (MTCI) for oat biomass, 0.44 (CIg) for total biomass, and 0.32 (MCARI) for clover proportion.

**Figure 7.**
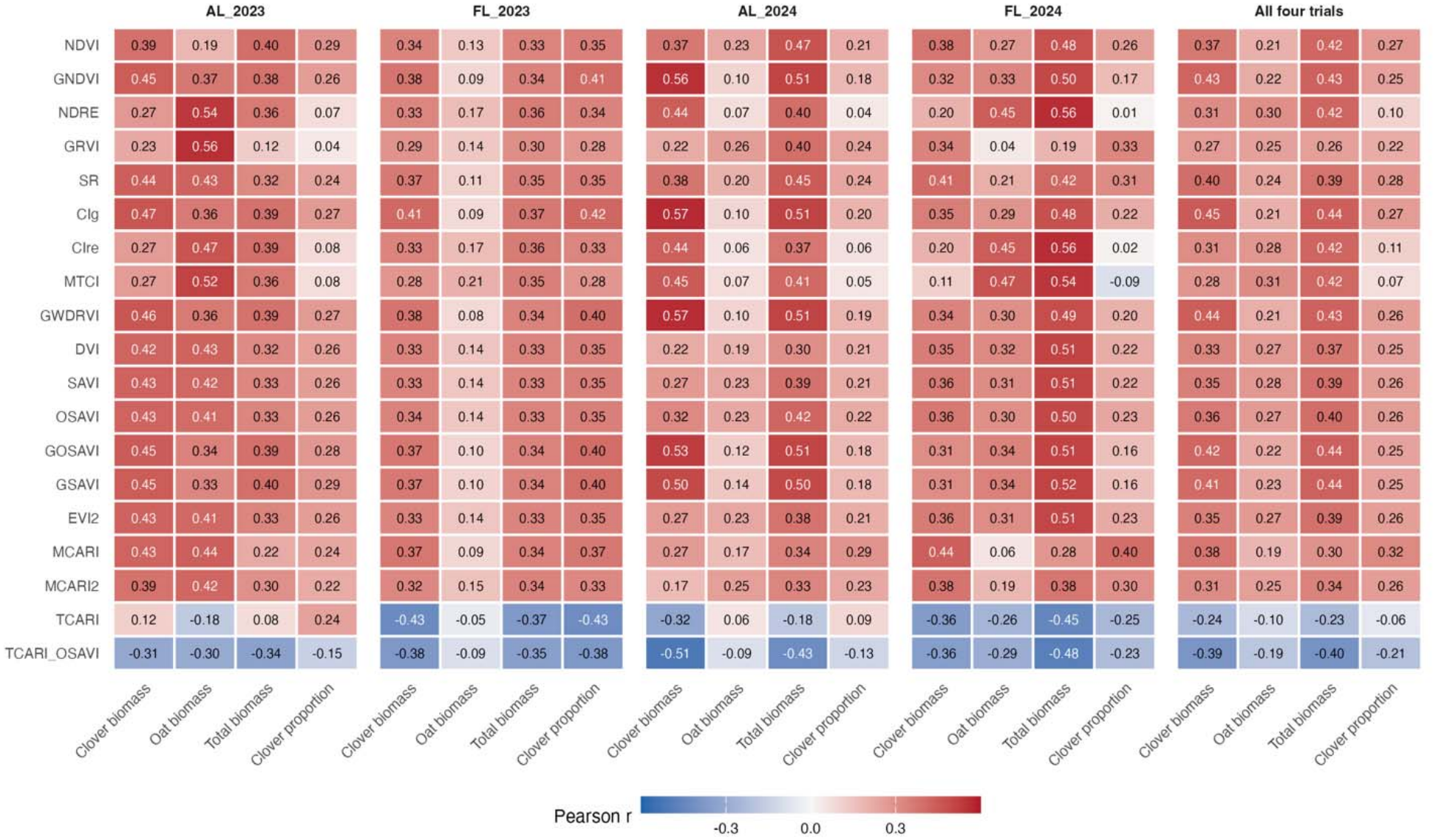
Pearson correlations between the season mean of each vegetation index and clover biomass, oat biomass, total biomass, and clover proportion, calculated from combination BLUEs in each trial and across all four trials after standardization within trial. The season mean of each index is the mean of its BLUEs over all flights in the trial. These are phenotypic, not genetic, correlations; flight-specific values are given in Table S5. AL, Auburn, Alabama; FL, Citra, Florida.

## 4. DISCUSSION

Mixture breeding presents a combinatorial challenge: hundreds of clover families and dozens of oat lines create more pairings than can be field-tested, making prediction necessary for selection (Bančič et al., 2021; Wolfe et al., 2021). This study compared genomic, UAV phenomic, and combined prediction across several breeding decisions in a crimson clover × oat system in which both species were genotyped. Clover-family differences were detected mainly for clover biomass and clover proportion in the 2023 cohort and were weak or absent in 2024. Genomic prediction ranked new clover families only where family differences were clear and did not yet transfer to the next cohort. Phenomic models predicted the performance of families already established in the field.

### 4.1. Breeding objectives and the role of each species

Oat formed more than half of the harvested biomass in all four trials, consistent with the lower competitive ability of legumes in cereal mixtures (Holland and Brummer, 1999; Annicchiarico and Calastri, 2026), and the main genetic terms differed among traits. Clover GMA was detected mainly for clover biomass and clover proportion, whereas clover GMA for total biomass was small and not consistently detected, and oat GMA was detected more consistently for oat and total biomass. For clover biomass, the clover and oat GMA terms are analogous to a clover producer effect and an oat associate effect in the framework of Haug et al. (2021); no formal producer–associate model was fitted, and the analogy does not extend to a ratio such as clover proportion. These patterns address the question of which species to breed (Annicchiarico et al., 2019): selection among clover families can change the clover contribution to the mixture, and selection among oat lines acts more directly on oat and total biomass.

SMA was detected in some trials and varied with location, so specific pairings require evaluation and confirmation in their target environments.

Because clover share and total biomass showed different GMA patterns, a gain in one cannot be assumed to bring a gain in the other. Mixture breeding usually seeks total yield while keeping both species productive (Annicchiarico et al., 2019), and Wright (1985) framed mixture selection around the yields of both component species. For this program, the objective can be defined as total mixture biomass plus a target for clover biomass or clover share, with oat biomass monitored. Because total biomass is the sum of the two components, an index that weights total and both components separately would count yield twice. The data show different GMA patterns among these traits but do not establish a genetic trade-off between them.

The oat partner is part of the selection environment for clover. Oat GMA was significant for clover proportion in three of four trials, and Sampoux et al. (2020) showed that the response to GMA selection depends on the companion population. The same contrast appears between systems: in pea–barley, pea GMA was prominent for total mixture yield and SMA was absent (Haug et al., 2023), whereas here clover GMA for total biomass was not consistently detected and SMA × location was detected. These results support breeding objectives and tester designs specific to each species pair. The 2023 and 2024 cohorts comprised different families, and year was confounded with breeding cycle, so the weaker clover signal in 2024 cannot be attributed to genetic change or to environmental conditions.

### 4.2. General mixing ability and specific pairings

Wolfe et al. (2021) distinguished two tiers of selection in multi-species breeding: selection within each species of parents to recombine, and selection of interspecific combinations to release, for example as co-cultivar seed packages. The two tiers correspond to different questions in this program. Recombination breaks the exact pairing, so GMA is the relevant criterion for clover families intended as parents and for broad use. SMA remains relevant when a specific clover–oat pairing is the product being considered, and Sampoux et al. (2020) showed that the value of each criterion depends on the genetic variance–covariance structure and on whether response is measured before or after recombination.

SMA was large in some single trials, but the across-location SMA main effect was at or near zero and not statistically supported, whereas SMA × location was significant for every trait, so pair-specific deviations were location dependent. Cross-site prediction of combination values was modest in 2023 and weak in 2024. Empirical estimates of SMA have rarely been significant in mixture studies (Collins & Rhodes, 1989; Holland & Brummer, 1999; Forst et al., 2019), and pea–barley trials found no SMA for total mixture yield (Haug et al., 2023). Wolfe et al. (2021) noted that genotype × genotype interaction is a special case of genotype × environment interaction in which the companion’s genetic covariance plays the role of the environment, and the location dependence of SMA observed here fits that view. A pairing should therefore be confirmed in its target environment before it is recommended. General mixing ability was moderately consistent between Auburn and Citra in the 2023 cohort, so clover families need evaluation with several oat testers at both locations. Dividing each family’s seed between the two sites provides this. The incomplete factorial estimates GMA for many families at a fraction of the cost of a full factorial (Haug et al., 2021), and the combinations to test can be chosen so that each genotype meets a representative sample of the other species (Wolfe et al., 2021; Kinoshita & Iwata, 2026).

### 4.3. Genomic prediction as a development goal

Markers are valuable in mixture breeding mainly because they can rank families before mixture testing (Bančič et al., 2021; Wolfe et al., 2021). Genomic prediction of new clover-family GMA was low in most tests and was clearest for clover biomass and clover proportion in AL_2023, the trial with the clearest family differences. Relationship matrices built from the corrected genotypes and from verified families only gave nearly the same predictive abilities (differences of 0.02 or less), so the pool assigned to families with disagreeing pools does not explain the low values. Matrices built from the original sample labels gave lower values at AL and higher values at FL (Table S14), so 2023 genomic predictive ability at each site depended on which pool represented a family. Fewer than 200 genotyped families entered each trial, half-sib family means capture only part of the additive variance, and pooled allele frequencies describe family means rather than the plants that are recombined, and the pools were genotyped at low read depth with imputation (Ashraf et al., 2014; Andrade et al., 2022). The present data cannot separate the contributions of genetic signal, relatedness between cohorts, environment, and pooled genotyping.

For new combinations whose clover and oat parents had each been tested (T2), the target was the combination value, and GBLUP and BLUP gave broadly similar predictive abilities. Because BLUP had no SMA term, this comparison reflects both the relationship matrices and the SMA term and is not a pure test of the contribution of markers. The incomplete factorial already supplies phenotypic information on tested parents, so the main use of markers is for families not yet tested in mixture.

Prediction from the 2023 to the 2024 cohort was close to zero. The 2024 families descended from 2023 maternal plants selected on their families’ mixture performance and then on seed availability from the spaced-plant nursery, so families that performed well in mixture but lacked seed were dropped. The forward test therefore ranked families within a selected and partly seed-limited subset, involved a single transition between cohorts, and confounded year with breeding cycle. It is a caution about transferability in this population rather than a definitive test of genomic selection in crimson clover, but it shows that genomic prediction cannot yet replace mixture testing of new families. Annicchiarico et al. (2021) provided an empirical precedent for genomic selection of a legume tested with cereal partners, with only the legume genotyped and with different populations and validation tasks; simulations show gains from genomic selection in intercrop breeding under assumed accuracies (Bančič et al., 2021); and in white clover, combining among-family phenotypic selection with within-family genomic selection was predicted to increase gain (Ehoche et al., 2025). These are expected or precedent gains, not evidence that the current predictions will raise gain here. Reaching that point requires a training population that accumulates across cycles, with each cohort genotyped and evaluated in mixture, genotyping of the selected parents or more plants per pool, and forward validation across more than one cohort transition. Predictive abilities here are correlations with BLUEs, not estimates of genetic accuracy, and realized gain was not measured.

Oat lines were not predicted across kinship clusters. With 25 genotyped lines in four clusters, new oat lines will need mixture evaluation before use as testers.

### 4.4. Phenomics for decisions within the season

The phenomic models used the UAV features of the test families themselves. This is appropriate for in-season prediction, but it is a different target from genomic selection: the results describe how well the canopy predicts the harvested phenotype of families already in the field, not preplant prediction or genetic selection accuracy (Wang et al., 2025). Phenomic prediction therefore cannot substitute for genomic prediction when the decision is made before planting. Its potential use is to rank established families and to reduce hand harvest and sorting, a labor-intensive phenotyping step in this system. That use was not tested here; it is supported by the partial-harvest results of the companion study (Oyebode et al., 2026a). Similar patterns have been reported in alfalfa (Biswas et al., 2021; Sipowicz et al., 2026) and oat–pea mixtures (Kigoni et al., 2026).

In 2023, phenomic data from one location predicted clover biomass and clover proportion of the same families at the other location about as well as or better than markers, without data from the target location. Transfer was weaker for total and oat biomass, and in 2024 predictive ability across locations was low for all models. Individual vegetation indices were only moderately correlated with biomass, and the best index varied among trials, consistent with information being spread across indices and flight dates. The indices were more strongly correlated with biomass than with clover proportion, and they predicted clover proportion only moderately. Imaging of species composition is a future opportunity for more direct phenomic selection on clover share.

Adding genomic kernels to phenomic models changed new-family predictions little, and Gaussian phenomic models were often lower than the linear model, so the two sources were not shown to be complementary here. In wheat, combined kernels helped when markers and spectra each carried independent information (Montesinos-López et al., 2026; Gerard et al., 2026; Crossa et al., 2026a and b); here the genomic kernel carried little signal. Because the combined model lost little, it can be retained while the genomic training population grows.

### 4.5. Implications and limitations

The results support a staged program. Clover families are evaluated in an incomplete factorial with several oat testers at both locations and selected on GMA, with total biomass and a clover target in the objective and oat biomass monitored. Specific pairings are advanced only after confirmation in the target environment. UAV phenomics is used within the season, and genomic selection is developed across cycles and used before planting only after forward prediction has been demonstrated. Open questions are whether genomic SMA adds to genomic GMA, whether a genomic × phenomic interaction kernel helps once the genomic signal is stronger, how producer and associate effects contribute to clover GMA, and how pure-stand and mixture data can be modelled jointly (Oyebode et al., 2026b; Salomon et al., 2026).

With two cohorts, year, breeding cycle, and maternal-plant effects were confounded. Harvested plot length differed among trials, so biomass levels were not compared across trials. In 2023, genomic predictive ability varied with the source of the pooled genotype data (Table S14); SMA was estimated from few replicated combinations, and the selection objective rested on biomass only; nitrogen fixation, forage quality, and other traits that determine the value of a forage and cover crop mixture were not evaluated. Further cohorts evaluated with the same oat testers at both locations are needed to separate these effects.

## 5. CONCLUSIONS

In these crimson clover × oat trials, oat was the larger biomass component. Clover-family differences were expressed mainly in clover biomass and clover share; clover GMA for total biomass was not consistently detected, and pair-specific performance was location dependent. Genomic prediction of new clover families was limited to the trial and cohort with the clearest family differences and did not yet predict the next cohort. Phenomic prediction ranked families already in the field and, in 2023, predicted clover biomass and clover proportion of the same families at the other location. A clover program for mixtures can select on GMA across oat testers, with families evaluated in their target locations and with an explicit objective for total biomass and clover contribution, use UAV phenomics for decisions within the season, and genotype every cohort to build the training population that genomic selection will require.

## ACKNOWLEDGMENTS

The authors gratefully acknowledge the support of the Auburn University E. V. Smith Research Center, the Plant Breeding Unit staff, and the University of Florida’s Plant Science Research and Education Unit, Citra staff. The authors also thank the USDA National Plant Germplasm System (NPGS) for providing the crimson clover accessions used to start the breeding population, the Cover Crops Breeding Network (CCBN) for providing seeds in year 2, the oat breeding programs of Dr. Ali Babar (University of Florida) and Dr. Steve Harrison (Louisiana State University), members of the SunGrains consortium (https://www.sungrains.org), for providing the oat lines, and the Cover Crop Breeding Network (CCBN) for providing crimson clover seed.

## SUPPLEMENTAL MATERIAL

## DECLARATION OF GENERATIVE AI AND AI-ASSISTED TECHNOLOGIES

During the preparation of this work, the authors used Claude (Anthropic) to assist with developing and debugging R code for the analyses and visualization of results. The authors reviewed and edited the generated code and outputs as needed to ensure accuracy and take full responsibility for the content of the published article.

## AUTHOR CONTRIBUTIONS

Oluwaseye Gideon Oyebode: Conceptualization; data curation; formal analysis; investigation; methodology; project administration; visualization; writing—original draft. Sandip Aryal: Investigation; data curation; methodology; project administration; writing—review and editing. Moses Chilenje: Investigation; data curation; writing—review and editing. Mark Philip Castillo: Investigation; data curation; methodology; project administration; writing—review and editing. Francis Manze: Investigation; methodology; writing—review and editing. Cynthia Idhigu Aghogho: Investigation; methodology; Data curation; writing—review and editing. Aditya Singh: Investigation; writing—review and editing. Esteban Rios: Conceptualization; investigation; methodology; project administration; Funding acquisition; supervision; writing—review and editing. Marnin Wolfe: Conceptualization; investigation; methodology; project administration; Funding acquisition; Software; supervision; writing— review and editing.

## 2.12 SOFTWARE AND DATA AVAILABILITY

Analyses were conducted in R version 4.4.1 (R Core Team, 2024) using ASReml-R version 4.2 (Butler et al., 2023), and figures were prepared using ggplot2 version 4.0.2 (Wickham, 2016). Genotype data for the clover families and oat lines used for prediction, relationship matrices, phenotypic and UAV data, cross-validation folds, result files and R code are available upon reasonable request from the corresponding author.

