## Supplementary tables and figures for "Integrating genomic and UAV phenomic data to predict mixing ability in crimson clover–oat mixtures"

Contents: Supplemental Tables S1 to S15 and Supplemental Figures S1 and S2. Data and code: see the Data Availability Statement in the main article.

**Table S1.** Site coordinates and planting and harvest dates of the four clover–oat mixture trials.

| **Trial** | **Site** | **Latitude (°N)** | **Longitude (°W)** | **Planting** | **Harvest** |
| --- | --- | --- | --- | --- | --- |
| AL 2023 | E.V. Smith Research and Extension Center, Plant Breeding Unit, Tallassee, AL | 32.5367 | 85.8921 | 8 Nov 2023 | 8 May 2024 |
| AL 2024 | E.V. Smith Research and Extension Center, Plant Breeding Unit, Tallassee, AL | 32.5367 | 85.8921 | 13 Nov 2024 | 16 Apr 2025 |
| FL 2023 | Plant Science Research and Education Unit, Citra, FL | 29.4037 | 82.1745 | 21 Nov 2023 | 1 May 2024 |
| FL 2024 | Plant Science Research and Education Unit, Citra, FL | 29.4037 | 82.1745 | 20 Nov 2024 | 29 Apr 2025 |

From Oyebode et al. (2026).

**Table S2.** UAV flight dates, days after planting and cumulative growing degree days for each trial.

| **Trial** | **Flight** | **Date** | **DAP** | **cGDD (°C d)** | **Plots** | **Sensor** |
| --- | --- | --- | --- | --- | --- | --- |
| AL 2023 | F1 | 07 Dec 2023 | 29 | 251 | 600 | DJI Mavic 3M |
| AL 2023 | F2 | 02 Feb 2024 | 86 | 547 | 600 | DJI Mavic 3M |
| AL 2023 | F3 | 26 Feb 2024 | 110 | 714 | 600 | DJI Mavic 3M |
| AL 2023 | F4 | 05 Apr 2024 | 149 | 1,132 | 600 | DJI Mavic 3M |
| AL 2023 | F5 | 07 Apr 2024 | 151 | 1,148 | 600 | DJI Mavic 3M |
| AL 2023 | F6 | 12 Apr 2024 | 156 | 1,214 | 600 | DJI Mavic 3M |
| AL 2023 | F7 | 17 Apr 2024 | 161 | 1,286 | 600 | DJI Mavic 3M |
| AL 2024 | F1 | 01 Feb 2025 | 80 | 480 | 600 | DJI Mavic 3M |
| AL 2024 | F2 | 11 Mar 2025 | 118 | 802 | 600 | DJI Mavic 3M |
| AL 2024 | F3 | 17 Mar 2025 | 124 | 870 | 600 | DJI Mavic 3M |
| AL 2024 | F4 | 19 Mar 2025 | 126 | 889 | 600 | DJI Mavic 3M |
| AL 2024 | F5 | 02 Apr 2025 | 140 | 1,054 | 600 | DJI Mavic 3M |
| AL 2024 | F6 | 10 Apr 2025 | 148 | 1,171 | 600 | DJI Mavic 3M |
| FL 2023 | F1 | 14 Feb 2024 | 85 | 886 | 505 | Headwall Nano-Hyperspec |
| FL 2023 | F2 | 04 Mar 2024 | 104 | 1,111 | 575 | Headwall Nano-Hyperspec |
| FL 2023 | F3 | 19 Mar 2024 | 119 | 1,356 | 584 | Headwall Nano-Hyperspec |
| FL 2023 | F4 | 05 Apr 2024 | 136 | 1,623 | 596 | Headwall Nano-Hyperspec |
| FL 2024 | F1 | 07 Feb 2025 | 79 | 813 | 587 | Headwall hyperspectral (resampled to 2023 bands) |
| FL 2024 | F2 | 03 Mar 2025 | 103 | 1,136 | 584 | Headwall hyperspectral (resampled to 2023 bands) |
| FL 2024 | F3 | 17 Mar 2025 | 117 | 1,338 | 598 | Headwall hyperspectral (resampled to 2023 bands) |
| FL 2024 | F4 | 11 Apr 2025 | 142 | 1,787 | 597 | Headwall hyperspectral (resampled to 2023 bands) |

From Oyebode et al. (2026).

**Table S3.** Vegetation indices calculated from the UAV reflectance data, with formulas and references.

| **Index** | **Formula** | **Reference** | **Scale-invariant** |
| --- | --- | --- | --- |
| NDVI | (NIR-R)/(NIR+R) | Rouse et al. 1974 | Yes |
| GNDVI | (NIR-G)/(NIR+G) | Gitelson et al. 1996 | Yes |
| NDRE | (NIR-RE)/(NIR+RE) | Barnes et al. 2000 | Yes |
| GRVI | (G-R)/(G+R) | Tucker 1979 | Yes |
| SR | NIR/R | Jordan 1969 | Yes |
| CIg | NIR/G-1 | Gitelson et al. 2003 | Yes |
| CIre | NIR/RE-1 | Gitelson et al. 2003 | Yes |
| MTCI | (NIR-RE)/(RE-R) | Dash and Curran 2004 | Yes |
| GWDRVI | (0.12NIR-G)/(0.12NIR+G) | after Gitelson 2004 | Yes |
| DVI | NIR-R | Richardson and Wiegand 1977 | No |
| SAVI | 1.5(NIR-R)/(NIR+R+0.5) | Huete 1988 | No |
| OSAVI | (NIR-R)/(NIR+R+0.16) | Rondeaux et al. 1996 | No |
| GOSAVI | (NIR-G)/(NIR+G+0.16) | Sripada et al. 2006 | No |
| GSAVI | 1.5(NIR-G)/(NIR+G+0.5) | Sripada et al. 2006 | No |
| EVI2 | 2.5(NIR-R)/(NIR+2.4R+1) | Jiang et al. 2008 | No |
| MCARI | [(RE-R)-0.2(RE-G)](RE/R) | Daughtry et al. 2000 | No |
| TCARI | 3[(RE-R)-0.2(RE-G)(RE/R)] | Haboudane et al. 2002 | No |
| TCARI_OSAVI | TCARI/OSAVI | Haboudane et al. 2002 | No |
| MCARI2 | 1.5[2.5(NIR-R)-1.3(NIR-G)]/sqrt((2NIR+1)^2-(6NIR-5sqrt(R))-0.5) | Haboudane et al. 2004 | No |

From Oyebode et al. (2026).

**Table S4.** Clover families by cohort, genotype assignment rule and status after the AL and FL pool comparison.

| **Cohort** | **Genotype_rule** | **Status** | **Families** |
| --- | --- | --- | --- |
| 2023 | UF pool used: AU pool disagrees | genotyped, confirmed | 73 |
| 2023 | verified: AU and UF pools agree, averaged | genotyped, confirmed | 56 |
| 2023 | UF pool only | genotyped, confirmed | 10 |
| 2023 | as chosen (override, UF_pool) | genotyped, confirmed | 3 |
| 2023 | AU pool used: progeny match the AU pool | genotyped, confirmed | 1 |
| 2023 | AU pool only, unverified | genotyped, not confirmed | 16 |
| 2023 | excluded: AU pool only, inside mismatch block | not genotyped | 14 |
| 2023 | no sample found (not genotyped) | not genotyped | 6 |
| 2024 | AU pool only, season passed site check | genotyped, confirmed | 129 |
| 2024 | UF pool only | genotyped, confirmed | 26 |
| 2024 | verified: AU and UF pools agree, averaged | genotyped, confirmed | 14 |
| 2024 | as chosen (exact_normalised, AU_plant) | genotyped, confirmed | 5 |
| 2024 | UF pool used: AU pool disagrees | genotyped, confirmed | 1 |
| 2024 | no sample found (not genotyped) | not genotyped | 31 |

Checked genotypes were compared against a second pool or taken from an FL pool (Section 2.4).

**Table S5.** Phenotypic correlations between vegetation indices and biomass traits at each flight.

| **Trial** | **Flight** | **VI** | **Clover biomass** | **Oat biomass** | **Total biomass** | **Clover proportion** |
| --- | --- | --- | --- | --- | --- | --- |
| AL_2023 | F1 (29 DAP) | CIg | 0.04 | -0.06 | 0.26 | 0.09 |
| AL_2023 | F1 (29 DAP) | CIre | -0.11 | -0.13 | -0.14 | 0.01 |
| AL_2023 | F1 (29 DAP) | DVI | 0.14 | 0.16 | 0.42 | 0.06 |
| AL_2023 | F1 (29 DAP) | EVI2 | 0.17 | 0.18 | 0.40 | 0.08 |
| AL_2023 | F1 (29 DAP) | GNDVI | 0.05 | -0.06 | 0.26 | 0.09 |
| AL_2023 | F1 (29 DAP) | GOSAVI | 0.06 | -0.05 | 0.30 | 0.09 |
| AL_2023 | F1 (29 DAP) | GRVI | 0.19 | 0.20 | -0.13 | 0.11 |
| AL_2023 | F1 (29 DAP) | GSAVI | 0.07 | -0.04 | 0.32 | 0.09 |
| AL_2023 | F1 (29 DAP) | GWDRVI | 0.05 | -0.06 | 0.26 | 0.09 |
| AL_2023 | F1 (29 DAP) | MCARI | 0.17 | 0.29 | 0.37 | 0.05 |
| AL_2023 | F1 (29 DAP) | MCARI2 | 0.18 | 0.20 | 0.34 | 0.08 |
| AL_2023 | F1 (29 DAP) | MTCI | -0.07 | -0.14 | -0.14 | 0.04 |
| AL_2023 | F1 (29 DAP) | NDRE | -0.11 | -0.13 | -0.13 | 0.01 |
| AL_2023 | F1 (29 DAP) | NDVI | 0.22 | 0.21 | 0.07 | 0.14 |
| AL_2023 | F1 (29 DAP) | OSAVI | 0.20 | 0.21 | 0.31 | 0.12 |
| AL_2023 | F1 (29 DAP) | SAVI | 0.17 | 0.18 | 0.40 | 0.09 |
| AL_2023 | F1 (29 DAP) | SR | 0.22 | 0.21 | 0.06 | 0.14 |
| AL_2023 | F1 (29 DAP) | TCARI | 0.15 | 0.24 | 0.37 | 0.04 |
| AL_2023 | F1 (29 DAP) | TCARI_OSAVI | 0.05 | 0.25 | 0.21 | -0.07 |
| AL_2023 | F2 (86 DAP) | CIg | 0.03 | 0.38 | 0.38 | -0.12 |
| AL_2023 | F2 (86 DAP) | CIre | 0.08 | 0.45 | 0.29 | -0.08 |
| AL_2023 | F2 (86 DAP) | DVI | -0.04 | 0.13 | 0.35 | -0.06 |
| AL_2023 | F2 (86 DAP) | EVI2 | -0.05 | 0.17 | 0.39 | -0.08 |
| AL_2023 | F2 (86 DAP) | GNDVI | 0.03 | 0.38 | 0.37 | -0.12 |
| AL_2023 | F2 (86 DAP) | GOSAVI | 0.03 | 0.36 | 0.38 | -0.11 |
| AL_2023 | F2 (86 DAP) | GRVI | -0.19 | -0.18 | 0.22 | -0.08 |
| AL_2023 | F2 (86 DAP) | GSAVI | 0.02 | 0.34 | 0.38 | -0.10 |
| AL_2023 | F2 (86 DAP) | GWDRVI | 0.03 | 0.38 | 0.38 | -0.12 |
| AL_2023 | F2 (86 DAP) | MCARI | -0.08 | 0.04 | 0.33 | -0.06 |
| AL_2023 | F2 (86 DAP) | MCARI2 | -0.09 | 0.02 | 0.32 | -0.06 |
| AL_2023 | F2 (86 DAP) | MTCI | 0.07 | 0.44 | 0.32 | -0.09 |
| AL_2023 | F2 (86 DAP) | NDRE | 0.08 | 0.45 | 0.29 | -0.08 |
| AL_2023 | F2 (86 DAP) | NDVI | -0.04 | 0.27 | 0.39 | -0.11 |
| AL_2023 | F2 (86 DAP) | OSAVI | -0.04 | 0.23 | 0.39 | -0.10 |
| AL_2023 | F2 (86 DAP) | SAVI | -0.04 | 0.19 | 0.38 | -0.08 |
| AL_2023 | F2 (86 DAP) | SR | -0.04 | 0.26 | 0.42 | -0.11 |
| AL_2023 | F2 (86 DAP) | TCARI | -0.07 | -0.25 | -0.09 | 0.05 |
| AL_2023 | F2 (86 DAP) | TCARI_OSAVI | -0.03 | -0.43 | -0.39 | 0.15 |
| AL_2023 | F3 (110 DAP) | CIg | 0.05 | 0.50 | 0.40 | -0.15 |
| AL_2023 | F3 (110 DAP) | CIre | 0.02 | 0.38 | 0.49 | -0.12 |
| AL_2023 | F3 (110 DAP) | DVI | 0.17 | 0.62 | 0.06 | -0.04 |
| AL_2023 | F3 (110 DAP) | EVI2 | 0.16 | 0.66 | 0.08 | -0.06 |
| AL_2023 | F3 (110 DAP) | GNDVI | 0.07 | 0.53 | 0.37 | -0.15 |
| AL_2023 | F3 (110 DAP) | GOSAVI | 0.07 | 0.51 | 0.38 | -0.14 |
| AL_2023 | F3 (110 DAP) | GRVI | 0.12 | 0.64 | 0.05 | -0.07 |
| AL_2023 | F3 (110 DAP) | GSAVI | 0.07 | 0.49 | 0.38 | -0.13 |
| AL_2023 | F3 (110 DAP) | GWDRVI | 0.06 | 0.51 | 0.39 | -0.15 |
| AL_2023 | F3 (110 DAP) | MCARI | 0.15 | 0.63 | 0.02 | -0.05 |
| AL_2023 | F3 (110 DAP) | MCARI2 | 0.15 | 0.61 | 0.04 | -0.04 |
| AL_2023 | F3 (110 DAP) | MTCI | 0.03 | 0.38 | 0.50 | -0.11 |
| AL_2023 | F3 (110 DAP) | NDRE | 0.03 | 0.39 | 0.49 | -0.12 |
| AL_2023 | F3 (110 DAP) | NDVI | 0.01 | 0.37 | 0.40 | -0.13 |
| AL_2023 | F3 (110 DAP) | OSAVI | 0.15 | 0.68 | 0.09 | -0.08 |
| AL_2023 | F3 (110 DAP) | SAVI | 0.16 | 0.66 | 0.08 | -0.06 |
| AL_2023 | F3 (110 DAP) | SR | 0.14 | 0.72 | 0.09 | -0.09 |
| AL_2023 | F3 (110 DAP) | TCARI | 0.09 | -0.17 | -0.15 | 0.13 |
| AL_2023 | F3 (110 DAP) | TCARI_OSAVI | -0.03 | -0.46 | -0.46 | 0.19 |
| AL_2023 | F4 (149 DAP) | CIg | 0.34 | 0.10 | 0.33 | 0.27 |
| AL_2023 | F4 (149 DAP) | CIre | 0.28 | 0.72 | 0.22 | 0.03 |
| AL_2023 | F4 (149 DAP) | DVI | 0.33 | 0.43 | 0.25 | 0.18 |
| AL_2023 | F4 (149 DAP) | EVI2 | 0.33 | 0.27 | 0.27 | 0.23 |
| AL_2023 | F4 (149 DAP) | GNDVI | 0.34 | 0.06 | 0.31 | 0.29 |
| AL_2023 | F4 (149 DAP) | GOSAVI | 0.35 | 0.11 | 0.30 | 0.29 |
| AL_2023 | F4 (149 DAP) | GRVI | 0.12 | -0.01 | 0.09 | 0.13 |
| AL_2023 | F4 (149 DAP) | GSAVI | 0.35 | 0.14 | 0.28 | 0.28 |
| AL_2023 | F4 (149 DAP) | GWDRVI | 0.34 | 0.09 | 0.32 | 0.27 |
| AL_2023 | F4 (149 DAP) | MCARI | 0.31 | 0.32 | 0.17 | 0.19 |
| AL_2023 | F4 (149 DAP) | MCARI2 | 0.29 | 0.39 | 0.24 | 0.16 |
| AL_2023 | F4 (149 DAP) | MTCI | 0.28 | 0.70 | 0.21 | 0.04 |
| AL_2023 | F4 (149 DAP) | NDRE | 0.28 | 0.71 | 0.21 | 0.03 |
| AL_2023 | F4 (149 DAP) | NDVI | 0.27 | 0.05 | 0.27 | 0.25 |
| AL_2023 | F4 (149 DAP) | OSAVI | 0.29 | 0.13 | 0.24 | 0.25 |
| AL_2023 | F4 (149 DAP) | SAVI | 0.34 | 0.29 | 0.28 | 0.23 |
| AL_2023 | F4 (149 DAP) | SR | 0.27 | 0.09 | 0.29 | 0.21 |
| AL_2023 | F4 (149 DAP) | TCARI | 0.12 | -0.14 | 0.08 | 0.23 |
| AL_2023 | F4 (149 DAP) | TCARI_OSAVI | -0.20 | 0.12 | -0.18 | -0.23 |
| AL_2023 | F5 (151 DAP) | CIg | 0.42 | 0.06 | 0.24 | 0.31 |
| AL_2023 | F5 (151 DAP) | CIre | 0.21 | 0.03 | 0.32 | 0.16 |
| AL_2023 | F5 (151 DAP) | DVI | 0.40 | 0.16 | 0.19 | 0.31 |
| AL_2023 | F5 (151 DAP) | EVI2 | 0.38 | 0.04 | 0.16 | 0.32 |
| AL_2023 | F5 (151 DAP) | GNDVI | 0.40 | 0.02 | 0.22 | 0.32 |
| AL_2023 | F5 (151 DAP) | GOSAVI | 0.41 | 0.02 | 0.20 | 0.34 |
| AL_2023 | F5 (151 DAP) | GRVI | 0.18 | 0.60 | 0.07 | -0.01 |
| AL_2023 | F5 (151 DAP) | GSAVI | 0.42 | 0.03 | 0.18 | 0.34 |
| AL_2023 | F5 (151 DAP) | GWDRVI | 0.41 | 0.05 | 0.24 | 0.31 |
| AL_2023 | F5 (151 DAP) | MCARI | 0.37 | 0.10 | 0.09 | 0.27 |
| AL_2023 | F5 (151 DAP) | MCARI2 | 0.35 | 0.22 | 0.17 | 0.24 |
| AL_2023 | F5 (151 DAP) | MTCI | 0.19 | -0.01 | 0.29 | 0.17 |
| AL_2023 | F5 (151 DAP) | NDRE | 0.21 | 0.02 | 0.32 | 0.17 |
| AL_2023 | F5 (151 DAP) | NDVI | 0.33 | -0.01 | 0.18 | 0.28 |
| AL_2023 | F5 (151 DAP) | OSAVI | 0.35 | 0.00 | 0.16 | 0.31 |
| AL_2023 | F5 (151 DAP) | SAVI | 0.37 | 0.03 | 0.15 | 0.32 |
| AL_2023 | F5 (151 DAP) | SR | 0.35 | 0.07 | 0.21 | 0.25 |
| AL_2023 | F5 (151 DAP) | TCARI | 0.07 | -0.34 | 0.03 | 0.27 |
| AL_2023 | F5 (151 DAP) | TCARI_OSAVI | -0.25 | 0.05 | -0.16 | -0.22 |
| AL_2023 | F6 (156 DAP) | CIg | 0.53 | 0.34 | 0.21 | 0.35 |
| AL_2023 | F6 (156 DAP) | CIre | 0.19 | 0.01 | 0.29 | 0.15 |
| AL_2023 | F6 (156 DAP) | DVI | 0.50 | 0.01 | 0.29 | 0.45 |
| AL_2023 | F6 (156 DAP) | EVI2 | 0.50 | 0.00 | 0.27 | 0.45 |
| AL_2023 | F6 (156 DAP) | GNDVI | 0.50 | 0.41 | 0.19 | 0.32 |
| AL_2023 | F6 (156 DAP) | GOSAVI | 0.53 | 0.27 | 0.24 | 0.39 |
| AL_2023 | F6 (156 DAP) | GRVI | 0.25 | -0.18 | 0.03 | 0.23 |
| AL_2023 | F6 (156 DAP) | GSAVI | 0.53 | 0.19 | 0.27 | 0.42 |
| AL_2023 | F6 (156 DAP) | GWDRVI | 0.52 | 0.35 | 0.21 | 0.35 |
| AL_2023 | F6 (156 DAP) | MCARI | 0.51 | 0.08 | 0.17 | 0.41 |
| AL_2023 | F6 (156 DAP) | MCARI2 | 0.46 | -0.05 | 0.24 | 0.41 |
| AL_2023 | F6 (156 DAP) | MTCI | 0.25 | 0.38 | 0.24 | 0.12 |
| AL_2023 | F6 (156 DAP) | NDRE | 0.27 | 0.40 | 0.24 | 0.13 |
| AL_2023 | F6 (156 DAP) | NDVI | 0.45 | 0.01 | 0.20 | 0.41 |
| AL_2023 | F6 (156 DAP) | OSAVI | 0.49 | 0.01 | 0.25 | 0.44 |
| AL_2023 | F6 (156 DAP) | SAVI | 0.50 | 0.00 | 0.27 | 0.45 |
| AL_2023 | F6 (156 DAP) | SR | 0.48 | 0.04 | 0.21 | 0.40 |
| AL_2023 | F6 (156 DAP) | TCARI | 0.13 | -0.17 | 0.10 | 0.24 |
| AL_2023 | F6 (156 DAP) | TCARI_OSAVI | -0.34 | -0.49 | -0.11 | -0.14 |
| AL_2023 | F7 (161 DAP) | CIg | 0.57 | 0.26 | 0.20 | 0.40 |
| AL_2023 | F7 (161 DAP) | CIre | 0.32 | 0.43 | 0.20 | 0.14 |
| AL_2023 | F7 (161 DAP) | DVI | 0.40 | 0.21 | 0.18 | 0.30 |
| AL_2023 | F7 (161 DAP) | EVI2 | 0.42 | 0.19 | 0.21 | 0.32 |
| AL_2023 | F7 (161 DAP) | GNDVI | 0.55 | 0.21 | 0.21 | 0.42 |
| AL_2023 | F7 (161 DAP) | GOSAVI | 0.54 | 0.23 | 0.20 | 0.41 |
| AL_2023 | F7 (161 DAP) | GRVI | 0.17 | 0.55 | 0.10 | -0.02 |
| AL_2023 | F7 (161 DAP) | GSAVI | 0.53 | 0.24 | 0.19 | 0.39 |
| AL_2023 | F7 (161 DAP) | GWDRVI | 0.57 | 0.25 | 0.20 | 0.40 |
| AL_2023 | F7 (161 DAP) | MCARI | 0.43 | 0.08 | 0.16 | 0.34 |
| AL_2023 | F7 (161 DAP) | MCARI2 | 0.34 | 0.16 | 0.20 | 0.24 |
| AL_2023 | F7 (161 DAP) | MTCI | 0.29 | 0.41 | 0.20 | 0.12 |
| AL_2023 | F7 (161 DAP) | NDRE | 0.32 | 0.43 | 0.20 | 0.14 |
| AL_2023 | F7 (161 DAP) | NDVI | 0.44 | -0.02 | 0.10 | 0.40 |
| AL_2023 | F7 (161 DAP) | OSAVI | 0.45 | 0.14 | 0.24 | 0.36 |
| AL_2023 | F7 (161 DAP) | SAVI | 0.42 | 0.18 | 0.22 | 0.33 |
| AL_2023 | F7 (161 DAP) | SR | 0.48 | 0.03 | 0.18 | 0.39 |
| AL_2023 | F7 (161 DAP) | TCARI | -0.03 | 0.06 | -0.02 | 0.03 |
| AL_2023 | F7 (161 DAP) | TCARI_OSAVI | -0.47 | -0.07 | -0.24 | -0.41 |
| FL_2023 | F1 (85 DAP) | CIg | 0.24 | 0.35 | 0.43 | 0.09 |
| FL_2023 | F1 (85 DAP) | CIre | 0.16 | 0.12 | 0.24 | 0.02 |
| FL_2023 | F1 (85 DAP) | DVI | 0.22 | 0.36 | 0.40 | 0.08 |
| FL_2023 | F1 (85 DAP) | EVI2 | 0.22 | 0.36 | 0.40 | 0.08 |
| FL_2023 | F1 (85 DAP) | GNDVI | 0.25 | 0.35 | 0.42 | 0.10 |
| FL_2023 | F1 (85 DAP) | GOSAVI | 0.24 | 0.35 | 0.42 | 0.09 |
| FL_2023 | F1 (85 DAP) | GRVI | 0.12 | 0.32 | 0.30 | 0.00 |
| FL_2023 | F1 (85 DAP) | GSAVI | 0.24 | 0.35 | 0.42 | 0.09 |
| FL_2023 | F1 (85 DAP) | GWDRVI | 0.24 | 0.35 | 0.43 | 0.09 |
| FL_2023 | F1 (85 DAP) | MCARI | 0.20 | 0.30 | 0.35 | 0.09 |
| FL_2023 | F1 (85 DAP) | MCARI2 | 0.19 | 0.37 | 0.39 | 0.05 |
| FL_2023 | F1 (85 DAP) | MTCI | 0.08 | 0.22 | 0.24 | -0.08 |
| FL_2023 | F1 (85 DAP) | NDRE | 0.17 | 0.11 | 0.23 | 0.02 |
| FL_2023 | F1 (85 DAP) | NDVI | 0.21 | 0.37 | 0.41 | 0.07 |
| FL_2023 | F1 (85 DAP) | OSAVI | 0.22 | 0.36 | 0.40 | 0.08 |
| FL_2023 | F1 (85 DAP) | SAVI | 0.22 | 0.36 | 0.40 | 0.08 |
| FL_2023 | F1 (85 DAP) | SR | 0.21 | 0.38 | 0.41 | 0.06 |
| FL_2023 | F1 (85 DAP) | TCARI | -0.22 | -0.36 | -0.41 | -0.06 |
| FL_2023 | F1 (85 DAP) | TCARI_OSAVI | -0.23 | -0.38 | -0.43 | -0.07 |
| FL_2023 | F2 (104 DAP) | CIg | 0.35 | 0.01 | 0.29 | 0.37 |
| FL_2023 | F2 (104 DAP) | CIre | 0.30 | 0.28 | 0.41 | 0.27 |
| FL_2023 | F2 (104 DAP) | DVI | 0.32 | 0.09 | 0.32 | 0.33 |
| FL_2023 | F2 (104 DAP) | EVI2 | 0.33 | 0.09 | 0.32 | 0.33 |
| FL_2023 | F2 (104 DAP) | GNDVI | 0.33 | 0.03 | 0.28 | 0.36 |
| FL_2023 | F2 (104 DAP) | GOSAVI | 0.33 | 0.03 | 0.28 | 0.35 |
| FL_2023 | F2 (104 DAP) | GRVI | 0.31 | 0.00 | 0.26 | 0.28 |
| FL_2023 | F2 (104 DAP) | GSAVI | 0.32 | 0.04 | 0.29 | 0.34 |
| FL_2023 | F2 (104 DAP) | GWDRVI | 0.35 | 0.02 | 0.29 | 0.36 |
| FL_2023 | F2 (104 DAP) | MCARI | 0.37 | 0.05 | 0.32 | 0.35 |
| FL_2023 | F2 (104 DAP) | MCARI2 | 0.33 | 0.11 | 0.33 | 0.32 |
| FL_2023 | F2 (104 DAP) | MTCI | 0.21 | 0.29 | 0.36 | 0.18 |
| FL_2023 | F2 (104 DAP) | NDRE | 0.29 | 0.27 | 0.41 | 0.27 |
| FL_2023 | F2 (104 DAP) | NDVI | 0.34 | 0.07 | 0.31 | 0.34 |
| FL_2023 | F2 (104 DAP) | OSAVI | 0.33 | 0.08 | 0.32 | 0.33 |
| FL_2023 | F2 (104 DAP) | SAVI | 0.33 | 0.09 | 0.32 | 0.33 |
| FL_2023 | F2 (104 DAP) | SR | 0.38 | 0.03 | 0.32 | 0.36 |
| FL_2023 | F2 (104 DAP) | TCARI | -0.39 | 0.02 | -0.29 | -0.39 |
| FL_2023 | F2 (104 DAP) | TCARI_OSAVI | -0.37 | -0.01 | -0.30 | -0.38 |
| FL_2023 | F3 (119 DAP) | CIg | 0.43 | 0.07 | 0.40 | 0.42 |
| FL_2023 | F3 (119 DAP) | CIre | 0.30 | 0.10 | 0.31 | 0.30 |
| FL_2023 | F3 (119 DAP) | DVI | 0.31 | 0.06 | 0.28 | 0.35 |
| FL_2023 | F3 (119 DAP) | EVI2 | 0.31 | 0.06 | 0.28 | 0.35 |
| FL_2023 | F3 (119 DAP) | GNDVI | 0.36 | 0.03 | 0.30 | 0.40 |
| FL_2023 | F3 (119 DAP) | GOSAVI | 0.35 | 0.04 | 0.30 | 0.40 |
| FL_2023 | F3 (119 DAP) | GRVI | 0.26 | 0.08 | 0.27 | 0.27 |
| FL_2023 | F3 (119 DAP) | GSAVI | 0.35 | 0.04 | 0.30 | 0.40 |
| FL_2023 | F3 (119 DAP) | GWDRVI | 0.34 | 0.05 | 0.30 | 0.36 |
| FL_2023 | F3 (119 DAP) | MCARI | 0.35 | 0.01 | 0.28 | 0.37 |
| FL_2023 | F3 (119 DAP) | MCARI2 | 0.30 | 0.07 | 0.28 | 0.32 |
| FL_2023 | F3 (119 DAP) | MTCI | 0.31 | 0.11 | 0.32 | 0.31 |
| FL_2023 | F3 (119 DAP) | NDRE | 0.31 | 0.10 | 0.31 | 0.32 |
| FL_2023 | F3 (119 DAP) | NDVI | 0.31 | 0.06 | 0.28 | 0.35 |
| FL_2023 | F3 (119 DAP) | OSAVI | 0.31 | 0.06 | 0.28 | 0.35 |
| FL_2023 | F3 (119 DAP) | SAVI | 0.31 | 0.06 | 0.28 | 0.35 |
| FL_2023 | F3 (119 DAP) | SR | 0.31 | 0.08 | 0.30 | 0.30 |
| FL_2023 | F3 (119 DAP) | TCARI | -0.43 | -0.04 | -0.37 | -0.42 |
| FL_2023 | F3 (119 DAP) | TCARI_OSAVI | -0.34 | -0.05 | -0.30 | -0.34 |
| FL_2023 | F4 (136 DAP) | CIg | 0.31 | 0.03 | 0.26 | 0.33 |
| FL_2023 | F4 (136 DAP) | CIre | 0.23 | 0.10 | 0.24 | 0.26 |
| FL_2023 | F4 (136 DAP) | DVI | 0.25 | 0.09 | 0.26 | 0.27 |
| FL_2023 | F4 (136 DAP) | EVI2 | 0.26 | 0.08 | 0.26 | 0.27 |
| FL_2023 | F4 (136 DAP) | GNDVI | 0.29 | 0.06 | 0.26 | 0.32 |
| FL_2023 | F4 (136 DAP) | GOSAVI | 0.28 | 0.06 | 0.26 | 0.32 |
| FL_2023 | F4 (136 DAP) | GRVI | 0.27 | 0.09 | 0.26 | 0.26 |
| FL_2023 | F4 (136 DAP) | GSAVI | 0.28 | 0.07 | 0.26 | 0.32 |
| FL_2023 | F4 (136 DAP) | GWDRVI | 0.30 | 0.04 | 0.26 | 0.32 |
| FL_2023 | F4 (136 DAP) | MCARI | 0.30 | 0.04 | 0.27 | 0.28 |
| FL_2023 | F4 (136 DAP) | MCARI2 | 0.25 | 0.08 | 0.26 | 0.25 |
| FL_2023 | F4 (136 DAP) | MTCI | 0.14 | 0.13 | 0.19 | 0.22 |
| FL_2023 | F4 (136 DAP) | NDRE | 0.22 | 0.10 | 0.24 | 0.26 |
| FL_2023 | F4 (136 DAP) | NDVI | 0.26 | 0.07 | 0.25 | 0.27 |
| FL_2023 | F4 (136 DAP) | OSAVI | 0.26 | 0.08 | 0.25 | 0.27 |
| FL_2023 | F4 (136 DAP) | SAVI | 0.26 | 0.08 | 0.26 | 0.27 |
| FL_2023 | F4 (136 DAP) | SR | 0.29 | 0.04 | 0.26 | 0.28 |
| FL_2023 | F4 (136 DAP) | TCARI | -0.32 | 0.00 | -0.26 | -0.32 |
| FL_2023 | F4 (136 DAP) | TCARI_OSAVI | -0.29 | -0.04 | -0.26 | -0.30 |
| AL_2024 | F1 (80 DAP) | CIg | 0.22 | 0.10 | 0.22 | -0.08 |
| AL_2024 | F1 (80 DAP) | CIre | 0.25 | -0.15 | 0.04 | -0.14 |
| AL_2024 | F1 (80 DAP) | DVI | 0.14 | 0.25 | 0.30 | 0.12 |
| AL_2024 | F1 (80 DAP) | EVI2 | 0.16 | 0.25 | 0.31 | 0.10 |
| AL_2024 | F1 (80 DAP) | GNDVI | 0.22 | 0.11 | 0.23 | -0.10 |
| AL_2024 | F1 (80 DAP) | GOSAVI | 0.21 | 0.12 | 0.23 | -0.08 |
| AL_2024 | F1 (80 DAP) | GRVI | 0.09 | 0.20 | 0.23 | 0.20 |
| AL_2024 | F1 (80 DAP) | GSAVI | 0.20 | 0.14 | 0.24 | -0.07 |
| AL_2024 | F1 (80 DAP) | GWDRVI | 0.22 | 0.11 | 0.22 | -0.09 |
| AL_2024 | F1 (80 DAP) | MCARI | 0.07 | 0.25 | 0.25 | 0.19 |
| AL_2024 | F1 (80 DAP) | MCARI2 | 0.12 | 0.23 | 0.26 | 0.18 |
| AL_2024 | F1 (80 DAP) | MTCI | 0.28 | -0.11 | 0.10 | -0.10 |
| AL_2024 | F1 (80 DAP) | NDRE | 0.25 | -0.15 | 0.04 | -0.15 |
| AL_2024 | F1 (80 DAP) | NDVI | 0.19 | 0.24 | 0.33 | 0.06 |
| AL_2024 | F1 (80 DAP) | OSAVI | 0.18 | 0.24 | 0.32 | 0.08 |
| AL_2024 | F1 (80 DAP) | SAVI | 0.17 | 0.24 | 0.31 | 0.10 |
| AL_2024 | F1 (80 DAP) | SR | 0.16 | 0.23 | 0.30 | 0.07 |
| AL_2024 | F1 (80 DAP) | TCARI | 0.08 | 0.08 | 0.12 | 0.29 |
| AL_2024 | F1 (80 DAP) | TCARI_OSAVI | -0.23 | -0.04 | -0.17 | 0.16 |
| AL_2024 | F2 (118 DAP) | CIg | 0.13 | 0.23 | 0.26 | 0.13 |
| AL_2024 | F2 (118 DAP) | CIre | 0.36 | 0.04 | 0.30 | 0.08 |
| AL_2024 | F2 (118 DAP) | DVI | 0.09 | 0.27 | 0.28 | 0.19 |
| AL_2024 | F2 (118 DAP) | EVI2 | 0.10 | 0.27 | 0.29 | 0.18 |
| AL_2024 | F2 (118 DAP) | GNDVI | 0.18 | 0.21 | 0.29 | 0.14 |
| AL_2024 | F2 (118 DAP) | GOSAVI | 0.17 | 0.22 | 0.29 | 0.15 |
| AL_2024 | F2 (118 DAP) | GRVI | 0.09 | 0.27 | 0.30 | 0.16 |
| AL_2024 | F2 (118 DAP) | GSAVI | 0.17 | 0.23 | 0.29 | 0.16 |
| AL_2024 | F2 (118 DAP) | GWDRVI | 0.14 | 0.22 | 0.27 | 0.13 |
| AL_2024 | F2 (118 DAP) | MCARI | 0.07 | 0.26 | 0.26 | 0.21 |
| AL_2024 | F2 (118 DAP) | MCARI2 | 0.07 | 0.28 | 0.28 | 0.18 |
| AL_2024 | F2 (118 DAP) | MTCI | 0.35 | 0.05 | 0.31 | 0.07 |
| AL_2024 | F2 (118 DAP) | NDRE | 0.36 | 0.04 | 0.30 | 0.07 |
| AL_2024 | F2 (118 DAP) | NDVI | 0.15 | 0.25 | 0.31 | 0.15 |
| AL_2024 | F2 (118 DAP) | OSAVI | 0.12 | 0.26 | 0.30 | 0.17 |
| AL_2024 | F2 (118 DAP) | SAVI | 0.11 | 0.27 | 0.29 | 0.18 |
| AL_2024 | F2 (118 DAP) | SR | 0.08 | 0.27 | 0.27 | 0.15 |
| AL_2024 | F2 (118 DAP) | TCARI | -0.12 | 0.21 | 0.11 | 0.16 |
| AL_2024 | F2 (118 DAP) | TCARI_OSAVI | -0.21 | -0.18 | -0.28 | -0.08 |
| AL_2024 | F3 (124 DAP) | CIg | 0.60 | 0.01 | 0.45 | 0.22 |
| AL_2024 | F3 (124 DAP) | CIre | 0.48 | -0.03 | 0.33 | 0.17 |
| AL_2024 | F3 (124 DAP) | DVI | 0.26 | 0.19 | 0.35 | 0.22 |
| AL_2024 | F3 (124 DAP) | EVI2 | 0.30 | 0.19 | 0.37 | 0.23 |
| AL_2024 | F3 (124 DAP) | GNDVI | 0.60 | 0.03 | 0.46 | 0.22 |
| AL_2024 | F3 (124 DAP) | GOSAVI | 0.57 | 0.05 | 0.47 | 0.22 |
| AL_2024 | F3 (124 DAP) | GRVI | 0.26 | 0.23 | 0.39 | 0.20 |
| AL_2024 | F3 (124 DAP) | GSAVI | 0.55 | 0.07 | 0.46 | 0.22 |
| AL_2024 | F3 (124 DAP) | GWDRVI | 0.60 | 0.02 | 0.46 | 0.22 |
| AL_2024 | F3 (124 DAP) | MCARI | 0.23 | 0.21 | 0.34 | 0.24 |
| AL_2024 | F3 (124 DAP) | MCARI2 | 0.22 | 0.23 | 0.35 | 0.22 |
| AL_2024 | F3 (124 DAP) | MTCI | 0.51 | 0.02 | 0.44 | 0.10 |
| AL_2024 | F3 (124 DAP) | NDRE | 0.50 | 0.01 | 0.43 | 0.11 |
| AL_2024 | F3 (124 DAP) | NDVI | 0.38 | 0.16 | 0.41 | 0.22 |
| AL_2024 | F3 (124 DAP) | OSAVI | 0.34 | 0.18 | 0.39 | 0.23 |
| AL_2024 | F3 (124 DAP) | SAVI | 0.31 | 0.19 | 0.38 | 0.23 |
| AL_2024 | F3 (124 DAP) | SR | 0.37 | 0.16 | 0.40 | 0.23 |
| AL_2024 | F3 (124 DAP) | TCARI | -0.24 | 0.10 | -0.09 | 0.06 |
| AL_2024 | F3 (124 DAP) | TCARI_OSAVI | -0.49 | -0.06 | -0.39 | -0.17 |
| AL_2024 | F4 (126 DAP) | CIg | 0.62 | 0.01 | 0.47 | 0.24 |
| AL_2024 | F4 (126 DAP) | CIre | 0.52 | -0.04 | 0.35 | 0.18 |
| AL_2024 | F4 (126 DAP) | DVI | 0.19 | 0.20 | 0.30 | 0.23 |
| AL_2024 | F4 (126 DAP) | EVI2 | 0.25 | 0.20 | 0.34 | 0.25 |
| AL_2024 | F4 (126 DAP) | GNDVI | 0.62 | 0.01 | 0.47 | 0.24 |
| AL_2024 | F4 (126 DAP) | GOSAVI | 0.59 | 0.04 | 0.47 | 0.24 |
| AL_2024 | F4 (126 DAP) | GRVI | 0.26 | 0.21 | 0.38 | 0.26 |
| AL_2024 | F4 (126 DAP) | GSAVI | 0.56 | 0.06 | 0.47 | 0.24 |
| AL_2024 | F4 (126 DAP) | GWDRVI | 0.62 | 0.01 | 0.47 | 0.24 |
| AL_2024 | F4 (126 DAP) | MCARI | 0.22 | 0.19 | 0.32 | 0.28 |
| AL_2024 | F4 (126 DAP) | MCARI2 | 0.17 | 0.23 | 0.32 | 0.24 |
| AL_2024 | F4 (126 DAP) | MTCI | 0.52 | -0.03 | 0.35 | 0.17 |
| AL_2024 | F4 (126 DAP) | NDRE | 0.53 | -0.03 | 0.36 | 0.18 |
| AL_2024 | F4 (126 DAP) | NDVI | 0.35 | 0.17 | 0.39 | 0.25 |
| AL_2024 | F4 (126 DAP) | OSAVI | 0.30 | 0.18 | 0.37 | 0.25 |
| AL_2024 | F4 (126 DAP) | SAVI | 0.26 | 0.20 | 0.34 | 0.25 |
| AL_2024 | F4 (126 DAP) | SR | 0.35 | 0.17 | 0.38 | 0.27 |
| AL_2024 | F4 (126 DAP) | TCARI | -0.26 | 0.08 | -0.11 | 0.03 |
| AL_2024 | F4 (126 DAP) | TCARI_OSAVI | -0.50 | -0.06 | -0.39 | -0.20 |
| AL_2024 | F5 (140 DAP) | CIg | 0.44 | 0.07 | 0.41 | 0.07 |
| AL_2024 | F5 (140 DAP) | CIre | 0.12 | 0.22 | 0.31 | -0.07 |
| AL_2024 | F5 (140 DAP) | DVI | 0.17 | -0.10 | 0.02 | 0.06 |
| AL_2024 | F5 (140 DAP) | EVI2 | 0.24 | -0.00 | 0.17 | 0.07 |
| AL_2024 | F5 (140 DAP) | GNDVI | 0.43 | 0.07 | 0.41 | 0.07 |
| AL_2024 | F5 (140 DAP) | GOSAVI | 0.40 | 0.06 | 0.38 | 0.06 |
| AL_2024 | F5 (140 DAP) | GRVI | 0.30 | 0.04 | 0.28 | 0.24 |
| AL_2024 | F5 (140 DAP) | GSAVI | 0.37 | 0.04 | 0.33 | 0.05 |
| AL_2024 | F5 (140 DAP) | GWDRVI | 0.43 | 0.07 | 0.41 | 0.07 |
| AL_2024 | F5 (140 DAP) | MCARI | 0.32 | -0.10 | 0.15 | 0.18 |
| AL_2024 | F5 (140 DAP) | MCARI2 | 0.15 | -0.03 | 0.08 | 0.08 |
| AL_2024 | F5 (140 DAP) | MTCI | 0.13 | 0.21 | 0.32 | -0.07 |
| AL_2024 | F5 (140 DAP) | NDRE | 0.12 | 0.21 | 0.31 | -0.07 |
| AL_2024 | F5 (140 DAP) | NDVI | 0.42 | 0.06 | 0.43 | 0.15 |
| AL_2024 | F5 (140 DAP) | OSAVI | 0.33 | 0.03 | 0.30 | 0.10 |
| AL_2024 | F5 (140 DAP) | SAVI | 0.24 | 0.00 | 0.18 | 0.07 |
| AL_2024 | F5 (140 DAP) | SR | 0.43 | 0.05 | 0.42 | 0.15 |
| AL_2024 | F5 (140 DAP) | TCARI | -0.19 | -0.16 | -0.28 | 0.03 |
| AL_2024 | F5 (140 DAP) | TCARI_OSAVI | -0.39 | -0.13 | -0.38 | -0.08 |
| AL_2024 | F6 (148 DAP) | CIg | 0.41 | 0.07 | 0.41 | 0.17 |
| AL_2024 | F6 (148 DAP) | CIre | 0.15 | 0.14 | 0.21 | -0.02 |
| AL_2024 | F6 (148 DAP) | DVI | 0.09 | 0.28 | 0.30 | 0.17 |
| AL_2024 | F6 (148 DAP) | EVI2 | 0.15 | 0.25 | 0.33 | 0.17 |
| AL_2024 | F6 (148 DAP) | GNDVI | 0.40 | 0.07 | 0.42 | 0.17 |
| AL_2024 | F6 (148 DAP) | GOSAVI | 0.36 | 0.11 | 0.42 | 0.16 |
| AL_2024 | F6 (148 DAP) | GRVI | 0.05 | 0.25 | 0.26 | 0.10 |
| AL_2024 | F6 (148 DAP) | GSAVI | 0.32 | 0.15 | 0.42 | 0.15 |
| AL_2024 | F6 (148 DAP) | GWDRVI | 0.41 | 0.07 | 0.41 | 0.17 |
| AL_2024 | F6 (148 DAP) | MCARI | 0.16 | 0.20 | 0.29 | 0.24 |
| AL_2024 | F6 (148 DAP) | MCARI2 | 0.04 | 0.30 | 0.28 | 0.17 |
| AL_2024 | F6 (148 DAP) | MTCI | 0.16 | 0.14 | 0.22 | -0.01 |
| AL_2024 | F6 (148 DAP) | NDRE | 0.16 | 0.14 | 0.21 | -0.02 |
| AL_2024 | F6 (148 DAP) | NDVI | 0.29 | 0.23 | 0.43 | 0.12 |
| AL_2024 | F6 (148 DAP) | OSAVI | 0.23 | 0.20 | 0.34 | 0.18 |
| AL_2024 | F6 (148 DAP) | SAVI | 0.16 | 0.24 | 0.33 | 0.17 |
| AL_2024 | F6 (148 DAP) | SR | 0.32 | 0.13 | 0.35 | 0.18 |
| AL_2024 | F6 (148 DAP) | TCARI | -0.46 | 0.33 | -0.05 | -0.08 |
| AL_2024 | F6 (148 DAP) | TCARI_OSAVI | -0.51 | 0.09 | -0.30 | -0.18 |
| FL_2024 | F1 (79 DAP) | CIg | 0.34 | 0.10 | 0.27 | 0.27 |
| FL_2024 | F1 (79 DAP) | CIre | 0.30 | 0.05 | 0.22 | 0.24 |
| FL_2024 | F1 (79 DAP) | DVI | 0.31 | 0.20 | 0.34 | 0.19 |
| FL_2024 | F1 (79 DAP) | EVI2 | 0.31 | 0.20 | 0.34 | 0.19 |
| FL_2024 | F1 (79 DAP) | GNDVI | 0.33 | 0.10 | 0.26 | 0.26 |
| FL_2024 | F1 (79 DAP) | GOSAVI | 0.33 | 0.11 | 0.27 | 0.25 |
| FL_2024 | F1 (79 DAP) | GRVI | 0.21 | 0.30 | 0.38 | 0.07 |
| FL_2024 | F1 (79 DAP) | GSAVI | 0.33 | 0.11 | 0.27 | 0.24 |
| FL_2024 | F1 (79 DAP) | GWDRVI | 0.34 | 0.10 | 0.27 | 0.27 |
| FL_2024 | F1 (79 DAP) | MCARI | 0.29 | 0.24 | 0.36 | 0.17 |
| FL_2024 | F1 (79 DAP) | MCARI2 | 0.29 | 0.24 | 0.37 | 0.15 |
| FL_2024 | F1 (79 DAP) | MTCI | 0.23 | -0.03 | 0.12 | 0.21 |
| FL_2024 | F1 (79 DAP) | NDRE | 0.30 | 0.05 | 0.21 | 0.23 |
| FL_2024 | F1 (79 DAP) | NDVI | 0.31 | 0.21 | 0.36 | 0.19 |
| FL_2024 | F1 (79 DAP) | OSAVI | 0.31 | 0.21 | 0.35 | 0.19 |
| FL_2024 | F1 (79 DAP) | SAVI | 0.31 | 0.20 | 0.34 | 0.19 |
| FL_2024 | F1 (79 DAP) | SR | 0.34 | 0.21 | 0.36 | 0.23 |
| FL_2024 | F1 (79 DAP) | TCARI | -0.35 | -0.18 | -0.34 | -0.25 |
| FL_2024 | F1 (79 DAP) | TCARI_OSAVI | -0.34 | -0.19 | -0.34 | -0.23 |
| FL_2024 | F2 (103 DAP) | CIg | 0.29 | 0.12 | 0.26 | 0.24 |
| FL_2024 | F2 (103 DAP) | CIre | 0.20 | 0.22 | 0.31 | 0.09 |
| FL_2024 | F2 (103 DAP) | DVI | 0.30 | 0.18 | 0.32 | 0.20 |
| FL_2024 | F2 (103 DAP) | EVI2 | 0.30 | 0.17 | 0.31 | 0.21 |
| FL_2024 | F2 (103 DAP) | GNDVI | 0.27 | 0.16 | 0.28 | 0.20 |
| FL_2024 | F2 (103 DAP) | GOSAVI | 0.27 | 0.17 | 0.29 | 0.19 |
| FL_2024 | F2 (103 DAP) | GRVI | 0.31 | 0.05 | 0.20 | 0.26 |
| FL_2024 | F2 (103 DAP) | GSAVI | 0.27 | 0.17 | 0.29 | 0.18 |
| FL_2024 | F2 (103 DAP) | GWDRVI | 0.29 | 0.13 | 0.27 | 0.23 |
| FL_2024 | F2 (103 DAP) | MCARI | 0.36 | 0.02 | 0.20 | 0.33 |
| FL_2024 | F2 (103 DAP) | MCARI2 | 0.33 | 0.12 | 0.28 | 0.25 |
| FL_2024 | F2 (103 DAP) | MTCI | 0.09 | 0.23 | 0.26 | -0.03 |
| FL_2024 | F2 (103 DAP) | NDRE | 0.19 | 0.23 | 0.31 | 0.08 |
| FL_2024 | F2 (103 DAP) | NDVI | 0.31 | 0.15 | 0.29 | 0.23 |
| FL_2024 | F2 (103 DAP) | OSAVI | 0.30 | 0.17 | 0.31 | 0.21 |
| FL_2024 | F2 (103 DAP) | SAVI | 0.30 | 0.17 | 0.31 | 0.21 |
| FL_2024 | F2 (103 DAP) | SR | 0.35 | 0.09 | 0.27 | 0.30 |
| FL_2024 | F2 (103 DAP) | TCARI | -0.29 | -0.07 | -0.21 | -0.26 |
| FL_2024 | F2 (103 DAP) | TCARI_OSAVI | -0.29 | -0.12 | -0.26 | -0.23 |
| FL_2024 | F3 (117 DAP) | CIg | 0.26 | 0.38 | 0.52 | 0.09 |
| FL_2024 | F3 (117 DAP) | CIre | 0.13 | 0.50 | 0.57 | -0.08 |
| FL_2024 | F3 (117 DAP) | DVI | 0.28 | 0.40 | 0.56 | 0.10 |
| FL_2024 | F3 (117 DAP) | EVI2 | 0.28 | 0.39 | 0.55 | 0.10 |
| FL_2024 | F3 (117 DAP) | GNDVI | 0.24 | 0.41 | 0.55 | 0.06 |
| FL_2024 | F3 (117 DAP) | GOSAVI | 0.24 | 0.42 | 0.55 | 0.06 |
| FL_2024 | F3 (117 DAP) | GRVI | 0.43 | 0.07 | 0.34 | 0.34 |
| FL_2024 | F3 (117 DAP) | GSAVI | 0.24 | 0.42 | 0.55 | 0.05 |
| FL_2024 | F3 (117 DAP) | GWDRVI | 0.26 | 0.39 | 0.53 | 0.08 |
| FL_2024 | F3 (117 DAP) | MCARI | 0.34 | -0.01 | 0.20 | 0.32 |
| FL_2024 | F3 (117 DAP) | MCARI2 | 0.30 | 0.17 | 0.37 | 0.20 |
| FL_2024 | F3 (117 DAP) | MTCI | 0.06 | 0.50 | 0.54 | -0.16 |
| FL_2024 | F3 (117 DAP) | NDRE | 0.13 | 0.50 | 0.57 | -0.09 |
| FL_2024 | F3 (117 DAP) | NDVI | 0.30 | 0.37 | 0.54 | 0.13 |
| FL_2024 | F3 (117 DAP) | OSAVI | 0.29 | 0.39 | 0.56 | 0.11 |
| FL_2024 | F3 (117 DAP) | SAVI | 0.28 | 0.40 | 0.56 | 0.10 |
| FL_2024 | F3 (117 DAP) | SR | 0.34 | 0.26 | 0.44 | 0.22 |
| FL_2024 | F3 (117 DAP) | TCARI | -0.31 | -0.31 | -0.47 | -0.17 |
| FL_2024 | F3 (117 DAP) | TCARI_OSAVI | -0.30 | -0.34 | -0.51 | -0.14 |
| FL_2024 | F4 (142 DAP) | CIg | 0.17 | 0.08 | 0.18 | 0.19 |
| FL_2024 | F4 (142 DAP) | CIre | 0.04 | 0.37 | 0.39 | -0.07 |
| FL_2024 | F4 (142 DAP) | DVI | 0.16 | 0.09 | 0.19 | 0.17 |
| FL_2024 | F4 (142 DAP) | EVI2 | 0.17 | 0.08 | 0.18 | 0.17 |
| FL_2024 | F4 (142 DAP) | GNDVI | 0.17 | 0.10 | 0.20 | 0.18 |
| FL_2024 | F4 (142 DAP) | GOSAVI | 0.17 | 0.11 | 0.21 | 0.18 |
| FL_2024 | F4 (142 DAP) | GRVI | 0.13 | -0.04 | 0.03 | 0.18 |
| FL_2024 | F4 (142 DAP) | GSAVI | 0.17 | 0.11 | 0.21 | 0.17 |
| FL_2024 | F4 (142 DAP) | GWDRVI | 0.17 | 0.08 | 0.18 | 0.18 |
| FL_2024 | F4 (142 DAP) | MCARI | 0.25 | -0.10 | 0.04 | 0.31 |
| FL_2024 | F4 (142 DAP) | MCARI2 | 0.22 | 0.12 | 0.23 | 0.20 |
| FL_2024 | F4 (142 DAP) | MTCI | 0.02 | 0.46 | 0.46 | -0.14 |
| FL_2024 | F4 (142 DAP) | NDRE | 0.04 | 0.37 | 0.40 | -0.08 |
| FL_2024 | F4 (142 DAP) | NDVI | 0.18 | 0.04 | 0.14 | 0.20 |
| FL_2024 | F4 (142 DAP) | OSAVI | 0.17 | 0.07 | 0.17 | 0.18 |
| FL_2024 | F4 (142 DAP) | SAVI | 0.17 | 0.08 | 0.18 | 0.17 |
| FL_2024 | F4 (142 DAP) | SR | 0.15 | 0.01 | 0.10 | 0.20 |
| FL_2024 | F4 (142 DAP) | TCARI | -0.12 | -0.01 | -0.09 | -0.18 |
| FL_2024 | F4 (142 DAP) | TCARI_OSAVI | -0.15 | -0.06 | -0.15 | -0.19 |

Pearson correlations between entry BLUEs; these are phenotypic, not genetic, correlations.

**Table S6.** Summary statistics of plot-level biomass traits in the four trials.

| **Trait** | **Trial** | **Plots** | **Mean** | **SD** | **Min** | **Max** | **CV (%)** | **Reliability, clover family** | **Reliability, oat line** | **Significance, clover family** | **Significance, oat line** | **Significance, combination** |
| --- | --- | --- | --- | --- | --- | --- | --- | --- | --- | --- | --- | --- |
| Clover biomass | AL_2023 | 562 | 65.70 | 46.60 | 1.50 | 298.60 | 71.0 | 0.52 | – | *** | ns | ns |
| Clover biomass | FL_2023 | 497 | 58.40 | 60.00 | 2.00 | 580.00 | 102.8 | 0.17 | – | * | ns | *** |
| Clover biomass | AL_2024 | 586 | 157.40 | 141.30 | 17.90 | 688.60 | 89.8 | – | 0.33 | ns | ns | * |
| Clover biomass | FL_2024 | 558 | 351.40 | 319.80 | 1.70 | 2,052.10 | 91.0 | 0.12 | 0.45 | ns | ** | ns |
| Oat biomass | AL_2023 | 570 | 211.00 | 155.90 | 4.70 | 867.80 | 73.9 | – | 0.49 | ns | ** | ns |
| Oat biomass | FL_2023 | 585 | 70.80 | 50.90 | 2.00 | 404.00 | 71.9 | 0.13 | 0.72 | ns | *** | ns |
| Oat biomass | AL_2024 | 587 | 391.20 | 152.70 | 69.90 | 829.50 | 39.0 | – | 0.18 | ns | ns | ns |
| Oat biomass | FL_2024 | 586 | 1,517.10 | 531.40 | 5.60 | 4,460.80 | 35.0 | – | 0.71 | ns | *** | ns |
| Total biomass | AL_2023 | 561 | 277.40 | 159.20 | 44.40 | 940.40 | 57.4 | 0.13 | 0.58 | ns | *** | ns |
| Total biomass | FL_2023 | 597 | 118.00 | 78.30 | 2.00 | 642.00 | 66.3 | 0.18 | 0.46 | * | ** | * |
| Total biomass | AL_2024 | 600 | 536.40 | 163.20 | 0.00 | 1,073.50 | 30.4 | 0.11 | – | ns | ns | * |
| Total biomass | FL_2024 | 593 | 1,829.80 | 595.30 | 8.20 | 5,045.10 | 32.5 | – | 0.60 | ns | *** | ns |
| Clover proportion | AL_2023 | 560 | 0.29 | 0.19 | 0.01 | 0.90 | 66.4 | 0.55 | 0.63 | *** | *** | ns |
| Clover proportion | FL_2023 | 484 | 0.41 | 0.23 | 0.02 | 0.98 | 56.8 | 0.25 | 0.53 | ** | *** | ns |
| Clover proportion | AL_2024 | 585 | 0.28 | 0.22 | 0.03 | 0.87 | 78.0 | 0.12 | 0.16 | ns | ns | ** |
| Clover proportion | FL_2024 | 551 | 0.19 | 0.15 | 0.00 | 0.83 | 82.5 | 0.19 | 0.54 | * | *** | ns |

Biomass in g plot⁻¹; harvested plot length differed among trials (Section 2.3). Reliability, Cullis reliability (Equation 3) of clover-family and oat-line effects from the BLUP model. Significance by likelihood-ratio test: clover family and oat line from the BLUP model, combination (SMA) from the GBLUP model; ns, not significant; * p < 0.05; ** p < 0.01; *** p < 0.001. – variance at the boundary (below 0.1% of total variance); NE, not estimable (negative reliability).

AL, Auburn; FL, Citra; CV, coefficient of variation.

**Table S7.** Variance components within trials from GBLUP.

| **Trial** | **Trait** | **Clover GMA** | **Oat GMA** | **SMA** | **Residual** |
| --- | --- | --- | --- | --- | --- |
| AL_2023 | Clover biomass | 30.7 (<0.001); r2 = 0.55 | – (0.500) | – (0.500) | 69.3 |
| FL_2023 | Clover biomass | 8.2 (0.002); r2 = 0.24 | – (0.498) | 17.4 (0.016); r2 = 0.23 | 74.4 |
| AL_2024 | Clover biomass | 1.2 (0.328); r2 = 0.03 | 1.6 (0.101); r2 = 0.31 | 22.2 (0.029); r2 = 0.24 | 75.1 |
| FL_2024 | Clover biomass | 3.6 (0.226); r2 = 0.11 | 4.0 (0.004); r2 = 0.50 | – (0.495) | 92.5 |
| AL_2023 | Oat biomass | – (0.497) | 4.5 (0.007); r2 = 0.53 | – (0.500) | 95.5 |
| FL_2023 | Oat biomass | 1.2 (0.383); r2 = 0.08 | 12.0 (<0.001); r2 = 0.76 | 3.6 (0.376); r2 = 0.09 | 83.1 |
| AL_2024 | Oat biomass | – (0.500) | 0.7 (0.260); r2 = 0.16 | 14.9 (0.119); r2 = 0.16 | 84.3 |
| FL_2024 | Oat biomass | – (0.498) | 10.2 (<0.001); r2 = 0.73 | – (0.500) | 89.8 |
| AL_2023 | Total biomass | 5.3 (0.063); r2 = 0.18 | 6.1 (<0.001); r2 = 0.60 | 0.6 (0.483); r2 = 0.05 | 88.0 |
| FL_2023 | Total biomass | 5.8 (0.014); r2 = 0.21 | 3.8 (0.019); r2 = 0.50 | 6.9 (0.195); r2 = 0.13 | 83.6 |
| AL_2024 | Total biomass | 2.4 (0.237); r2 = 0.08 | – (0.500) | 24.1 (0.034); r2 = 0.26 | 73.5 |
| FL_2024 | Total biomass | – (0.500) | 5.7 (<0.001); r2 = 0.60 | – (0.500) | 94.3 |
| AL_2023 | Clover proportion | 32.7 (<0.001); r2 = 0.59 | 7.0 (<0.001); r2 = 0.68 | 0.7 (0.466); r2 = 0.05 | 59.6 |
| FL_2023 | Clover proportion | 10.4 (0.002); r2 = 0.29 | 6.2 (<0.001); r2 = 0.58 | – (0.500) | 83.3 |
| AL_2024 | Clover proportion | 2.2 (0.249); r2 = 0.07 | 1.1 (0.179); r2 = 0.22 | 33.6 (0.002); r2 = 0.34 | 63.1 |
| FL_2024 | Clover proportion | 7.7 (0.042); r2 = 0.21 | 4.9 (<0.001); r2 = 0.55 | – (0.500) | 87.4 |

Cells give the percentage of total variance (likelihood-ratio test p value); r2, Cullis reliability (Equation 3). – variance at the boundary (below 0.1% of total variance); reliability not defined. NE, not estimable (negative reliability).

AL, Auburn, Alabama; FL, Citra, Florida; GMA, general mixing ability; SMA, specific mixing ability; BLUP, identity matrices; GBLUP and G-RKHS, genomic linear and Gaussian kernels; PBLUP and P-RKHS, phenomic linear and Gaussian kernels; G+PBLUP and G+P-RKHS, combined genomic and phenomic kernels.

**Table S8.** Variance components across AL and FL for the 2023 (MET_2023) and 2024 (MET_2024) cohorts.

| **Set** | **term** | **Clover biomass** | **Oat biomass** | **Total biomass** | **Clover proportion** |
| --- | --- | --- | --- | --- | --- |
| MET_2023 | Clover | 10.1 (<0.001 ***) r2=0.38 | – (0.500 ns) | 0.6 (0.285 ns) r2=NE | 12.8 (<0.001 ***) r2=0.57 |
| MET_2023 | Oat | – (0.500 ns) | 3.2 (0.026 *) r2=0.80 | 1.7 (0.056 ns) r2=0.61 | 3.5 (0.015 *) r2=0.73 |
| MET_2023 | SMA | – (0.500 ns) | – (0.500 ns) | – (0.500 ns) | – (0.500 ns) |
| MET_2023 | Clover x Loc | 10.6 (<0.001 ***) | 1.0 (0.107 ns) | 3.2 (0.003 **) | 5.7 (<0.001 ***) |
| MET_2023 | Oat x Loc | 1.0 (0.099 ns) | 3.9 (<0.001 ***) | 1.9 (0.002 **) | 2.2 (0.016 *) |
| MET_2023 | SMA x Loc | 18.8 (<0.001 ***) | 19.6 (<0.001 ***) | 22.7 (<0.001 ***) | 14.3 (<0.001 ***) |
| MET_2023 | Residual variance | AL_2023 1280; FL_2023 2060 | AL_2023 11800; FL_2023 909 | AL_2023 16300; FL_2023 1150 | AL_2023 0.0162; FL_2023 0.0367 |
| MET_2024 | Clover | – (0.493 ns) | – (0.500 ns) | – (0.440 ns) | 1.2 (0.128 ns) r2=0.13 |
| MET_2024 | Oat | 0.1 (0.324 ns) r2=0.21 | 0.3 (0.381 ns) r2=NE | – (0.376 ns) | 0.6 (0.181 ns) r2=0.14 |
| MET_2024 | SMA | 1.8 (0.226 ns) r2=NE | – (0.493 ns) | – (0.500 ns) | – (0.500 ns) |
| MET_2024 | Clover x Loc | – (0.493 ns) | – (0.500 ns) | – (0.500 ns) | – (0.500 ns) |
| MET_2024 | Oat x Loc | – (0.498 ns) | 3.7 (0.500 ns) | – (0.500 ns) | 1.0 (0.052 ns) |
| MET_2024 | SMA x Loc | 4.5 (0.033 *) | 6.8 (0.013 *) | 5.5 (0.004 **) | 27.3 (<0.001 ***) |
| MET_2024 | Residual variance | AL_2024 12500; FL_2024 92500 | AL_2024 14200; FL_2024 250000 | AL_2024 14900; FL_2024 302000 | AL_2024 0.0288; FL_2024 0.0138 |

Cells give the percentage of total variance (likelihood-ratio test p value; * p < 0.05, ** p < 0.01, *** p < 0.001) and, for main genetic terms, Cullis reliability (r2); the residual row gives the residual variance of each trial. – variance at the boundary (below 0.1% of total variance). NE, not estimable (negative reliability).

AL, Auburn, Alabama; FL, Citra, Florida; GMA, general mixing ability; SMA, specific mixing ability; BLUP, identity matrices; GBLUP and G-RKHS, genomic linear and Gaussian kernels; PBLUP and P-RKHS, phenomic linear and Gaussian kernels; G+PBLUP and G+P-RKHS, combined genomic and phenomic kernels.

**Table S9.** Variance components across all four trials (MET_All4).

| **Set** | **term** | **Clover biomass** | **Oat biomass** | **Total biomass** | **Clover proportion** |
| --- | --- | --- | --- | --- | --- |
| MET_All4 | Clover (2023) | 281 (0.002 **) r2=0.37 | – (0.750 ns) | – (0.461 ns) | 0.00625 (<0.001 ***) r2=0.62 |
| MET_All4 | Clover (2024) | 270 (0.002 **) r2=NE | – (0.750 ns) | – (0.461 ns) | – (<0.001 ***) |
| MET_All4 | Oat | – (0.312 ns) | 243 (0.050 *) r2=0.69 | 149 (0.368 ns) r2=0.51 | 0.0000914 (0.387 ns) r2=NE |
| MET_All4 | SMA | – (0.500 ns) | – (0.500 ns) | – (0.500 ns) | – (0.500 ns) |
| MET_All4 | Clover x Loc | 273 (<0.001 ***) | – (0.181 ns) | 354 (0.010 *) | 0.000890 (0.021 *) |
| MET_All4 | Oat x Year | – (0.500 ns) | – (0.499 ns) | – (0.500 ns) | 0.000758 (0.015 *) |
| MET_All4 | Oat x Loc | – (0.500 ns) | – (0.500 ns) | – (0.500 ns) | 0.000233 (0.200 ns) |
| MET_All4 | Oat x Year x Loc | – (0.245 ns) | 324 (0.001 **) | 211 (0.056 ns) | 0.000297 (0.121 ns) |
| MET_All4 | SMA x Loc | 624 (<0.001 ***) | 1810 (<0.001 ***) | 3060 (<0.001 ***) | 0.00726 (<0.001 ***) |
| MET_All4 | Residual variance | AL_2023 1300; AL_2024 15100; FL_2023 1960; FL_2024 95000 | AL_2023 11900; AL_2024 20200; FL_2023 908; FL_2024 274000 | AL_2023 17100; AL_2024 17600; FL_2023 1100; FL_2024 307000 | AL_2023 0.0161; AL_2024 0.0290; FL_2023 0.0368; FL_2024 0.0140 |

Clover GMA was fitted with a separate variance for each cohort; the two cohort variances were tested jointly. Cells give variance components (likelihood-ratio test p value) and Cullis reliability (r2); no percentages are given for this model. – variance at the boundary. NE, not estimable (negative reliability).

AL, Auburn, Alabama; FL, Citra, Florida; GMA, general mixing ability; SMA, specific mixing ability; BLUP, identity matrices; GBLUP and G-RKHS, genomic linear and Gaussian kernels; PBLUP and P-RKHS, phenomic linear and Gaussian kernels; G+PBLUP and G+P-RKHS, combined genomic and phenomic kernels.

**Table S10.** Genetic correlations between AL and FL for clover GMA, oat GMA and SMA.

| **Set** | **effect** | **Clover biomass** | **Oat biomass** | **Total biomass** | **Clover proportion** |
| --- | --- | --- | --- | --- | --- |
| MET_2023 | Clover GMA | 0.49 | – | 0.16 | 0.69 |
| MET_2023 | Oat GMA | – | 0.45 | 0.48 | 0.61 |
| MET_2023 | SMA | – | – | – | – |
| MET_2024 | Clover GMA | – | – | – | 1.00 |
| MET_2024 | Oat GMA | 1.00 | 0.07 | – | 0.38 |
| MET_2024 | SMA | 0.29 | – | – | – |
| MET_All4 | Clover GMA (2023) | 0.51 | – | – | 0.88 |
| MET_All4 | Clover GMA (2024) | 0.50 | – | – | – |
| MET_All4 | Oat GMA | – | 0.43 | 0.41 | 0.62 |
| MET_All4 | SMA | – | – | – | – |

Correlations from Equations 4 and 5. – main (or cohort-specific) genetic variance at the boundary (below 0.1% of total variance).

AL, Auburn, Alabama; FL, Citra, Florida; GMA, general mixing ability; SMA, specific mixing ability; BLUP, identity matrices; GBLUP and G-RKHS, genomic linear and Gaussian kernels; PBLUP and P-RKHS, phenomic linear and Gaussian kernels; G+PBLUP and G+P-RKHS, combined genomic and phenomic kernels.

**Table S11.** Predictive ability within trials by scenario, target, trait, trial and model.

| **Task** | **Target** | **Trait** | **Trial** | **BLUP** | **GBLUP** | **G-RKHS** | **PBLUP** | **P-RKHS** | **G+PBLUP** | **G+P-RKHS** |
| --- | --- | --- | --- | --- | --- | --- | --- | --- | --- | --- |
| T2 (new combination) | Combination value | Clover biomass | AL_2023 | 0.36 (0.02) | 0.37 (0.02) | 0.37 (0.02) | 0.43 (0.01) | 0.48 (0.01) | 0.43 (0.01) | 0.48 (0.01) |
| T2 (new combination) | Combination value | Clover biomass | FL_2023 | 0.07 (0.03) | 0.06 (0.02) | 0.07 (0.03) | 0.21 (0.02) | 0.17 (0.02) | 0.19 (0.02) | 0.17 (0.02) |
| T2 (new combination) | Combination value | Clover biomass | AL_2024 | -0.01 (0.02) | -0.04 (0.03) | -0.03 (0.02) | 0.11 (0.02) | 0.09 (0.02) | 0.08 (0.02) | 0.07 (0.02) |
| T2 (new combination) | Combination value | Clover biomass | FL_2024 | 0.07 (0.03) | 0.09 (0.03) | 0.07 (0.03) | 0.26 (0.02) | 0.24 (0.02) | 0.29 (0.02) | 0.26 (0.02) |
| T2 (new combination) | Combination value | Oat biomass | AL_2023 | 0.09 (0.03) | 0.08 (0.03) | 0.08 (0.03) | 0.05 (0.03) | 0.07 (0.03) | 0.07 (0.03) | 0.07 (0.04) |
| T2 (new combination) | Combination value | Oat biomass | FL_2023 | 0.25 (0.02) | 0.24 (0.02) | 0.25 (0.02) | 0.26 (0.02) | 0.28 (0.01) | 0.28 (0.02) | 0.27 (0.02) |
| T2 (new combination) | Combination value | Oat biomass | AL_2024 | -0.05 (0.05) | -0.02 (0.04) | -0.06 (0.04) | 0.15 (0.02) | 0.08 (0.02) | 0.15 (0.02) | 0.07 (0.03) |
| T2 (new combination) | Combination value | Oat biomass | FL_2024 | 0.24 (0.02) | 0.23 (0.02) | 0.23 (0.02) | 0.24 (0.01) | 0.27 (0.01) | 0.27 (0.01) | 0.25 (0.02) |
| T2 (new combination) | Combination value | Total biomass | AL_2023 | 0.16 (0.03) | 0.17 (0.03) | 0.17 (0.03) | 0.24 (0.01) | 0.26 (0.03) | 0.28 (0.02) | 0.29 (0.02) |
| T2 (new combination) | Combination value | Total biomass | FL_2023 | 0.12 (0.01) | 0.10 (0.02) | 0.11 (0.02) | 0.32 (0.01) | 0.29 (0.02) | 0.30 (0.01) | 0.28 (0.02) |
| T2 (new combination) | Combination value | Total biomass | AL_2024 | -0.04 (0.03) | -0.05 (0.03) | -0.04 (0.03) | 0.11 (0.02) | 0.11 (0.02) | 0.09 (0.02) | 0.09 (0.02) |
| T2 (new combination) | Combination value | Total biomass | FL_2024 | 0.17 (0.02) | 0.17 (0.02) | 0.17 (0.02) | 0.12 (0.03) | 0.17 (0.04) | 0.19 (0.02) | 0.19 (0.03) |
| T2 (new combination) | Combination value | Clover proportion | AL_2023 | 0.39 (0.01) | 0.41 (0.01) | 0.41 (0.01) | 0.49 (0.01) | 0.52 (0.01) | 0.49 (0.01) | 0.52 (0.01) |
| T2 (new combination) | Combination value | Clover proportion | FL_2023 | 0.20 (0.02) | 0.22 (0.03) | 0.24 (0.03) | 0.14 (0.02) | 0.18 (0.02) | 0.26 (0.03) | 0.25 (0.02) |
| T2 (new combination) | Combination value | Clover proportion | AL_2024 | -0.08 (0.03) | -0.16 (0.03) | -0.04 (0.02) | 0.06 (0.04) | 0.05 (0.03) | -0.07 (0.04) | 0.01 (0.03) |
| T2 (new combination) | Combination value | Clover proportion | FL_2024 | 0.12 (0.03) | 0.12 (0.02) | 0.11 (0.03) | 0.35 (0.01) | 0.33 (0.01) | 0.35 (0.01) | 0.33 (0.01) |
| T1_CC (new clover family) | Combination value | Clover biomass | AL_2023 | -0.15 (0.05) | 0.14 (0.02) | 0.15 (0.02) | 0.48 (0.01) | 0.46 (0.01) | 0.48 (0.01) | 0.46 (0.01) |
| T1_CC (new clover family) | Combination value | Clover biomass | FL_2023 | -0.13 (0.03) | -0.05 (0.03) | -0.06 (0.03) | 0.20 (0.01) | 0.14 (0.02) | 0.19 (0.01) | 0.14 (0.03) |
| T1_CC (new clover family) | Combination value | Clover biomass | AL_2024 | 0.00 (0.03) | -0.01 (0.03) | 0.02 (0.02) | 0.10 (0.03) | 0.09 (0.03) | 0.09 (0.03) | 0.08 (0.03) |
| T1_CC (new clover family) | Combination value | Clover biomass | FL_2024 | 0.09 (0.04) | 0.11 (0.03) | 0.09 (0.03) | 0.26 (0.01) | 0.27 (0.02) | 0.30 (0.01) | 0.29 (0.01) |
| T1_CC (new clover family) | Combination value | Oat biomass | AL_2023 | 0.07 (0.01) | 0.07 (0.02) | 0.07 (0.02) | 0.04 (0.03) | 0.04 (0.02) | 0.08 (0.03) | 0.06 (0.02) |
| T1_CC (new clover family) | Combination value | Oat biomass | FL_2023 | 0.27 (0.02) | 0.26 (0.01) | 0.26 (0.02) | 0.27 (0.02) | 0.29 (0.01) | 0.29 (0.02) | 0.28 (0.01) |
| T1_CC (new clover family) | Combination value | Oat biomass | AL_2024 | -0.04 (0.03) | -0.04 (0.03) | -0.04 (0.02) | 0.16 (0.01) | 0.11 (0.02) | 0.16 (0.02) | 0.10 (0.02) |
| T1_CC (new clover family) | Combination value | Oat biomass | FL_2024 | 0.27 (0.02) | 0.27 (0.02) | 0.27 (0.02) | 0.27 (0.02) | 0.31 (0.02) | 0.32 (0.01) | 0.30 (0.02) |
| T1_CC (new clover family) | Combination value | Total biomass | AL_2023 | 0.14 (0.03) | 0.14 (0.02) | 0.15 (0.02) | 0.25 (0.03) | 0.25 (0.02) | 0.30 (0.02) | 0.29 (0.02) |
| T1_CC (new clover family) | Combination value | Total biomass | FL_2023 | 0.06 (0.03) | 0.05 (0.03) | 0.05 (0.03) | 0.31 (0.01) | 0.28 (0.02) | 0.30 (0.01) | 0.28 (0.01) |
| T1_CC (new clover family) | Combination value | Total biomass | AL_2024 | -0.09 (0.04) | -0.01 (0.03) | -0.08 (0.03) | 0.09 (0.04) | 0.08 (0.03) | 0.10 (0.04) | 0.08 (0.04) |
| T1_CC (new clover family) | Combination value | Total biomass | FL_2024 | 0.18 (0.03) | 0.17 (0.02) | 0.18 (0.02) | 0.14 (0.03) | 0.20 (0.02) | 0.21 (0.02) | 0.21 (0.02) |
| T1_CC (new clover family) | Combination value | Clover proportion | AL_2023 | 0.13 (0.02) | 0.24 (0.02) | 0.23 (0.02) | 0.53 (0.01) | 0.50 (0.01) | 0.53 (0.01) | 0.49 (0.01) |
| T1_CC (new clover family) | Combination value | Clover proportion | FL_2023 | 0.14 (0.03) | 0.16 (0.03) | 0.16 (0.03) | 0.13 (0.02) | 0.16 (0.02) | 0.23 (0.02) | 0.18 (0.03) |
| T1_CC (new clover family) | Combination value | Clover proportion | AL_2024 | -0.05 (0.03) | -0.11 (0.01) | -0.02 (0.02) | 0.06 (0.03) | 0.07 (0.03) | -0.03 (0.03) | 0.04 (0.03) |
| T1_CC (new clover family) | Combination value | Clover proportion | FL_2024 | 0.13 (0.04) | 0.13 (0.04) | 0.13 (0.04) | 0.36 (0.01) | 0.36 (0.02) | 0.36 (0.01) | 0.36 (0.02) |
| T1_CC (new clover family) | Clover GMA | Clover biomass | AL_2023 | - | 0.18 (0.04) | 0.20 (0.07) | 0.73 (0.01) | 0.69 (0.02) | 0.72 (0.01) | 0.68 (0.01) |
| T1_CC (new clover family) | Clover GMA | Clover biomass | FL_2023 | - | 0.11 (0.05) | 0.03 (0.05) | 0.41 (0.02) | 0.30 (0.03) | 0.44 (0.02) | 0.31 (0.03) |
| T1_CC (new clover family) | Clover GMA | Clover biomass | AL_2024 | - | -0.02 (0.05) | 0.01 (0.06) | 0.34 (0.03) | 0.21 (0.04) | 0.34 (0.03) | 0.21 (0.05) |
| T1_CC (new clover family) | Clover GMA | Clover biomass | FL_2024 | - | 0.01 (0.04) | -0.05 (0.05) | 0.52 (0.01) | 0.44 (0.03) | 0.52 (0.01) | 0.46 (0.03) |
| T1_CC (new clover family) | Clover GMA | Oat biomass | AL_2023 | - | 0.04 (0.05) | 0.02 (0.08) | 0.01 (0.09) | 0.03 (0.08) | -0.00 (0.07) | 0.04 (0.06) |
| T1_CC (new clover family) | Clover GMA | Oat biomass | FL_2023 | - | -0.13 (0.06) | -0.02 (0.10) | 0.39 (0.03) | 0.25 (0.04) | 0.36 (0.03) | 0.24 (0.03) |
| T1_CC (new clover family) | Clover GMA | Oat biomass | AL_2024 | - | -0.07 (0.03) | -0.03 (0.07) | 0.53 (0.02) | 0.43 (0.04) | 0.54 (0.02) | 0.42 (0.04) |
| T1_CC (new clover family) | Clover GMA | Oat biomass | FL_2024 | - | -0.11 (0.06) | -0.04 (0.05) | 0.36 (0.04) | 0.24 (0.05) | 0.37 (0.04) | 0.25 (0.05) |
| T1_CC (new clover family) | Clover GMA | Total biomass | AL_2023 | - | -0.05 (0.08) | -0.04 (0.06) | 0.48 (0.03) | 0.50 (0.03) | 0.51 (0.03) | 0.50 (0.02) |
| T1_CC (new clover family) | Clover GMA | Total biomass | FL_2023 | - | 0.03 (0.07) | 0.03 (0.05) | 0.54 (0.01) | 0.48 (0.02) | 0.53 (0.01) | 0.48 (0.02) |
| T1_CC (new clover family) | Clover GMA | Total biomass | AL_2024 | - | -0.01 (0.06) | 0.01 (0.10) | 0.28 (0.06) | 0.26 (0.05) | 0.29 (0.06) | 0.26 (0.05) |
| T1_CC (new clover family) | Clover GMA | Total biomass | FL_2024 | - | -0.05 (0.04) | -0.05 (0.06) | 0.29 (0.02) | 0.15 (0.07) | 0.31 (0.02) | 0.20 (0.06) |
| T1_CC (new clover family) | Clover GMA | Clover proportion | AL_2023 | - | 0.32 (0.03) | 0.28 (0.06) | 0.73 (0.01) | 0.66 (0.02) | 0.73 (0.01) | 0.66 (0.02) |
| T1_CC (new clover family) | Clover GMA | Clover proportion | FL_2023 | - | 0.12 (0.04) | 0.05 (0.08) | 0.34 (0.03) | 0.17 (0.03) | 0.36 (0.02) | 0.17 (0.06) |
| T1_CC (new clover family) | Clover GMA | Clover proportion | AL_2024 | - | 0.01 (0.06) | -0.00 (0.05) | 0.37 (0.06) | 0.21 (0.08) | 0.29 (0.08) | 0.17 (0.10) |
| T1_CC (new clover family) | Clover GMA | Clover proportion | FL_2024 | - | -0.04 (0.03) | -0.06 (0.05) | 0.59 (0.01) | 0.53 (0.02) | 0.59 (0.01) | 0.54 (0.02) |
| T1_OAT (new oat line) | Combination value | Clover biomass | AL_2023 | 0.37 | 0.36 | 0.37 | 0.46 | 0.48 | 0.46 | 0.48 |
| T1_OAT (new oat line) | Combination value | Clover biomass | FL_2023 | 0.11 | 0.06 | 0.12 | 0.20 | 0.18 | 0.17 | 0.20 |
| T1_OAT (new oat line) | Combination value | Clover biomass | AL_2024 | -0.13 | -0.12 | -0.14 | 0.11 | 0.08 | 0.06 | 0.06 |
| T1_OAT (new oat line) | Combination value | Clover biomass | FL_2024 | -0.04 | -0.08 | -0.07 | 0.19 | 0.18 | 0.22 | 0.19 |
| T1_OAT (new oat line) | Combination value | Oat biomass | AL_2023 | -0.09 | -0.06 | -0.07 | -0.01 | -0.04 | -0.06 | -0.06 |
| T1_OAT (new oat line) | Combination value | Oat biomass | FL_2023 | -0.00 | -0.05 | -0.07 | 0.21 | 0.26 | 0.11 | 0.17 |
| T1_OAT (new oat line) | Combination value | Oat biomass | AL_2024 | -0.08 | -0.03 | -0.07 | 0.13 | 0.05 | 0.14 | 0.05 |
| T1_OAT (new oat line) | Combination value | Oat biomass | FL_2024 | -0.19 | -0.06 | -0.12 | 0.12 | 0.11 | 0.09 | 0.00 |
| T1_OAT (new oat line) | Combination value | Total biomass | AL_2023 | -0.03 | -0.04 | -0.06 | 0.20 | 0.17 | 0.16 | 0.17 |
| T1_OAT (new oat line) | Combination value | Total biomass | FL_2023 | 0.09 | 0.03 | 0.06 | 0.31 | 0.28 | 0.26 | 0.27 |
| T1_OAT (new oat line) | Combination value | Total biomass | AL_2024 | -0.02 | -0.10 | -0.02 | 0.12 | 0.08 | 0.11 | 0.08 |
| T1_OAT (new oat line) | Combination value | Total biomass | FL_2024 | -0.18 | -0.06 | -0.13 | -0.00 | -0.01 | 0.05 | 0.01 |
| T1_OAT (new oat line) | Combination value | Clover proportion | AL_2023 | 0.35 | 0.31 | 0.34 | 0.50 | 0.48 | 0.48 | 0.45 |
| T1_OAT (new oat line) | Combination value | Clover proportion | FL_2023 | 0.12 | 0.12 | 0.17 | 0.15 | 0.15 | 0.20 | 0.20 |
| T1_OAT (new oat line) | Combination value | Clover proportion | AL_2024 | -0.09 | -0.13 | -0.04 | 0.02 | 0.09 | -0.07 | 0.08 |
| T1_OAT (new oat line) | Combination value | Clover proportion | FL_2024 | -0.01 | -0.06 | -0.06 | 0.25 | 0.24 | 0.26 | 0.23 |
| T1_OAT (new oat line) | Oat GMA | Clover biomass | AL_2023 | - | -0.32 | -0.49 | 0.32 | 0.02 | 0.30 | 0.02 |
| T1_OAT (new oat line) | Oat GMA | Clover biomass | FL_2023 | - | 0.23 | 0.12 | -0.05 | -0.08 | -0.03 | -0.08 |
| T1_OAT (new oat line) | Oat GMA | Clover biomass | AL_2024 | - | -0.13 | 0.01 | 0.27 | 0.24 | -0.04 | 0.22 |
| T1_OAT (new oat line) | Oat GMA | Clover biomass | FL_2024 | - | -0.24 | -0.36 | -0.01 | -0.05 | -0.20 | -0.33 |
| T1_OAT (new oat line) | Oat GMA | Oat biomass | AL_2023 | - | -0.52 | -0.53 | 0.37 | 0.12 | -0.24 | -0.57 |
| T1_OAT (new oat line) | Oat GMA | Oat biomass | FL_2023 | - | -0.03 | 0.01 | 0.38 | 0.58 | -0.00 | 0.36 |
| T1_OAT (new oat line) | Oat GMA | Oat biomass | AL_2024 | - | 0.14 | 0.38 | 0.01 | -0.18 | 0.16 | 0.14 |
| T1_OAT (new oat line) | Oat GMA | Oat biomass | FL_2024 | - | 0.17 | 0.12 | 0.27 | 0.24 | 0.19 | 0.18 |
| T1_OAT (new oat line) | Oat GMA | Total biomass | AL_2023 | - | -0.36 | -0.08 | 0.29 | 0.08 | -0.26 | -0.09 |
| T1_OAT (new oat line) | Oat GMA | Total biomass | FL_2023 | - | -0.46 | -0.28 | 0.58 | 0.58 | 0.26 | 0.46 |
| T1_OAT (new oat line) | Oat GMA | Total biomass | AL_2024 | - | 0.08 | 0.05 | 0.36 | 0.19 | 0.34 | 0.20 |
| T1_OAT (new oat line) | Oat GMA | Total biomass | FL_2024 | - | 0.16 | 0.12 | -0.14 | -0.06 | 0.03 | -0.00 |
| T1_OAT (new oat line) | Oat GMA | Clover proportion | AL_2023 | - | -0.31 | -0.17 | 0.69 | 0.39 | 0.58 | 0.18 |
| T1_OAT (new oat line) | Oat GMA | Clover proportion | FL_2023 | - | 0.10 | 0.21 | 0.04 | 0.12 | 0.09 | 0.22 |
| T1_OAT (new oat line) | Oat GMA | Clover proportion | AL_2024 | - | 0.11 | 0.27 | -0.05 | -0.02 | 0.01 | 0.32 |
| T1_OAT (new oat line) | Oat GMA | Clover proportion | FL_2024 | - | -0.09 | -0.12 | 0.19 | 0.14 | 0.00 | -0.04 |
| T0 (both parents new) | Combination value | Clover biomass | AL_2023 | - | 0.12 (0.03) | 0.14 (0.03) | 0.45 (0.01) | 0.47 (0.01) | 0.45 (0.01) | 0.46 (0.01) |
| T0 (both parents new) | Combination value | Clover biomass | FL_2023 | - | 0.00 (0.04) | 0.01 (0.04) | 0.17 (0.02) | 0.13 (0.03) | 0.19 (0.02) | 0.15 (0.03) |
| T0 (both parents new) | Combination value | Clover biomass | AL_2024 | - | -0.08 (0.03) | -0.08 (0.02) | 0.07 (0.03) | 0.06 (0.02) | 0.05 (0.02) | 0.05 (0.02) |
| T0 (both parents new) | Combination value | Clover biomass | FL_2024 | - | -0.05 (0.03) | -0.06 (0.03) | 0.20 (0.01) | 0.20 (0.01) | 0.24 (0.01) | 0.21 (0.01) |
| T0 (both parents new) | Combination value | Oat biomass | AL_2023 | - | -0.04 (0.03) | -0.05 (0.04) | 0.00 (0.03) | -0.00 (0.03) | -0.02 (0.04) | -0.01 (0.03) |
| T0 (both parents new) | Combination value | Oat biomass | FL_2023 | - | -0.07 (0.03) | -0.07 (0.03) | 0.16 (0.02) | 0.23 (0.02) | 0.06 (0.02) | 0.11 (0.03) |
| T0 (both parents new) | Combination value | Oat biomass | AL_2024 | - | -0.04 (0.03) | -0.05 (0.02) | 0.14 (0.01) | 0.08 (0.02) | 0.14 (0.01) | 0.07 (0.02) |
| T0 (both parents new) | Combination value | Oat biomass | FL_2024 | - | -0.03 (0.02) | -0.07 (0.03) | 0.08 (0.01) | 0.12 (0.03) | 0.08 (0.02) | 0.06 (0.02) |
| T0 (both parents new) | Combination value | Total biomass | AL_2023 | - | -0.17 (0.03) | -0.20 (0.03) | 0.19 (0.02) | 0.15 (0.02) | 0.20 (0.02) | 0.17 (0.02) |
| T0 (both parents new) | Combination value | Total biomass | FL_2023 | - | -0.04 (0.03) | -0.04 (0.03) | 0.29 (0.02) | 0.27 (0.02) | 0.26 (0.03) | 0.26 (0.02) |
| T0 (both parents new) | Combination value | Total biomass | AL_2024 | - | -0.08 (0.04) | -0.06 (0.04) | 0.08 (0.04) | 0.05 (0.02) | 0.08 (0.04) | 0.04 (0.02) |
| T0 (both parents new) | Combination value | Total biomass | FL_2024 | - | -0.06 (0.03) | -0.10 (0.04) | 0.00 (0.03) | 0.01 (0.03) | 0.06 (0.02) | 0.04 (0.03) |
| T0 (both parents new) | Combination value | Clover proportion | AL_2023 | - | 0.05 (0.01) | 0.07 (0.02) | 0.49 (0.01) | 0.46 (0.01) | 0.47 (0.01) | 0.44 (0.01) |
| T0 (both parents new) | Combination value | Clover proportion | FL_2023 | - | -0.01 (0.05) | -0.03 (0.05) | 0.11 (0.03) | 0.11 (0.03) | 0.13 (0.03) | 0.08 (0.03) |
| T0 (both parents new) | Combination value | Clover proportion | AL_2024 | - | -0.04 (0.04) | -0.01 (0.03) | 0.02 (0.03) | 0.10 (0.03) | -0.04 (0.03) | 0.09 (0.04) |
| T0 (both parents new) | Combination value | Clover proportion | FL_2024 | - | -0.10 (0.03) | -0.11 (0.03) | 0.24 (0.01) | 0.24 (0.01) | 0.26 (0.01) | 0.23 (0.01) |
| T0 (both parents new) | Clover GMA | Clover biomass | AL_2023 | - | 0.17 (0.04) | 0.20 (0.08) | 0.72 (0.01) | 0.68 (0.02) | 0.73 (0.01) | 0.67 (0.02) |
| T0 (both parents new) | Clover GMA | Clover biomass | FL_2023 | - | 0.09 (0.06) | 0.04 (0.07) | 0.39 (0.01) | 0.30 (0.03) | 0.43 (0.01) | 0.31 (0.04) |
| T0 (both parents new) | Clover GMA | Clover biomass | AL_2024 | - | -0.09 (0.04) | -0.08 (0.07) | 0.35 (0.04) | 0.22 (0.04) | 0.34 (0.04) | 0.20 (0.05) |
| T0 (both parents new) | Clover GMA | Clover biomass | FL_2024 | - | -0.02 (0.03) | -0.02 (0.05) | 0.50 (0.01) | 0.44 (0.03) | 0.50 (0.01) | 0.46 (0.02) |
| T0 (both parents new) | Clover GMA | Oat biomass | AL_2023 | - | 0.08 (0.07) | 0.04 (0.08) | 0.07 (0.03) | 0.11 (0.03) | 0.02 (0.03) | 0.13 (0.03) |
| T0 (both parents new) | Clover GMA | Oat biomass | FL_2023 | - | -0.13 (0.06) | -0.05 (0.07) | 0.31 (0.04) | 0.22 (0.04) | 0.28 (0.04) | 0.21 (0.03) |
| T0 (both parents new) | Clover GMA | Oat biomass | AL_2024 | - | -0.04 (0.05) | 0.01 (0.07) | 0.52 (0.03) | 0.39 (0.05) | 0.51 (0.03) | 0.39 (0.05) |
| T0 (both parents new) | Clover GMA | Oat biomass | FL_2024 | - | -0.16 (0.03) | 0.05 (0.10) | 0.33 (0.06) | 0.23 (0.06) | 0.33 (0.06) | 0.24 (0.07) |
| T0 (both parents new) | Clover GMA | Total biomass | AL_2023 | - | 0.02 (0.06) | 0.03 (0.07) | 0.48 (0.02) | 0.47 (0.04) | 0.52 (0.03) | 0.49 (0.03) |
| T0 (both parents new) | Clover GMA | Total biomass | FL_2023 | - | 0.05 (0.07) | 0.06 (0.08) | 0.52 (0.01) | 0.48 (0.02) | 0.52 (0.01) | 0.48 (0.02) |
| T0 (both parents new) | Clover GMA | Total biomass | AL_2024 | - | -0.05 (0.07) | 0.02 (0.07) | 0.26 (0.06) | 0.27 (0.03) | 0.27 (0.06) | 0.26 (0.03) |
| T0 (both parents new) | Clover GMA | Total biomass | FL_2024 | - | -0.07 (0.04) | 0.04 (0.04) | 0.30 (0.03) | 0.18 (0.08) | 0.31 (0.02) | 0.21 (0.05) |
| T0 (both parents new) | Clover GMA | Clover proportion | AL_2023 | - | 0.33 (0.04) | 0.28 (0.06) | 0.74 (0.01) | 0.68 (0.02) | 0.74 (0.01) | 0.68 (0.02) |
| T0 (both parents new) | Clover GMA | Clover proportion | FL_2023 | - | 0.07 (0.04) | 0.05 (0.05) | 0.32 (0.02) | 0.18 (0.02) | 0.34 (0.02) | 0.18 (0.04) |
| T0 (both parents new) | Clover GMA | Clover proportion | AL_2024 | - | 0.06 (0.04) | 0.02 (0.05) | 0.27 (0.07) | 0.19 (0.07) | 0.18 (0.08) | 0.15 (0.07) |
| T0 (both parents new) | Clover GMA | Clover proportion | FL_2024 | - | -0.05 (0.03) | -0.06 (0.06) | 0.56 (0.01) | 0.49 (0.02) | 0.56 (0.01) | 0.51 (0.02) |
| T0 (both parents new) | Oat GMA | Clover biomass | AL_2023 | - | -0.34 (0.04) | -0.26 (0.09) | 0.33 (0.04) | -0.02 (0.06) | 0.19 (0.06) | -0.01 (0.06) |
| T0 (both parents new) | Oat GMA | Clover biomass | FL_2023 | - | 0.11 (0.15) | 0.15 (0.09) | 0.05 (0.09) | -0.02 (0.11) | 0.08 (0.10) | -0.00 (0.09) |
| T0 (both parents new) | Oat GMA | Clover biomass | AL_2024 | - | -0.14 (0.04) | 0.01 (0.06) | 0.27 (0.06) | 0.25 (0.04) | 0.06 (0.11) | 0.25 (0.05) |
| T0 (both parents new) | Oat GMA | Clover biomass | FL_2024 | - | -0.25 (0.02) | -0.37 (0.02) | -0.04 (0.02) | -0.09 (0.02) | -0.22 (0.03) | -0.35 (0.03) |
| T0 (both parents new) | Oat GMA | Oat biomass | AL_2023 | - | -0.51 (0.02) | -0.52 (0.03) | 0.35 (0.02) | 0.10 (0.04) | -0.18 (0.05) | -0.19 (0.06) |
| T0 (both parents new) | Oat GMA | Oat biomass | FL_2023 | - | -0.03 (0.01) | 0.02 (0.03) | 0.32 (0.03) | 0.57 (0.01) | 0.01 (0.02) | 0.39 (0.04) |
| T0 (both parents new) | Oat GMA | Oat biomass | AL_2024 | - | 0.12 (0.06) | 0.13 (0.08) | -0.03 (0.12) | -0.17 (0.05) | 0.05 (0.10) | -0.15 (0.08) |
| T0 (both parents new) | Oat GMA | Oat biomass | FL_2024 | - | 0.17 (0.01) | 0.16 (0.03) | 0.21 (0.03) | 0.23 (0.02) | 0.16 (0.02) | 0.21 (0.04) |
| T0 (both parents new) | Oat GMA | Total biomass | AL_2023 | - | -0.35 (0.02) | -0.08 (0.02) | 0.28 (0.03) | 0.07 (0.02) | -0.26 (0.02) | -0.15 (0.03) |
| T0 (both parents new) | Oat GMA | Total biomass | FL_2023 | - | -0.45 (0.03) | -0.29 (0.02) | 0.56 (0.02) | 0.59 (0.02) | 0.31 (0.05) | 0.48 (0.03) |
| T0 (both parents new) | Oat GMA | Total biomass | AL_2024 | - | 0.10 (0.08) | 0.10 (0.06) | 0.41 (0.03) | 0.24 (0.05) | 0.40 (0.04) | 0.20 (0.07) |
| T0 (both parents new) | Oat GMA | Total biomass | FL_2024 | - | 0.17 (0.02) | 0.12 (0.02) | -0.13 (0.01) | -0.06 (0.04) | 0.04 (0.04) | -0.02 (0.07) |
| T0 (both parents new) | Oat GMA | Clover proportion | AL_2023 | - | -0.31 (0.02) | -0.28 (0.07) | 0.69 (0.01) | 0.43 (0.02) | 0.58 (0.02) | 0.21 (0.05) |
| T0 (both parents new) | Oat GMA | Clover proportion | FL_2023 | - | 0.10 (0.02) | 0.17 (0.04) | 0.05 (0.07) | 0.10 (0.04) | 0.09 (0.02) | 0.19 (0.05) |
| T0 (both parents new) | Oat GMA | Clover proportion | AL_2024 | - | 0.10 (0.03) | 0.20 (0.09) | 0.10 (0.09) | -0.00 (0.12) | -0.04 (0.04) | 0.23 (0.10) |
| T0 (both parents new) | Oat GMA | Clover proportion | FL_2024 | - | -0.11 (0.03) | -0.18 (0.04) | 0.18 (0.02) | 0.13 (0.01) | 0.00 (0.03) | -0.04 (0.03) |

Values are mean predictive ability (Pearson r between predictions and held-out BLUEs) with the standard deviation over cross-validation repeats in parentheses; T1_OAT was run once. '-' marks BLUP where the test entry had no records (its predicted GMA is zero) and models not fitted in that scenario.

AL, Auburn, Alabama; FL, Citra, Florida; GMA, general mixing ability; SMA, specific mixing ability; BLUP, identity matrices; GBLUP and G-RKHS, genomic linear and Gaussian kernels; PBLUP and P-RKHS, phenomic linear and Gaussian kernels; G+PBLUP and G+P-RKHS, combined genomic and phenomic kernels.

**Table S12.** Predictive ability on across-environment BLUEs (MET_2023, MET_2024 and MET_All4).

| **Set** | **Task** | **Target** | **Trait** | **Scored** | **BLUP** | **GBLUP** | **G-RKHS** | **PBLUP** | **P-RKHS** | **G+PBLUP** | **G+P-RKHS** |
| --- | --- | --- | --- | --- | --- | --- | --- | --- | --- | --- | --- |
| MET_2023 | T2 (new combination) | Combination value | Clover biomass | All | 0.28 (0.02) | 0.28 (0.02) | 0.29 (0.02) | 0.36 (0.01) | 0.37 (0.01) | 0.36 (0.01) | 0.36 (0.01) |
| MET_2023 | T2 (new combination) | Combination value | Oat biomass | All | 0.30 (0.01) | 0.30 (0.01) | 0.30 (0.01) | 0.30 (0.01) | 0.30 (0.01) | 0.29 (0.02) | 0.30 (0.02) |
| MET_2023 | T2 (new combination) | Combination value | Total biomass | All | 0.23 (0.01) | 0.23 (0.01) | 0.23 (0.02) | 0.32 (0.01) | 0.32 (0.01) | 0.32 (0.01) | 0.31 (0.01) |
| MET_2023 | T2 (new combination) | Combination value | Clover proportion | All | 0.38 (0.01) | 0.39 (0.01) | 0.39 (0.01) | 0.45 (0.01) | 0.44 (0.01) | 0.45 (0.01) | 0.44 (0.01) |
| MET_2023 | T1_CC (new clover family) | Combination value | Clover biomass | All | -0.07 (0.04) | 0.07 (0.01) | 0.09 (0.01) | 0.36 (0.01) | 0.35 (0.01) | 0.35 (0.01) | 0.34 (0.01) |
| MET_2023 | T1_CC (new clover family) | Combination value | Oat biomass | All | 0.30 (0.01) | 0.31 (0.01) | 0.31 (0.01) | 0.30 (0.01) | 0.31 (0.01) | 0.30 (0.01) | 0.31 (0.01) |
| MET_2023 | T1_CC (new clover family) | Combination value | Total biomass | All | 0.22 (0.02) | 0.21 (0.03) | 0.22 (0.02) | 0.32 (0.01) | 0.32 (0.01) | 0.32 (0.02) | 0.32 (0.01) |
| MET_2023 | T1_CC (new clover family) | Combination value | Clover proportion | All | 0.17 (0.01) | 0.25 (0.01) | 0.26 (0.01) | 0.45 (0.01) | 0.40 (0.01) | 0.43 (0.01) | 0.39 (0.01) |
| MET_2023 | T1_CC (new clover family) | Clover GMA | Clover biomass | All | - | 0.18 (0.03) | 0.24 (0.05) | 0.72 (0.01) | 0.69 (0.01) | 0.70 (0.01) | 0.68 (0.01) |
| MET_2023 | T1_CC (new clover family) | Clover GMA | Oat biomass | All | - | 0.04 (0.09) | 0.03 (0.06) | -0.03 (0.08) | 0.04 (0.04) | -0.03 (0.09) | 0.04 (0.05) |
| MET_2023 | T1_CC (new clover family) | Clover GMA | Total biomass | All | - | -0.03 (0.06) | -0.02 (0.05) | 0.48 (0.02) | 0.47 (0.02) | 0.48 (0.02) | 0.47 (0.02) |
| MET_2023 | T1_CC (new clover family) | Clover GMA | Clover proportion | All | - | 0.33 (0.03) | 0.34 (0.06) | 0.74 (0.01) | 0.62 (0.03) | 0.73 (0.01) | 0.62 (0.02) |
| MET_2023 | T1_OAT (new oat line) | Combination value | Clover biomass | All | 0.30 | 0.33 | 0.33 | 0.36 | 0.38 | 0.38 | 0.39 |
| MET_2023 | T1_OAT (new oat line) | Combination value | Oat biomass | All | -0.18 | -0.15 | -0.17 | 0.19 | 0.21 | -0.03 | -0.01 |
| MET_2023 | T1_OAT (new oat line) | Combination value | Total biomass | All | 0.05 | -0.07 | -0.04 | 0.26 | 0.26 | 0.19 | 0.20 |
| MET_2023 | T1_OAT (new oat line) | Combination value | Clover proportion | All | 0.32 | 0.28 | 0.32 | 0.43 | 0.42 | 0.41 | 0.39 |
| MET_2023 | T1_OAT (new oat line) | Oat GMA | Clover biomass | All | - | -0.04 | 0.26 | 0.36 | -0.01 | -0.11 | 0.15 |
| MET_2023 | T1_OAT (new oat line) | Oat GMA | Oat biomass | All | - | -0.25 | 0.00 | 0.67 | 0.69 | 0.23 | 0.33 |
| MET_2023 | T1_OAT (new oat line) | Oat GMA | Total biomass | All | - | -0.38 | -0.21 | 0.58 | 0.63 | 0.11 | 0.13 |
| MET_2023 | T1_OAT (new oat line) | Oat GMA | Clover proportion | All | - | -0.21 | -0.25 | 0.66 | 0.58 | 0.67 | 0.11 |
| MET_2023 | T0 (both parents new) | Combination value | Clover biomass | All | - | 0.10 (0.02) | 0.13 (0.02) | 0.34 (0.01) | 0.34 (0.01) | 0.33 (0.01) | 0.35 (0.01) |
| MET_2023 | T0 (both parents new) | Combination value | Oat biomass | All | - | -0.16 (0.01) | -0.18 (0.02) | 0.19 (0.01) | 0.18 (0.01) | -0.03 (0.01) | -0.02 (0.01) |
| MET_2023 | T0 (both parents new) | Combination value | Total biomass | All | - | -0.19 (0.02) | -0.21 (0.02) | 0.24 (0.01) | 0.25 (0.01) | 0.17 (0.01) | 0.19 (0.01) |
| MET_2023 | T0 (both parents new) | Combination value | Clover proportion | All | - | 0.06 (0.02) | 0.10 (0.02) | 0.40 (0.01) | 0.37 (0.01) | 0.37 (0.01) | 0.34 (0.01) |
| MET_2023 | T0 (both parents new) | Clover GMA | Clover biomass | All | - | 0.20 (0.03) | 0.23 (0.07) | 0.71 (0.01) | 0.68 (0.01) | 0.71 (0.01) | 0.67 (0.01) |
| MET_2023 | T0 (both parents new) | Clover GMA | Oat biomass | All | - | 0.06 (0.06) | 0.00 (0.08) | -0.04 (0.08) | 0.05 (0.07) | -0.02 (0.08) | 0.06 (0.08) |
| MET_2023 | T0 (both parents new) | Clover GMA | Total biomass | All | - | -0.09 (0.05) | -0.02 (0.06) | 0.48 (0.03) | 0.46 (0.03) | 0.47 (0.03) | 0.47 (0.03) |
| MET_2023 | T0 (both parents new) | Clover GMA | Clover proportion | All | - | 0.34 (0.03) | 0.31 (0.06) | 0.73 (0.02) | 0.63 (0.03) | 0.72 (0.01) | 0.62 (0.02) |
| MET_2023 | T0 (both parents new) | Oat GMA | Clover biomass | All | - | -0.05 (0.04) | -0.07 (0.16) | 0.38 (0.03) | -0.04 (0.24) | 0.24 (0.11) | -0.02 (0.21) |
| MET_2023 | T0 (both parents new) | Oat GMA | Oat biomass | All | - | -0.25 (0.01) | 0.01 (0.01) | 0.66 (0.00) | 0.68 (0.00) | 0.24 (0.02) | 0.33 (0.01) |
| MET_2023 | T0 (both parents new) | Oat GMA | Total biomass | All | - | -0.38 (0.01) | -0.23 (0.03) | 0.59 (0.01) | 0.62 (0.00) | 0.11 (0.02) | 0.11 (0.03) |
| MET_2023 | T0 (both parents new) | Oat GMA | Clover proportion | All | - | -0.20 (0.01) | -0.13 (0.08) | 0.66 (0.01) | 0.59 (0.01) | 0.65 (0.03) | 0.33 (0.10) |
| MET_2024 | T2 (new combination) | Combination value | Clover biomass | All | -0.00 (0.04) | -0.02 (0.04) | -0.02 (0.04) | 0.18 (0.01) | 0.16 (0.01) | 0.18 (0.01) | 0.16 (0.01) |
| MET_2024 | T2 (new combination) | Combination value | Oat biomass | All | -0.00 (0.02) | 0.00 (0.02) | 0.02 (0.02) | 0.06 (0.01) | 0.05 (0.02) | 0.06 (0.02) | 0.04 (0.02) |
| MET_2024 | T2 (new combination) | Combination value | Total biomass | All | 0.00 (0.02) | 0.02 (0.01) | 0.02 (0.01) | 0.01 (0.01) | 0.00 (0.01) | 0.02 (0.01) | 0.01 (0.01) |
| MET_2024 | T2 (new combination) | Combination value | Clover proportion | All | 0.02 (0.02) | -0.04 (0.02) | 0.03 (0.02) | 0.13 (0.01) | 0.10 (0.01) | 0.09 (0.02) | 0.07 (0.01) |
| MET_2024 | T1_CC (new clover family) | Combination value | Clover biomass | All | -0.06 (0.03) | -0.06 (0.03) | -0.06 (0.03) | 0.19 (0.01) | 0.17 (0.01) | 0.18 (0.01) | 0.17 (0.01) |
| MET_2024 | T1_CC (new clover family) | Combination value | Oat biomass | All | 0.06 (0.02) | 0.00 (0.02) | 0.07 (0.01) | 0.06 (0.02) | 0.06 (0.02) | 0.05 (0.01) | 0.07 (0.02) |
| MET_2024 | T1_CC (new clover family) | Combination value | Total biomass | All | -0.01 (0.01) | 0.01 (0.02) | 0.01 (0.02) | 0.02 (0.01) | -0.00 (0.01) | 0.02 (0.01) | -0.00 (0.01) |
| MET_2024 | T1_CC (new clover family) | Combination value | Clover proportion | All | -0.04 (0.02) | -0.05 (0.03) | -0.01 (0.03) | 0.14 (0.02) | 0.10 (0.02) | 0.12 (0.03) | 0.07 (0.02) |
| MET_2024 | T1_CC (new clover family) | Clover GMA | Clover biomass | All | - | -0.06 (0.08) | -0.02 (0.09) | 0.48 (0.02) | 0.42 (0.03) | 0.48 (0.02) | 0.42 (0.03) |
| MET_2024 | T1_CC (new clover family) | Clover GMA | Oat biomass | All | - | 0.00 (0.06) | -0.03 (0.06) | 0.45 (0.02) | 0.16 (0.06) | 0.42 (0.02) | 0.17 (0.07) |
| MET_2024 | T1_CC (new clover family) | Clover GMA | Total biomass | All | - | 0.01 (0.02) | 0.01 (0.04) | 0.44 (0.04) | 0.37 (0.04) | 0.42 (0.04) | 0.34 (0.05) |
| MET_2024 | T1_CC (new clover family) | Clover GMA | Clover proportion | All | - | -0.03 (0.03) | -0.04 (0.05) | 0.44 (0.04) | 0.19 (0.08) | 0.41 (0.04) | 0.25 (0.09) |
| MET_2024 | T1_OAT (new oat line) | Combination value | Clover biomass | All | -0.04 | -0.05 | -0.04 | 0.20 | 0.18 | 0.20 | 0.18 |
| MET_2024 | T1_OAT (new oat line) | Combination value | Oat biomass | All | -0.02 | 0.02 | -0.03 | 0.08 | 0.03 | 0.06 | 0.01 |
| MET_2024 | T1_OAT (new oat line) | Combination value | Total biomass | All | 0.00 | 0.04 | 0.04 | 0.02 | -0.01 | 0.03 | 0.00 |
| MET_2024 | T1_OAT (new oat line) | Combination value | Clover proportion | All | 0.03 | -0.05 | 0.03 | 0.14 | 0.11 | 0.15 | 0.08 |
| MET_2024 | T1_OAT (new oat line) | Oat GMA | Clover biomass | All | - | -0.43 | -0.39 | 0.41 | 0.28 | 0.37 | 0.13 |
| MET_2024 | T1_OAT (new oat line) | Oat GMA | Oat biomass | All | - | 0.08 | 0.19 | 0.41 | 0.10 | 0.14 | 0.18 |
| MET_2024 | T1_OAT (new oat line) | Oat GMA | Total biomass | All | - | 0.17 | 0.14 | -0.27 | -0.32 | -0.10 | -0.25 |
| MET_2024 | T1_OAT (new oat line) | Oat GMA | Clover proportion | All | - | -0.17 | 0.02 | 0.42 | 0.20 | 0.52 | 0.10 |
| MET_2024 | T0 (both parents new) | Combination value | Clover biomass | All | - | -0.05 (0.03) | -0.04 (0.03) | 0.19 (0.02) | 0.17 (0.02) | 0.19 (0.01) | 0.17 (0.02) |
| MET_2024 | T0 (both parents new) | Combination value | Oat biomass | All | - | 0.03 (0.02) | -0.01 (0.01) | 0.06 (0.02) | 0.03 (0.01) | 0.04 (0.01) | 0.03 (0.01) |
| MET_2024 | T0 (both parents new) | Combination value | Total biomass | All | - | -0.01 (0.02) | -0.01 (0.02) | 0.02 (0.01) | -0.02 (0.02) | 0.02 (0.01) | -0.02 (0.01) |
| MET_2024 | T0 (both parents new) | Combination value | Clover proportion | All | - | -0.03 (0.02) | -0.06 (0.02) | 0.13 (0.02) | 0.12 (0.02) | 0.15 (0.03) | 0.09 (0.02) |
| MET_2024 | T0 (both parents new) | Clover GMA | Clover biomass | All | - | -0.07 (0.06) | -0.03 (0.07) | 0.48 (0.02) | 0.41 (0.04) | 0.48 (0.02) | 0.41 (0.04) |
| MET_2024 | T0 (both parents new) | Clover GMA | Oat biomass | All | - | -0.05 (0.06) | 0.00 (0.07) | 0.43 (0.02) | 0.20 (0.06) | 0.40 (0.02) | 0.17 (0.08) |
| MET_2024 | T0 (both parents new) | Clover GMA | Total biomass | All | - | -0.00 (0.02) | 0.00 (0.04) | 0.45 (0.03) | 0.35 (0.04) | 0.43 (0.03) | 0.31 (0.05) |
| MET_2024 | T0 (both parents new) | Clover GMA | Clover proportion | All | - | -0.06 (0.03) | -0.05 (0.07) | 0.42 (0.04) | 0.20 (0.07) | 0.40 (0.04) | 0.13 (0.16) |
| MET_2024 | T0 (both parents new) | Oat GMA | Clover biomass | All | - | -0.28 (0.11) | -0.31 (0.09) | 0.41 (0.02) | 0.34 (0.08) | 0.37 (0.03) | 0.18 (0.16) |
| MET_2024 | T0 (both parents new) | Oat GMA | Oat biomass | All | - | 0.10 (0.01) | 0.21 (0.06) | 0.41 (0.04) | 0.10 (0.12) | 0.17 (0.09) | 0.06 (0.15) |
| MET_2024 | T0 (both parents new) | Oat GMA | Total biomass | All | - | 0.17 (0.05) | 0.14 (0.06) | -0.17 (0.04) | -0.21 (0.06) | -0.07 (0.04) | -0.21 (0.04) |
| MET_2024 | T0 (both parents new) | Oat GMA | Clover proportion | All | - | -0.18 (0.06) | -0.04 (0.05) | 0.47 (0.04) | 0.22 (0.07) | 0.48 (0.05) | 0.14 (0.07) |
| MET_All4 | T2 (new combination) | Combination value | Clover biomass | 2023 cohort | 0.27 (0.02) | 0.28 (0.02) | 0.28 (0.01) | 0.36 (0.00) | 0.36 (0.01) | 0.36 (0.01) | 0.36 (0.01) |
| MET_All4 | T2 (new combination) | Combination value | Clover biomass | 2024 cohort | 0.09 (0.02) | 0.04 (0.01) | 0.06 (0.01) | 0.19 (0.01) | 0.17 (0.01) | 0.18 (0.01) | 0.16 (0.01) |
| MET_All4 | T2 (new combination) | Combination value | Oat biomass | 2023 cohort | 0.27 (0.01) | 0.27 (0.01) | 0.27 (0.01) | 0.26 (0.01) | 0.28 (0.01) | 0.27 (0.01) | 0.29 (0.01) |
| MET_All4 | T2 (new combination) | Combination value | Oat biomass | 2024 cohort | 0.10 (0.01) | 0.07 (0.01) | 0.08 (0.01) | 0.06 (0.02) | 0.07 (0.02) | 0.06 (0.02) | 0.08 (0.02) |
| MET_All4 | T2 (new combination) | Combination value | Total biomass | 2023 cohort | 0.20 (0.02) | 0.21 (0.02) | 0.21 (0.02) | 0.29 (0.01) | 0.29 (0.01) | 0.30 (0.01) | 0.30 (0.01) |
| MET_All4 | T2 (new combination) | Combination value | Total biomass | 2024 cohort | 0.05 (0.01) | 0.08 (0.01) | 0.07 (0.01) | 0.03 (0.01) | 0.02 (0.01) | 0.05 (0.01) | 0.04 (0.01) |
| MET_All4 | T2 (new combination) | Combination value | Clover proportion | 2023 cohort | 0.35 (0.01) | 0.35 (0.01) | 0.36 (0.01) | 0.41 (0.01) | 0.42 (0.01) | 0.41 (0.01) | 0.43 (0.01) |
| MET_All4 | T2 (new combination) | Combination value | Clover proportion | 2024 cohort | 0.04 (0.01) | 0.01 (0.01) | 0.03 (0.01) | 0.14 (0.02) | 0.10 (0.02) | 0.11 (0.02) | 0.08 (0.02) |
| MET_All4 | T1_CC (new clover family) | Combination value | Clover biomass | 2023 cohort | -0.03 (0.02) | 0.06 (0.01) | 0.09 (0.01) | 0.36 (0.01) | 0.34 (0.01) | 0.35 (0.01) | 0.34 (0.01) |
| MET_All4 | T1_CC (new clover family) | Combination value | Clover biomass | 2024 cohort | -0.00 (0.03) | -0.01 (0.02) | -0.00 (0.02) | 0.20 (0.01) | 0.17 (0.01) | 0.20 (0.01) | 0.17 (0.01) |
| MET_All4 | T1_CC (new clover family) | Combination value | Oat biomass | 2023 cohort | 0.27 (0.01) | 0.27 (0.01) | 0.28 (0.01) | 0.26 (0.01) | 0.29 (0.01) | 0.28 (0.02) | 0.30 (0.01) |
| MET_All4 | T1_CC (new clover family) | Combination value | Oat biomass | 2024 cohort | 0.09 (0.01) | 0.08 (0.01) | 0.09 (0.01) | 0.05 (0.02) | 0.07 (0.02) | 0.06 (0.02) | 0.08 (0.02) |
| MET_All4 | T1_CC (new clover family) | Combination value | Total biomass | 2023 cohort | 0.21 (0.01) | 0.20 (0.02) | 0.21 (0.01) | 0.29 (0.01) | 0.31 (0.00) | 0.31 (0.01) | 0.32 (0.00) |
| MET_All4 | T1_CC (new clover family) | Combination value | Total biomass | 2024 cohort | 0.05 (0.01) | 0.07 (0.01) | 0.07 (0.01) | 0.04 (0.01) | 0.03 (0.01) | 0.06 (0.01) | 0.04 (0.01) |
| MET_All4 | T1_CC (new clover family) | Combination value | Clover proportion | 2023 cohort | 0.16 (0.01) | 0.21 (0.03) | 0.23 (0.02) | 0.42 (0.01) | 0.40 (0.01) | 0.42 (0.01) | 0.40 (0.01) |
| MET_All4 | T1_CC (new clover family) | Combination value | Clover proportion | 2024 cohort | 0.01 (0.01) | -0.03 (0.02) | -0.01 (0.02) | 0.15 (0.03) | 0.10 (0.02) | 0.12 (0.03) | 0.08 (0.03) |
| MET_All4 | T1_CC (new clover family) | Clover GMA | Clover biomass | 2023 cohort | - | 0.14 (0.03) | 0.21 (0.04) | 0.73 (0.01) | 0.69 (0.01) | 0.72 (0.01) | 0.68 (0.01) |
| MET_All4 | T1_CC (new clover family) | Clover GMA | Clover biomass | 2024 cohort | - | -0.05 (0.05) | -0.05 (0.03) | 0.49 (0.02) | 0.42 (0.03) | 0.48 (0.02) | 0.40 (0.03) |
| MET_All4 | T1_CC (new clover family) | Clover GMA | Oat biomass | 2023 cohort | - | -0.07 (0.03) | 0.03 (0.08) | 0.12 (0.06) | -0.00 (0.03) | 0.10 (0.06) | -0.00 (0.03) |
| MET_All4 | T1_CC (new clover family) | Clover GMA | Oat biomass | 2024 cohort | - | -0.06 (0.06) | -0.05 (0.08) | 0.42 (0.02) | 0.33 (0.04) | 0.42 (0.02) | 0.34 (0.04) |
| MET_All4 | T1_CC (new clover family) | Clover GMA | Total biomass | 2023 cohort | - | 0.03 (0.07) | 0.01 (0.07) | 0.49 (0.03) | 0.47 (0.02) | 0.48 (0.03) | 0.47 (0.02) |
| MET_All4 | T1_CC (new clover family) | Clover GMA | Total biomass | 2024 cohort | - | 0.01 (0.03) | 0.00 (0.08) | 0.46 (0.02) | 0.39 (0.02) | 0.46 (0.02) | 0.39 (0.03) |
| MET_All4 | T1_CC (new clover family) | Clover GMA | Clover proportion | 2023 cohort | - | 0.30 (0.03) | 0.08 (0.05) | 0.71 (0.01) | 0.61 (0.02) | 0.71 (0.01) | 0.58 (0.02) |
| MET_All4 | T1_CC (new clover family) | Clover GMA | Clover proportion | 2024 cohort | - | -0.03 (0.03) | 0.02 (0.11) | 0.45 (0.03) | 0.21 (0.07) | 0.44 (0.04) | 0.21 (0.08) |
| MET_All4 | T1_OAT (new oat line) | Combination value | Clover biomass | 2023 cohort | 0.30 | 0.32 | 0.33 | 0.36 | 0.38 | 0.37 | 0.39 |
| MET_All4 | T1_OAT (new oat line) | Combination value | Clover biomass | 2024 cohort | 0.06 | 0.03 | 0.04 | 0.20 | 0.18 | 0.20 | 0.17 |
| MET_All4 | T1_OAT (new oat line) | Combination value | Oat biomass | 2023 cohort | -0.19 | -0.15 | -0.14 | 0.03 | -0.01 | -0.11 | -0.07 |
| MET_All4 | T1_OAT (new oat line) | Combination value | Oat biomass | 2024 cohort | -0.10 | -0.03 | -0.05 | 0.04 | 0.02 | 0.02 | 0.01 |
| MET_All4 | T1_OAT (new oat line) | Combination value | Total biomass | 2023 cohort | -0.12 | -0.07 | -0.12 | 0.25 | 0.21 | 0.19 | 0.17 |
| MET_All4 | T1_OAT (new oat line) | Combination value | Total biomass | 2024 cohort | -0.09 | 0.03 | 0.01 | 0.02 | -0.01 | 0.03 | -0.00 |
| MET_All4 | T1_OAT (new oat line) | Combination value | Clover proportion | 2023 cohort | 0.31 | 0.26 | 0.30 | 0.38 | 0.39 | 0.36 | 0.40 |
| MET_All4 | T1_OAT (new oat line) | Combination value | Clover proportion | 2024 cohort | 0.03 | 0.02 | 0.04 | 0.15 | 0.13 | 0.16 | 0.10 |
| MET_All4 | T1_OAT (new oat line) | Oat GMA | Clover biomass | All | - | -0.13 | 0.19 | 0.45 | 0.37 | 0.28 | 0.32 |
| MET_All4 | T1_OAT (new oat line) | Oat GMA | Oat biomass | All | - | -0.28 | -0.12 | 0.31 | -0.05 | -0.28 | -0.02 |
| MET_All4 | T1_OAT (new oat line) | Oat GMA | Total biomass | All | - | -0.34 | -0.33 | 0.44 | 0.14 | -0.20 | -0.44 |
| MET_All4 | T1_OAT (new oat line) | Oat GMA | Clover proportion | All | - | -0.30 | -0.02 | 0.24 | -0.14 | -0.28 | 0.08 |
| MET_All4 | T0 (both parents new) | Combination value | Clover biomass | 2023 cohort | - | 0.08 (0.02) | 0.12 (0.01) | 0.34 (0.01) | 0.34 (0.01) | 0.34 (0.01) | 0.34 (0.00) |
| MET_All4 | T0 (both parents new) | Combination value | Clover biomass | 2024 cohort | - | -0.02 (0.02) | -0.03 (0.02) | 0.20 (0.01) | 0.18 (0.02) | 0.20 (0.01) | 0.17 (0.02) |
| MET_All4 | T0 (both parents new) | Combination value | Oat biomass | 2023 cohort | - | -0.17 (0.02) | -0.18 (0.02) | 0.03 (0.01) | -0.01 (0.02) | -0.11 (0.01) | -0.07 (0.03) |
| MET_All4 | T0 (both parents new) | Combination value | Oat biomass | 2024 cohort | - | -0.02 (0.01) | -0.03 (0.01) | 0.03 (0.01) | 0.03 (0.01) | 0.01 (0.02) | 0.03 (0.01) |
| MET_All4 | T0 (both parents new) | Combination value | Total biomass | 2023 cohort | - | -0.17 (0.01) | -0.19 (0.02) | 0.23 (0.01) | 0.20 (0.01) | 0.18 (0.01) | 0.17 (0.01) |
| MET_All4 | T0 (both parents new) | Combination value | Total biomass | 2024 cohort | - | -0.01 (0.00) | -0.03 (0.00) | 0.02 (0.01) | -0.01 (0.01) | 0.04 (0.01) | 0.00 (0.01) |
| MET_All4 | T0 (both parents new) | Combination value | Clover proportion | 2023 cohort | - | 0.02 (0.02) | 0.06 (0.02) | 0.36 (0.01) | 0.35 (0.01) | 0.35 (0.01) | 0.35 (0.00) |
| MET_All4 | T0 (both parents new) | Combination value | Clover proportion | 2024 cohort | - | -0.04 (0.01) | -0.06 (0.01) | 0.14 (0.02) | 0.14 (0.03) | 0.15 (0.03) | 0.12 (0.03) |
| MET_All4 | T0 (both parents new) | Clover GMA | Clover biomass | 2023 cohort | - | 0.17 (0.03) | 0.22 (0.05) | 0.72 (0.01) | 0.69 (0.01) | 0.72 (0.01) | 0.69 (0.01) |
| MET_All4 | T0 (both parents new) | Clover GMA | Clover biomass | 2024 cohort | - | -0.07 (0.04) | -0.06 (0.03) | 0.49 (0.02) | 0.42 (0.04) | 0.48 (0.02) | 0.41 (0.03) |
| MET_All4 | T0 (both parents new) | Clover GMA | Oat biomass | 2023 cohort | - | -0.10 (0.04) | 0.00 (0.09) | 0.09 (0.07) | 0.01 (0.03) | 0.07 (0.07) | 0.00 (0.05) |
| MET_All4 | T0 (both parents new) | Clover GMA | Oat biomass | 2024 cohort | - | -0.05 (0.05) | -0.03 (0.09) | 0.39 (0.01) | 0.33 (0.03) | 0.39 (0.01) | 0.32 (0.04) |
| MET_All4 | T0 (both parents new) | Clover GMA | Total biomass | 2023 cohort | - | -0.00 (0.11) | 0.05 (0.12) | 0.50 (0.03) | 0.47 (0.02) | 0.49 (0.03) | 0.47 (0.02) |
| MET_All4 | T0 (both parents new) | Clover GMA | Total biomass | 2024 cohort | - | -0.01 (0.03) | -0.02 (0.07) | 0.47 (0.02) | 0.38 (0.02) | 0.47 (0.02) | 0.38 (0.02) |
| MET_All4 | T0 (both parents new) | Clover GMA | Clover proportion | 2023 cohort | - | 0.31 (0.03) | 0.09 (0.06) | 0.69 (0.01) | 0.60 (0.02) | 0.70 (0.01) | 0.56 (0.01) |
| MET_All4 | T0 (both parents new) | Clover GMA | Clover proportion | 2024 cohort | - | -0.03 (0.03) | -0.02 (0.09) | 0.47 (0.03) | 0.24 (0.09) | 0.45 (0.03) | 0.23 (0.09) |
| MET_All4 | T0 (both parents new) | Oat GMA | Clover biomass | All | - | -0.12 (0.03) | 0.11 (0.05) | 0.46 (0.02) | 0.39 (0.03) | 0.37 (0.04) | 0.28 (0.06) |
| MET_All4 | T0 (both parents new) | Oat GMA | Oat biomass | All | - | -0.28 (0.00) | -0.12 (0.01) | 0.31 (0.01) | -0.03 (0.02) | -0.25 (0.01) | -0.07 (0.03) |
| MET_All4 | T0 (both parents new) | Oat GMA | Total biomass | All | - | -0.33 (0.00) | -0.32 (0.01) | 0.44 (0.01) | 0.15 (0.01) | -0.17 (0.01) | -0.43 (0.01) |
| MET_All4 | T0 (both parents new) | Oat GMA | Clover proportion | All | - | -0.29 (0.01) | 0.03 (0.03) | 0.24 (0.01) | 0.23 (0.13) | -0.10 (0.06) | 0.01 (0.08) |

Values are mean predictive ability (Pearson r between predictions and held-out BLUEs) with the standard deviation over cross-validation repeats in parentheses; T1_OAT was run once. '-' marks BLUP where the test entry had no records (its predicted GMA is zero) and models not fitted in that scenario. In MET_All4, combination values and clover GMA were scored within each cohort and oat GMA over all trials; MET_All4 used five repeats.

AL, Auburn, Alabama; FL, Citra, Florida; GMA, general mixing ability; SMA, specific mixing ability; BLUP, identity matrices; GBLUP and G-RKHS, genomic linear and Gaussian kernels; PBLUP and P-RKHS, phenomic linear and Gaussian kernels; G+PBLUP and G+P-RKHS, combined genomic and phenomic kernels.

**Table S13.** Predictive ability at the other location (same and new families) and forward prediction from the 2023 to the 2024 cohort.

| **Scenario** | **Cohort** | **Direction** | **Target** | **Trait** | **BLUP** | **GBLUP** | **G-RKHS** | **PBLUP** | **P-RKHS** | **G+PBLUP** | **G+P-RKHS** |
| --- | --- | --- | --- | --- | --- | --- | --- | --- | --- | --- | --- |
| Same families | 2023 | AL to FL | Combination value | Clover biomass | 0.18 | 0.18 | 0.18 | 0.18 | 0.20 | 0.19 | 0.20 |
| Same families | 2023 | AL to FL | Combination value | Oat biomass | 0.07 | 0.09 | 0.09 | 0.21 | 0.19 | 0.10 | 0.13 |
| Same families | 2023 | AL to FL | Combination value | Total biomass | 0.11 | 0.12 | 0.10 | 0.16 | 0.15 | 0.13 | 0.14 |
| Same families | 2023 | AL to FL | Combination value | Clover proportion | 0.24 | 0.24 | 0.25 | 0.31 | 0.31 | 0.31 | 0.30 |
| Same families | 2023 | AL to FL | Clover GMA | Clover biomass | 0.25 | 0.26 | 0.27 | 0.24 | 0.26 | 0.25 | 0.26 |
| Same families | 2023 | AL to FL | Clover GMA | Oat biomass | 0.14 | 0.12 | 0.07 | 0.03 | -0.01 | 0.03 | 0.03 |
| Same families | 2023 | AL to FL | Clover GMA | Total biomass | 0.01 | 0.06 | 0.03 | 0.10 | 0.11 | 0.10 | 0.12 |
| Same families | 2023 | AL to FL | Clover GMA | Clover proportion | 0.23 | 0.25 | 0.26 | 0.33 | 0.33 | 0.33 | 0.33 |
| Same families | 2023 | AL to FL | Oat GMA | Clover biomass | 0.07 | 0.28 | 0.18 | 0.28 | 0.23 | 0.34 | 0.33 |
| Same families | 2023 | AL to FL | Oat GMA | Oat biomass | 0.18 | 0.20 | 0.21 | 0.69 | 0.43 | 0.24 | 0.17 |
| Same families | 2023 | AL to FL | Oat GMA | Total biomass | 0.28 | 0.25 | 0.23 | 0.47 | 0.32 | 0.31 | 0.22 |
| Same families | 2023 | AL to FL | Oat GMA | Clover proportion | 0.20 | 0.28 | 0.32 | 0.42 | 0.35 | 0.42 | 0.31 |
| Same families | 2023 | FL to AL | Combination value | Clover biomass | 0.18 | 0.18 | 0.21 | 0.23 | 0.23 | 0.26 | 0.25 |
| Same families | 2023 | FL to AL | Combination value | Oat biomass | 0.06 | 0.04 | 0.04 | 0.06 | 0.07 | 0.05 | 0.07 |
| Same families | 2023 | FL to AL | Combination value | Total biomass | 0.15 | 0.18 | 0.16 | 0.18 | 0.19 | 0.19 | 0.20 |
| Same families | 2023 | FL to AL | Combination value | Clover proportion | 0.25 | 0.27 | 0.28 | 0.24 | 0.28 | 0.32 | 0.31 |
| Same families | 2023 | FL to AL | Clover GMA | Clover biomass | 0.25 | 0.24 | 0.29 | 0.36 | 0.36 | 0.38 | 0.38 |
| Same families | 2023 | FL to AL | Clover GMA | Oat biomass | -0.05 | 0.01 | 0.01 | 0.01 | -0.06 | -0.00 | -0.06 |
| Same families | 2023 | FL to AL | Clover GMA | Total biomass | 0.01 | 0.07 | 0.06 | 0.13 | 0.12 | 0.13 | 0.11 |
| Same families | 2023 | FL to AL | Clover GMA | Clover proportion | 0.33 | 0.35 | 0.35 | 0.43 | 0.42 | 0.45 | 0.44 |
| Same families | 2023 | FL to AL | Oat GMA | Clover biomass | -0.12 | 0.07 | -0.05 | -0.23 | -0.07 | -0.00 | -0.02 |
| Same families | 2023 | FL to AL | Oat GMA | Oat biomass | 0.41 | 0.43 | 0.44 | 0.43 | 0.45 | 0.50 | 0.47 |
| Same families | 2023 | FL to AL | Oat GMA | Total biomass | 0.33 | 0.39 | 0.35 | 0.26 | 0.39 | 0.25 | 0.39 |
| Same families | 2023 | FL to AL | Oat GMA | Clover proportion | 0.43 | 0.48 | 0.39 | 0.34 | 0.54 | 0.50 | 0.39 |
| Same families | 2024 | AL to FL | Combination value | Clover biomass | -0.06 | -0.10 | -0.09 | 0.00 | 0.00 | -0.04 | -0.01 |
| Same families | 2024 | AL to FL | Combination value | Oat biomass | 0.06 | 0.01 | 0.01 | -0.00 | 0.03 | 0.00 | 0.04 |
| Same families | 2024 | AL to FL | Combination value | Total biomass | -0.03 | -0.04 | -0.03 | -0.06 | -0.03 | -0.07 | -0.03 |
| Same families | 2024 | AL to FL | Combination value | Clover proportion | 0.05 | -0.03 | 0.04 | 0.06 | 0.07 | 0.03 | 0.07 |
| Same families | 2024 | AL to FL | Clover GMA | Clover biomass | 0.12 | 0.07 | 0.10 | 0.08 | 0.13 | 0.09 | 0.13 |
| Same families | 2024 | AL to FL | Clover GMA | Oat biomass | 0.05 | 0.04 | -0.00 | 0.04 | 0.08 | 0.05 | 0.08 |
| Same families | 2024 | AL to FL | Clover GMA | Total biomass | -0.01 | 0.03 | 0.01 | -0.13 | -0.07 | -0.13 | -0.07 |
| Same families | 2024 | AL to FL | Clover GMA | Clover proportion | 0.08 | 0.03 | 0.07 | 0.09 | 0.07 | 0.09 | 0.08 |
| Same families | 2024 | AL to FL | Oat GMA | Clover biomass | 0.05 | -0.08 | -0.02 | 0.17 | 0.11 | 0.01 | -0.01 |
| Same families | 2024 | AL to FL | Oat GMA | Oat biomass | 0.07 | -0.12 | -0.06 | -0.16 | -0.08 | -0.04 | -0.02 |
| Same families | 2024 | AL to FL | Oat GMA | Total biomass | 0.00 | -0.14 | -0.09 | -0.09 | -0.04 | -0.09 | -0.03 |
| Same families | 2024 | AL to FL | Oat GMA | Clover proportion | 0.24 | 0.23 | 0.22 | 0.27 | 0.21 | 0.23 | 0.24 |
| Same families | 2024 | FL to AL | Combination value | Clover biomass | -0.02 | -0.03 | -0.04 | 0.06 | 0.05 | 0.04 | 0.04 |
| Same families | 2024 | FL to AL | Combination value | Oat biomass | 0.01 | -0.00 | 0.00 | 0.04 | 0.02 | 0.03 | 0.02 |
| Same families | 2024 | FL to AL | Combination value | Total biomass | 0.04 | 0.02 | 0.02 | -0.00 | 0.05 | 0.01 | 0.03 |
| Same families | 2024 | FL to AL | Combination value | Clover proportion | 0.01 | -0.01 | -0.01 | 0.03 | 0.01 | 0.02 | 0.01 |
| Same families | 2024 | FL to AL | Clover GMA | Clover biomass | 0.06 | 0.06 | 0.05 | 0.16 | 0.13 | 0.16 | 0.13 |
| Same families | 2024 | FL to AL | Clover GMA | Oat biomass | -0.05 | -0.04 | -0.10 | -0.04 | -0.04 | -0.02 | -0.04 |
| Same families | 2024 | FL to AL | Clover GMA | Total biomass | -0.10 | -0.11 | -0.16 | -0.04 | 0.01 | -0.03 | 0.01 |
| Same families | 2024 | FL to AL | Clover GMA | Clover proportion | 0.06 | 0.06 | 0.05 | 0.11 | 0.09 | 0.12 | 0.09 |
| Same families | 2024 | FL to AL | Oat GMA | Clover biomass | 0.17 | 0.24 | 0.24 | 0.17 | 0.22 | 0.25 | 0.27 |
| Same families | 2024 | FL to AL | Oat GMA | Oat biomass | 0.14 | 0.09 | 0.11 | 0.34 | 0.20 | 0.16 | 0.23 |
| Same families | 2024 | FL to AL | Oat GMA | Total biomass | 0.25 | 0.19 | 0.20 | 0.11 | 0.30 | 0.18 | 0.18 |
| Same families | 2024 | FL to AL | Oat GMA | Clover proportion | 0.13 | 0.09 | 0.15 | 0.26 | 0.19 | 0.14 | 0.18 |
| New families | 2023 | AL to FL | Combination value | Clover biomass | -0.01 (0.06) | 0.09 (0.01) | 0.10 (0.02) | - | - | - | - |
| New families | 2023 | AL to FL | Combination value | Oat biomass | 0.09 (0.02) | 0.11 (0.02) | 0.11 (0.02) | - | - | - | - |
| New families | 2023 | AL to FL | Combination value | Total biomass | 0.07 (0.03) | 0.07 (0.02) | 0.07 (0.02) | - | - | - | - |
| New families | 2023 | AL to FL | Combination value | Clover proportion | 0.14 (0.02) | 0.21 (0.02) | 0.20 (0.02) | - | - | - | - |
| New families | 2023 | AL to FL | Clover GMA | Clover biomass | - | 0.20 (0.02) | 0.21 (0.03) | - | - | - | - |
| New families | 2023 | AL to FL | Clover GMA | Oat biomass | - | -0.03 (0.06) | -0.02 (0.07) | - | - | - | - |
| New families | 2023 | AL to FL | Clover GMA | Total biomass | - | 0.07 (0.08) | 0.04 (0.08) | - | - | - | - |
| New families | 2023 | AL to FL | Clover GMA | Clover proportion | - | 0.20 (0.03) | 0.19 (0.04) | - | - | - | - |
| New families | 2023 | FL to AL | Combination value | Clover biomass | 0.01 (0.08) | 0.04 (0.04) | 0.09 (0.05) | - | - | - | - |
| New families | 2023 | FL to AL | Combination value | Oat biomass | 0.03 (0.01) | 0.05 (0.01) | 0.05 (0.01) | - | - | - | - |
| New families | 2023 | FL to AL | Combination value | Total biomass | 0.07 (0.03) | 0.08 (0.03) | 0.07 (0.03) | - | - | - | - |
| New families | 2023 | FL to AL | Combination value | Clover proportion | 0.14 (0.01) | 0.18 (0.01) | 0.20 (0.01) | - | - | - | - |
| New families | 2023 | FL to AL | Clover GMA | Clover biomass | - | 0.07 (0.03) | 0.12 (0.09) | - | - | - | - |
| New families | 2023 | FL to AL | Clover GMA | Oat biomass | - | 0.11 (0.08) | 0.11 (0.06) | - | - | - | - |
| New families | 2023 | FL to AL | Clover GMA | Total biomass | - | 0.05 (0.05) | 0.05 (0.07) | - | - | - | - |
| New families | 2023 | FL to AL | Clover GMA | Clover proportion | - | 0.20 (0.03) | 0.11 (0.09) | - | - | - | - |
| New families | 2024 | AL to FL | Combination value | Clover biomass | -0.04 (0.02) | -0.05 (0.04) | -0.07 (0.04) | - | - | - | - |
| New families | 2024 | AL to FL | Combination value | Oat biomass | 0.04 (0.03) | -0.04 (0.03) | -0.01 (0.03) | - | - | - | - |
| New families | 2024 | AL to FL | Combination value | Total biomass | 0.04 (0.04) | -0.03 (0.03) | -0.01 (0.02) | - | - | - | - |
| New families | 2024 | AL to FL | Combination value | Clover proportion | -0.01 (0.03) | -0.04 (0.03) | 0.02 (0.02) | - | - | - | - |
| New families | 2024 | AL to FL | Clover GMA | Clover biomass | - | -0.03 (0.03) | -0.00 (0.04) | - | - | - | - |
| New families | 2024 | AL to FL | Clover GMA | Oat biomass | - | 0.00 (0.02) | 0.01 (0.04) | - | - | - | - |
| New families | 2024 | AL to FL | Clover GMA | Total biomass | - | -0.01 (0.04) | 0.02 (0.06) | - | - | - | - |
| New families | 2024 | AL to FL | Clover GMA | Clover proportion | - | -0.05 (0.04) | -0.01 (0.06) | - | - | - | - |
| New families | 2024 | FL to AL | Combination value | Clover biomass | -0.03 (0.02) | -0.06 (0.01) | -0.06 (0.02) | - | - | - | - |
| New families | 2024 | FL to AL | Combination value | Oat biomass | 0.02 (0.01) | 0.02 (0.01) | 0.03 (0.01) | - | - | - | - |
| New families | 2024 | FL to AL | Combination value | Total biomass | 0.03 (0.01) | 0.02 (0.01) | 0.02 (0.01) | - | - | - | - |
| New families | 2024 | FL to AL | Combination value | Clover proportion | 0.01 (0.03) | 0.00 (0.02) | 0.00 (0.02) | - | - | - | - |
| New families | 2024 | FL to AL | Clover GMA | Clover biomass | - | -0.01 (0.07) | -0.01 (0.07) | - | - | - | - |
| New families | 2024 | FL to AL | Clover GMA | Oat biomass | - | 0.04 (0.05) | 0.03 (0.07) | - | - | - | - |
| New families | 2024 | FL to AL | Clover GMA | Total biomass | - | -0.04 (0.06) | -0.04 (0.10) | - | - | - | - |
| New families | 2024 | FL to AL | Clover GMA | Clover proportion | - | 0.00 (0.04) | 0.00 (0.06) | - | - | - | - |
| Forward | 2023 to 2024 | AL | Combination value | Clover biomass | 0.17 | 0.10 | 0.08 | - | - | - | - |
| Forward | 2023 to 2024 | AL | Combination value | Oat biomass | 0.04 | 0.07 | 0.07 | - | - | - | - |
| Forward | 2023 to 2024 | AL | Combination value | Total biomass | 0.02 | 0.01 | 0.02 | - | - | - | - |
| Forward | 2023 to 2024 | AL | Combination value | Clover proportion | 0.09 | 0.10 | 0.11 | - | - | - | - |
| Forward | 2023 to 2024 | AL | Clover GMA | Clover biomass | - | 0.02 | -0.00 | - | - | - | - |
| Forward | 2023 to 2024 | AL | Clover GMA | Oat biomass | - | 0.01 | 0.04 | - | - | - | - |
| Forward | 2023 to 2024 | AL | Clover GMA | Total biomass | - | 0.09 | 0.09 | - | - | - | - |
| Forward | 2023 to 2024 | AL | Clover GMA | Clover proportion | - | 0.05 | 0.07 | - | - | - | - |
| Forward | 2023 to 2024 | FL | Combination value | Clover biomass | 0.03 | -0.05 | -0.02 | - | - | - | - |
| Forward | 2023 to 2024 | FL | Combination value | Oat biomass | 0.06 | 0.06 | 0.07 | - | - | - | - |
| Forward | 2023 to 2024 | FL | Combination value | Total biomass | 0.08 | 0.05 | 0.07 | - | - | - | - |
| Forward | 2023 to 2024 | FL | Combination value | Clover proportion | 0.04 | 0.04 | 0.04 | - | - | - | - |
| Forward | 2023 to 2024 | FL | Clover GMA | Clover biomass | - | -0.02 | 0.03 | - | - | - | - |
| Forward | 2023 to 2024 | FL | Clover GMA | Oat biomass | - | -0.12 | -0.11 | - | - | - | - |
| Forward | 2023 to 2024 | FL | Clover GMA | Total biomass | - | -0.05 | -0.05 | - | - | - | - |
| Forward | 2023 to 2024 | FL | Clover GMA | Clover proportion | - | -0.05 | 0.03 | - | - | - | - |

Same families: one fit per direction, with the standard deviation over 100 bootstrap resamples of target-location families in parentheses. New families: 10 cross-validation repeats. Forward: one fit per location, no standard deviation. Phenomic models were not fitted for new families or forward prediction; '-' marks models not fitted or BLUP where the test entry had no records.

AL, Auburn, Alabama; FL, Citra, Florida; GMA, general mixing ability; SMA, specific mixing ability; BLUP, identity matrices; GBLUP and G-RKHS, genomic linear and Gaussian kernels; PBLUP and P-RKHS, phenomic linear and Gaussian kernels; G+PBLUP and G+P-RKHS, combined genomic and phenomic kernels.

**Table S14.** GBLUP predictive ability in 2023 with clover relationship matrices built from the corrected genotypes, only the families verified against a second pool, and the original sample labels.

| **Trial** | **Trait** | **Task** | **Target** | **Test families** | **n test** | **Corrected** | **Verified** | **Original labels** |
| --- | --- | --- | --- | --- | --- | --- | --- | --- |
| AL_2023 | Clover biomass | T2 (new combination) | Combination value | Verified | 534 | 0.37 (0.02) | 0.36 (0.02) | 0.34 (0.02) |
| AL_2023 | Clover biomass | T1_CC (new clover family) | Combination value | All genotyped | 497 | 0.14 (0.02) | - | -0.03 (0.05) |
| AL_2023 | Clover biomass | T1_CC (new clover family) | Combination value | Verified | 474 | 0.12 (0.02) | 0.11 (0.02) | -0.04 (0.05) |
| AL_2023 | Clover biomass | T1_CC (new clover family) | Clover GMA | All genotyped | 154 | 0.18 (0.04) | - | 0.08 (0.04) |
| AL_2023 | Clover biomass | T1_CC (new clover family) | Clover GMA | Verified | 139 | 0.18 (0.03) | 0.18 (0.03) | 0.09 (0.03) |
| FL_2023 | Clover biomass | T2 (new combination) | Combination value | Verified | 469 | 0.06 (0.02) | 0.06 (0.02) | 0.10 (0.03) |
| FL_2023 | Clover biomass | T1_CC (new clover family) | Combination value | All genotyped | 445 | -0.05 (0.03) | - | 0.05 (0.02) |
| FL_2023 | Clover biomass | T1_CC (new clover family) | Combination value | Verified | 434 | -0.05 (0.03) | -0.04 (0.03) | 0.05 (0.02) |
| FL_2023 | Clover biomass | T1_CC (new clover family) | Clover GMA | All genotyped | 140 | 0.11 (0.05) | - | 0.23 (0.04) |
| FL_2023 | Clover biomass | T1_CC (new clover family) | Clover GMA | Verified | 135 | 0.13 (0.06) | 0.13 (0.05) | 0.26 (0.04) |
| AL_2023 | Oat biomass | T2 (new combination) | Combination value | Verified | 542 | 0.08 (0.03) | 0.08 (0.03) | 0.08 (0.03) |
| AL_2023 | Oat biomass | T1_CC (new clover family) | Combination value | All genotyped | 503 | 0.07 (0.02) | - | 0.07 (0.02) |
| AL_2023 | Oat biomass | T1_CC (new clover family) | Combination value | Verified | 480 | 0.07 (0.01) | 0.07 (0.01) | 0.07 (0.01) |
| AL_2023 | Oat biomass | T1_CC (new clover family) | Clover GMA | All genotyped | 154 | 0.04 (0.05) | - | 0.01 (0.08) |
| AL_2023 | Oat biomass | T1_CC (new clover family) | Clover GMA | Verified | 139 | 0.03 (0.04) | 0.03 (0.04) | -0.01 (0.07) |
| FL_2023 | Oat biomass | T2 (new combination) | Combination value | Verified | 546 | 0.24 (0.02) | 0.24 (0.02) | 0.25 (0.02) |
| FL_2023 | Oat biomass | T1_CC (new clover family) | Combination value | All genotyped | 515 | 0.26 (0.01) | - | 0.26 (0.01) |
| FL_2023 | Oat biomass | T1_CC (new clover family) | Combination value | Verified | 500 | 0.26 (0.01) | 0.26 (0.01) | 0.26 (0.01) |
| FL_2023 | Oat biomass | T1_CC (new clover family) | Clover GMA | All genotyped | 149 | -0.13 (0.06) | - | -0.08 (0.09) |
| FL_2023 | Oat biomass | T1_CC (new clover family) | Clover GMA | Verified | 142 | -0.13 (0.06) | -0.11 (0.06) | -0.08 (0.09) |
| AL_2023 | Total biomass | T2 (new combination) | Combination value | Verified | 533 | 0.17 (0.03) | 0.17 (0.03) | 0.16 (0.02) |
| AL_2023 | Total biomass | T1_CC (new clover family) | Combination value | All genotyped | 496 | 0.14 (0.02) | - | 0.14 (0.02) |
| AL_2023 | Total biomass | T1_CC (new clover family) | Combination value | Verified | 473 | 0.14 (0.02) | 0.14 (0.02) | 0.14 (0.02) |
| AL_2023 | Total biomass | T1_CC (new clover family) | Clover GMA | All genotyped | 154 | -0.05 (0.08) | - | -0.07 (0.08) |
| AL_2023 | Total biomass | T1_CC (new clover family) | Clover GMA | Verified | 139 | -0.10 (0.07) | -0.09 (0.07) | -0.07 (0.08) |
| FL_2023 | Total biomass | T2 (new combination) | Combination value | Verified | 557 | 0.10 (0.02) | 0.10 (0.02) | 0.12 (0.02) |
| FL_2023 | Total biomass | T1_CC (new clover family) | Combination value | All genotyped | 524 | 0.05 (0.03) | - | 0.06 (0.03) |
| FL_2023 | Total biomass | T1_CC (new clover family) | Combination value | Verified | 509 | 0.05 (0.03) | 0.04 (0.03) | 0.06 (0.04) |
| FL_2023 | Total biomass | T1_CC (new clover family) | Clover GMA | All genotyped | 149 | 0.03 (0.07) | - | 0.17 (0.04) |
| FL_2023 | Total biomass | T1_CC (new clover family) | Clover GMA | Verified | 142 | 0.02 (0.07) | 0.01 (0.07) | 0.16 (0.04) |
| AL_2023 | Clover proportion | T2 (new combination) | Combination value | Verified | 532 | 0.41 (0.01) | 0.40 (0.01) | 0.39 (0.01) |
| AL_2023 | Clover proportion | T1_CC (new clover family) | Combination value | All genotyped | 496 | 0.24 (0.02) | - | 0.14 (0.03) |
| AL_2023 | Clover proportion | T1_CC (new clover family) | Combination value | Verified | 473 | 0.24 (0.02) | 0.22 (0.02) | 0.15 (0.03) |
| AL_2023 | Clover proportion | T1_CC (new clover family) | Clover GMA | All genotyped | 154 | 0.32 (0.03) | - | 0.21 (0.04) |
| AL_2023 | Clover proportion | T1_CC (new clover family) | Clover GMA | Verified | 139 | 0.30 (0.03) | 0.29 (0.03) | 0.21 (0.04) |
| FL_2023 | Clover proportion | T2 (new combination) | Combination value | Verified | 457 | 0.22 (0.03) | 0.21 (0.03) | 0.21 (0.03) |
| FL_2023 | Clover proportion | T1_CC (new clover family) | Combination value | All genotyped | 435 | 0.16 (0.03) | - | 0.19 (0.03) |
| FL_2023 | Clover proportion | T1_CC (new clover family) | Combination value | Verified | 424 | 0.17 (0.03) | 0.17 (0.03) | 0.20 (0.03) |
| FL_2023 | Clover proportion | T1_CC (new clover family) | Clover GMA | All genotyped | 140 | 0.12 (0.04) | - | 0.22 (0.03) |
| FL_2023 | Clover proportion | T1_CC (new clover family) | Clover GMA | Verified | 135 | 0.11 (0.04) | 0.11 (0.04) | 0.22 (0.04) |

Mean predictive ability over 10 cross-validation repeats, with the standard deviation in parentheses. 'All genotyped', all genotyped test families; 'Verified' (rows), test families verified against a second pool, scored with all three matrices; n test, number of test entries. In the verified matrix, families without a verified genotype were included as unrelated. '-', not computed.

AL, Auburn, Alabama; FL, Citra, Florida; GMA, general mixing ability; SMA, specific mixing ability; BLUP, identity matrices; GBLUP and G-RKHS, genomic linear and Gaussian kernels; PBLUP and P-RKHS, phenomic linear and Gaussian kernels; G+PBLUP and G+P-RKHS, combined genomic and phenomic kernels.

**Table S15.** One-stage and two-stage GBLUP in AL_2023: predictive ability for new clover families (T1_CC) and reliability of variance components.

| **Trait** | **PA, one stage** | **PA, two stage** | **Mean paired difference** | **Correlation over repeats** | **Clover GMA r2, one / two stage** | **Oat GMA r2, one / two stage** | **SMA r2, one / two stage** |
| --- | --- | --- | --- | --- | --- | --- | --- |
| Clover biomass | 0.14 | 0.18 | -0.03 | 0.92 | 0.74 / 0.55 | 0.51 / – | 0.49 / – |
| Oat biomass | 0.01 | 0.04 | -0.02 | 0.30 | 0.19 / – | 0.87 / 0.53 | 0.75 / – |
| Total biomass | -0.09 | -0.05 | -0.04 | 0.71 | 0.36 / 0.18 | 0.79 / 0.60 | 0.74 / 0.05 |
| Clover proportion | 0.30 | 0.32 | -0.02 | 0.92 | 0.71 / 0.59 | 0.84 / 0.68 | 0.53 / 0.05 |

PA, mean predictive ability of clover GMA over 10 cross-validation repeats with the same folds; mean paired difference, one stage minus two stage; correlation over repeats, correlation between the two approaches across repeats; r2, Cullis reliability (Equation 3); – variance at the boundary (below 0.1% of total variance); NE, not estimable (negative reliability).

AL, Auburn, Alabama; FL, Citra, Florida; GMA, general mixing ability; SMA, specific mixing ability; BLUP, identity matrices; GBLUP and G-RKHS, genomic linear and Gaussian kernels; PBLUP and P-RKHS, phenomic linear and Gaussian kernels; G+PBLUP and G+P-RKHS, combined genomic and phenomic kernels.

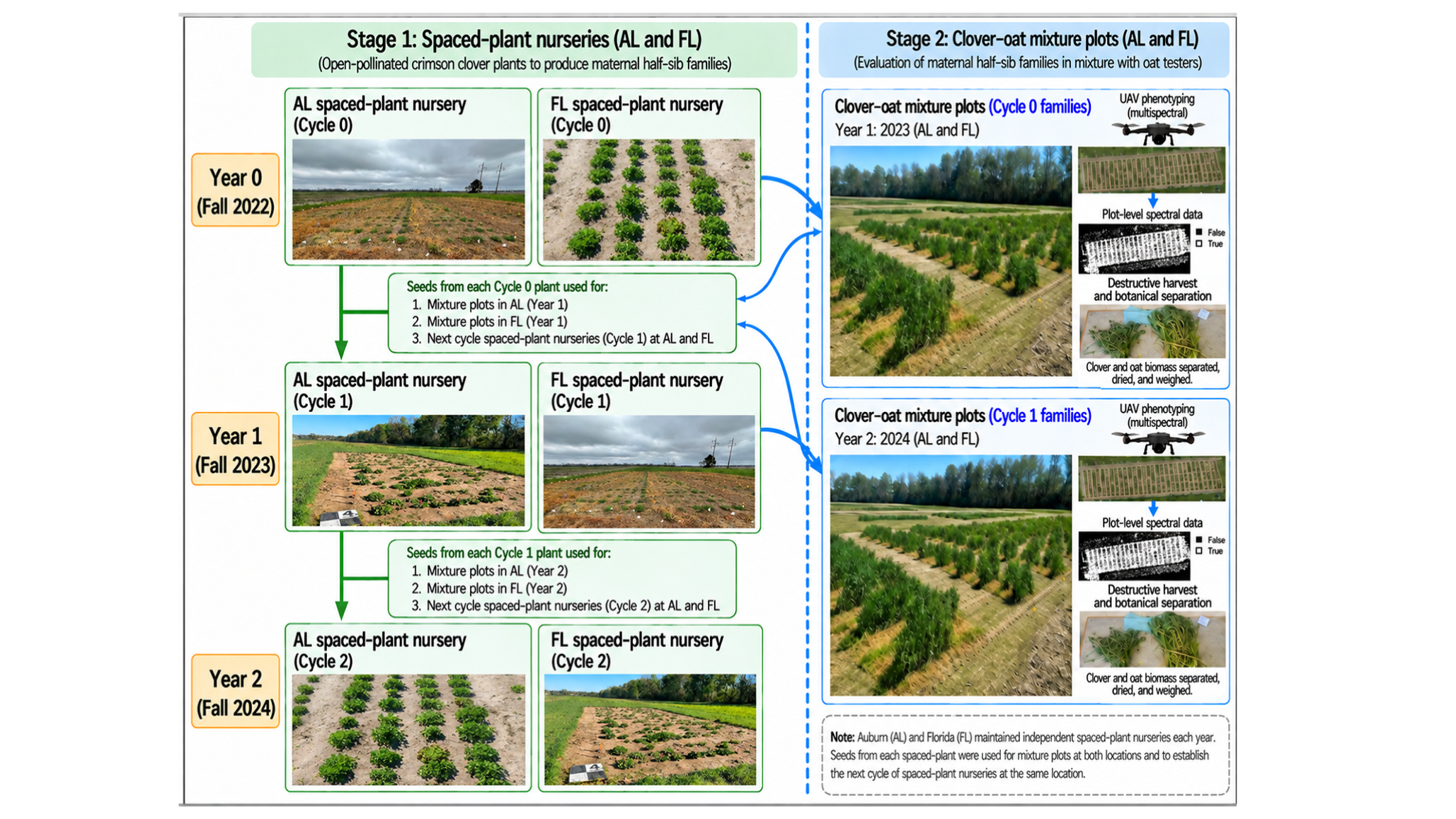

**Figure S1.** Two-stage recurrent selection scheme for crimson clover: individual-plant selection in spaced-plant nurseries at AL and FL, followed by evaluation of maternal half-sib families in clover × oat mixture trials, with seed exchanged between programs in each cycle. From Oyebode et al. (2026).

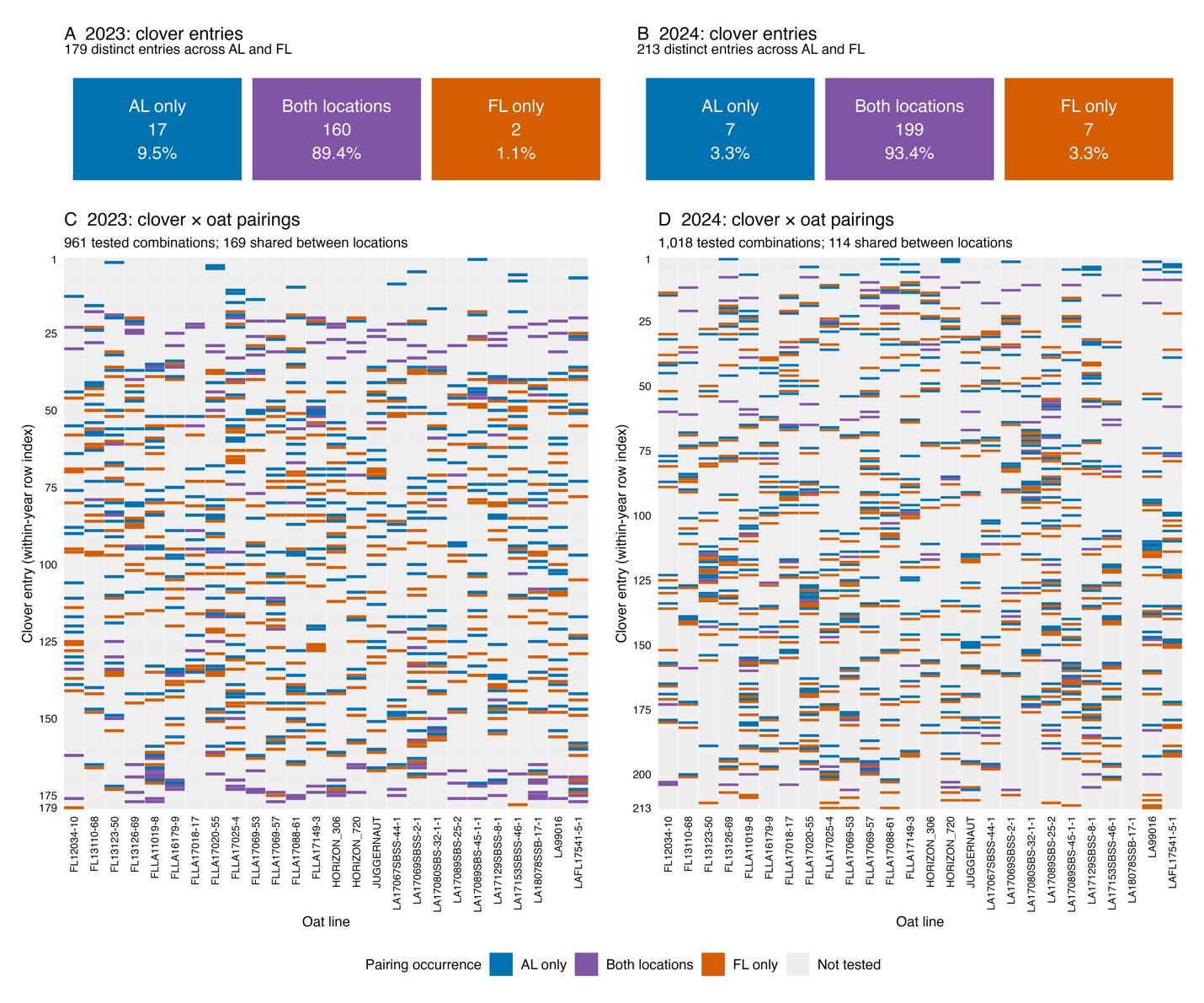

**Figure S2.** Incomplete factorial design (Haug et al., 2021): each clover family was paired with a subset of oat lines and each oat line with a subset of clover families. From Oyebode et al. (2026).
